# From extraordinarily specific to highly promiscuous: How TurboID dismantles BirA induced fit for contact-dependent proteome labeling

**DOI:** 10.64898/2026.12.13.773768

**Authors:** Reika Tei, Shizhong A. Dai, Zhaoyang Li, Sophia W. Chen, Elisabeth Hartmann, Soshichiro Nagano, Pankaj Dubey, Myeong-Gyun Kang, Dina Schuster, Peter E. Cavanagh, Dong-Gi Jang, Jong-Seo Kim, Hyun-Woo Rhee, Susan Marqusee, Ilme Schlichting, Alice Y. Ting

## Abstract

TurboID, engineered from *E. coli* biotin ligase (BirA) via 15 mutations, catalyzes promiscuous, proximity-dependent protein biotinylation and has been widely applied for interactome and organelle proteome mapping in living cells and organisms. We found that TurboID labels its targets through direct contact, rather than release of reactive biotin-AMP as has been previously assumed. This raises the question of how TurboID is so promiscuous when BirA is extraordinarily specific for its single protein substrate in the *E. coli* proteome. Using x-ray crystallography and computational modeling, we show that BirA excludes non-cognate substrates through a three-tiered induced fit mechanism. BioID, a promiscuous point mutant of BirA, dismantles two of these specificity gates. TurboID dismantles all three, creating a constitutively open access tunnel to biotin-AMP that allows promiscuous biotin transfer. Using these mechanistic insights, we applied computational design to remodel TurboID’s protein binding surface, creating “Turbo2” with increased stability, higher temporal precision, and wider proteome coverage than TurboID. Our study sheds light on mechanisms of enzyme specificity and promiscuity, and establishes Turbo2 as a powerful next-generation tool for sensitive, zero-radius proteome mapping in living cells.

## Main Text

Two central goals of cell biology are the comprehensive mapping of spatial sub-compartments and the accurate dissection of protein-protein interaction networks in living cells. Both goals have been accelerated by proximity labeling (PL) with engineered promiscuous enzymes such as TurboID(*1*), BioID(*2*), and APEX(*3*, *4*). When genetically targeted to either an organelle or bait protein of interest, PL enzymes catalyze proximity-dependent biotin tagging of surrounding proteins, enabling their subsequent enrichment and identification by mass spectrometry(*5*).

An ideal PL enzyme should be non-toxic, easy to use, fast, spatially specific, and sensitive. TurboID stands out for its ease of use and *in vivo* compatibility(*1*, *6–8*). However, its speed (10-minute labeling) is undercut by its tendency to scavenge endogenous biotin to initiate labeling days before the desired labeling time window(*1*). TurboID’s sensitivity is also limited; typical recovery of “true positives” (established organelle residents or interaction partners) ranges between 40 and ∼65% for unknown reasons.

The properties of PL enzymes are determined by their labeling mechanisms. Mechanistic understanding is therefore essential for engineering variants with improved functionality. It has long been assumed that TurboID catalyzes promiscuous labeling by releasing biotin-AMP into solution (**Fig. 1A**), where it reacts with nearby lysine nucleophiles(*1*, *9–11*). However, this has not been demonstrated experimentally. Here, we show that TurboID catalyzes biotinylation not through biotin-AMP release, but rather through direct contact with substrate proteins. This then raises the question of how promiscuity is achieved, since TurboID differs by only 15 mutations from BirA, which is extraordinarily specific, biotinylating only a single protein in the entire *E. coli* proteome(*10*). Using x-ray crystallography and molecular dynamics (MD) simulations, we show that BirA uses a three-tiered induced fit mechanism to exclude non-cognate protein substrates, which is fully dismantled by TurboID’s mutations. We apply this mechanistic understanding to engineer TurboID further, reshaping its protein docking surface to alter protein substrate scope and reduce biotin affinity. Our “Turbo2” provides higher temporal and spatial precision than TurboID, expanding the PL toolkit and improving experimental outcomes in proteome mapping studies.

**Fig. 1.**
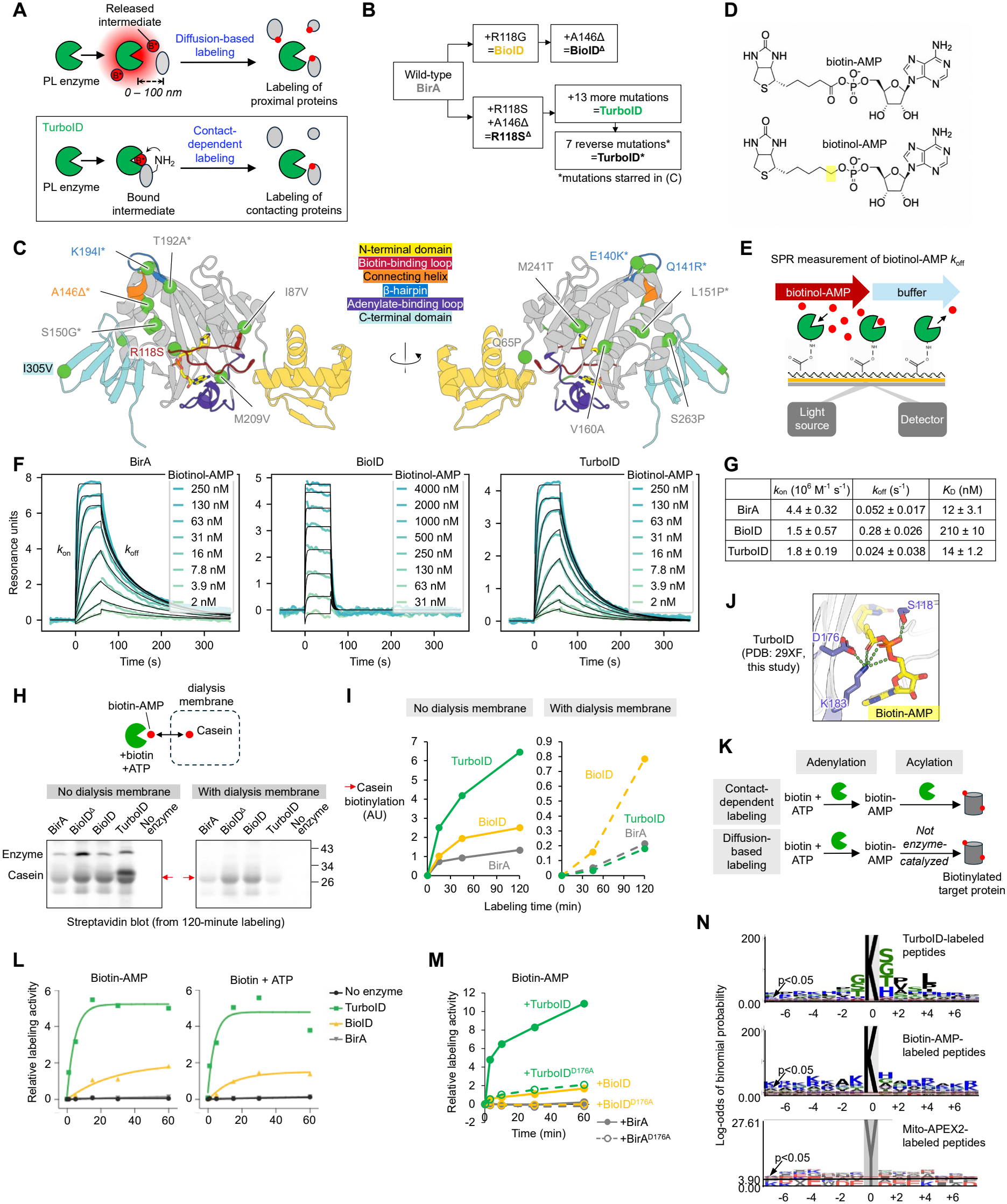
TurboID labels proteins by direct contact, without release of biotin-AMP. (**A**) Schematic showing diffusion-based versus contact-dependent proximity labeling (PL). (**B**) Mutations in TurboID, BioID, and other variants of interest. TurboID* is a reversion mutant of TurboID that biotinylates AviTag efficiently (Fig. 3A). (**C**) Structure of BirA in complex with biotinol-AMP (yellow sticks) with key domains colored (PDB: 2EWN(*23*)). Mutated positions in TurboID relative to BirA are shown as green spheres. (**D**) Structures of biotin-AMP and non-hydrolyzable biotinol-AMP. (**E**) Schematic of surface plasmon resonance (SPR) experiment to measure biotinol-AMP k_on_ and k_off_. (**F**) SPR curves for BirA, TurboID, and BioID. (**G**) Table summarizing k_on_, k_off_, and K_D_ values from SPR. Each measurement was performed 2-3 times. (**H**) Dialysis membrane experiment to evaluate labeling by released biotin-AMP. Streptavidin blot below shows biotinylation of casein (5% w/v) by a combination of contact-dependent and diffusion-based labeling (left, no dialysis membrane) and released biotin-AMP (right, with dialysis membrane). Red arrows point to biotinylated casein. Full time-course blots shown in **Fig. S1C**. (**I**) Quantitation of data in arbitrary units (AU) from experiment in (H). This experiment was performed once. (**J**) Active site of TurboID + biotin-AMP complex (PDB: 29XF, this study) showing catalytic base (D176) and K183 interacting with bound ligand. (**K**) In a contact-dependent but not diffusion-based labeling mechanism, the enzyme is required for the second acylation step. (**L**) In vitro biotinylation of GFP by chemically-synthesized biotin-AMP (left) or biotin + ATP (right), catalyzed by TurboID, BioID, or BirA under single turnover conditions. All enzymes were fused to an anti-GFP nanobody to bring GFP into proximity. This experiment was repeated twice with similar results. Streptavidin blots in **Fig. S2B**. (**M**) Same as (L) but with higher (20 µM) biotin-AMP and comparisons to D176A mutants. Background from the biotin-AMP-only condition is subtracted from all data points. Streptavidin blots in **Fig. S2C**. (**N**) Biotinylated peptide mapping data for TurboID (5-minute labeling) and APEX(*42*). Chemical labeling with biotin-AMP only (60 minutes) is shown for comparison.

## Results

### TurboID labels protein targets through direct contact

TurboID’s parental enzyme, BirA, catalyzes sequence-specific biotinylation in two steps: adenylation, where biotin and ATP are combined to form biotin-5’-AMP; and acylation, where biotin is transferred onto K53 of biotin carboxyl carrier protein (BCCP)(*12*), BirA’s sole protein substrate(*13*). TurboID was created by first screening mutations at R118 in BirA’s adenylate binding loop and then performing 29 rounds of directed evolution on BirA-R118S (**Fig. 1B-C**). BioID(*2*), a far slower promiscuous variant of BirA, has a single R118G mutation(*14*) (Fig. **S1A-B**).

To test the widely held assumption that BioID and TurboID are promiscuous because they prematurely release biotin-AMP(*1*, *2*, *9–11*, *14–16*), we used surface plasmon resonance (SPR) to measure the release of a non-hydrolyzable analog, biotinol-AMP (**Fig. 1D-E**). Consistent with previous reports(*14*, *17*), we found that BioID has a weaker affinity for biotinol-AMP than BirA, and a 5.3-fold faster off-rate (**Fig. 1F-G**). However, TurboID’s biotinol-AMP affinity and off-rate are similar to those of BirA (and other adenylate-forming enzymes(*18*, *19*)), suggesting that intermediate release is not the explanation for its promiscuous labeling behavior.

To further probe TurboID’s labeling mechanism, we used a dialysis membrane to separate each enzyme from a model protein substrate, casein (**Fig. 1H-I** and **S1C**). With a molecular weight cut-off of 8 kD, the membrane permits biotin-AMP but not large proteins to pass through. We observed that addition of the dialysis membrane suppressed biotinylation of casein by TurboID, but not by BioID. This suggests that TurboID requires direct contact to transfer biotin to acceptor proteins, whereas BioID releases sufficient biotin-AMP for through-membrane labeling.

In BirA-catalyzed site-specific protein biotinylation, D176 acts as a catalytic base to deprotonate incoming lysine nucleophiles, while K183 stabilizes the tetrahedral transition state of the acylation step (**Fig. 1J**)(*20*, *21*). We tested whether TurboID accelerates acyl biotin transfer, which would be expected for a direct contact labeling mechanism but not a diffusion-based mechanism in which the enzyme is no longer needed after it generates and releases biotin-AMP (**Fig. 1K**). Chemically synthesized biotin-AMP was added to either purified GFP (**Fig. 1L-M** and **S2A-C**) or concentrated yeast cell lysate (**Fig. S2D**), where it produced weak and non-specific biotin labeling. Addition of TurboID strongly accelerated biotinylation, but not when its D176 was mutated to alanine, supporting a direct, catalytic role for TurboID in acyl transfer. Interestingly, BioID also modestly accelerated biotin-AMP acylation, suggesting that it too catalyzes contact-dependent labeling, at least partially.

We next enriched and sequenced biotinylated peptides from trypsin-digested, 5-minute TurboID-labeled human cytosolic cell extract. TurboID showed clear preferences for certain sequence contexts (**Fig. 1N** and **S2E-F**), in contrast to chemical labeling by synthetic biotin-AMP, as well as APEX2-catalyzed labeling, which did not discriminate based on sequence surrounding the tyrosine modification site(*22*). These observations support a contact-dependent labeling mechanism in which surface features of TurboID confer chemical preferences for certain protein targets over others.

Together, our SPR, dialysis membrane, acyl biotin transfer, and peptide mapping results suggest that TurboID catalyzes promiscuous biotinylation through direct contact rather than premature release of biotin-AMP.

### BirA specificity arises from induced fit, which is dismantled by TurboID’s mutations

If TurboID labels proteins through direct contact, like BirA, then what explains its promiscuous labeling behavior? To answer this, we first considered the mechanism by which BirA selects for its native biotin acceptor protein, BCCP, discriminating against thousands of other endogenous proteins. Crystal structures of BirA(*23*) (**Fig. 2Aa**) and its related ortholog from *P. horikoshii*(*20*) (**Fig. 2Ad**), along with our computationally-predicted structure of the BirA-BCCP complex (**Fig. 2Ab**), suggest that the enzyme undergoes two major changes upon BCCP binding. First, BirA transitions from a homodimer with its BCCP docking surface entirely shielded (**Fig. 2Aa**), to a BirA-BCCP heterodimer that is energetically favored by 0.4 kcal/mol over homodimerization(*24*). Second, in the BirA homodimer(*23*), a salt bridge between R118 and D176 is positioned like a door over biotinol-AMP, occluding access (**Fig. 2B** left). In the BirA + BCCP heterodimer, the salt bridge is broken, providing access to biotin-AMP and freeing D176 to act as a catalytic base for deprotonation of BCCP K53, which is positioned 2.8 Å from it (**Fig. 2B** right).

**Fig. 2.**
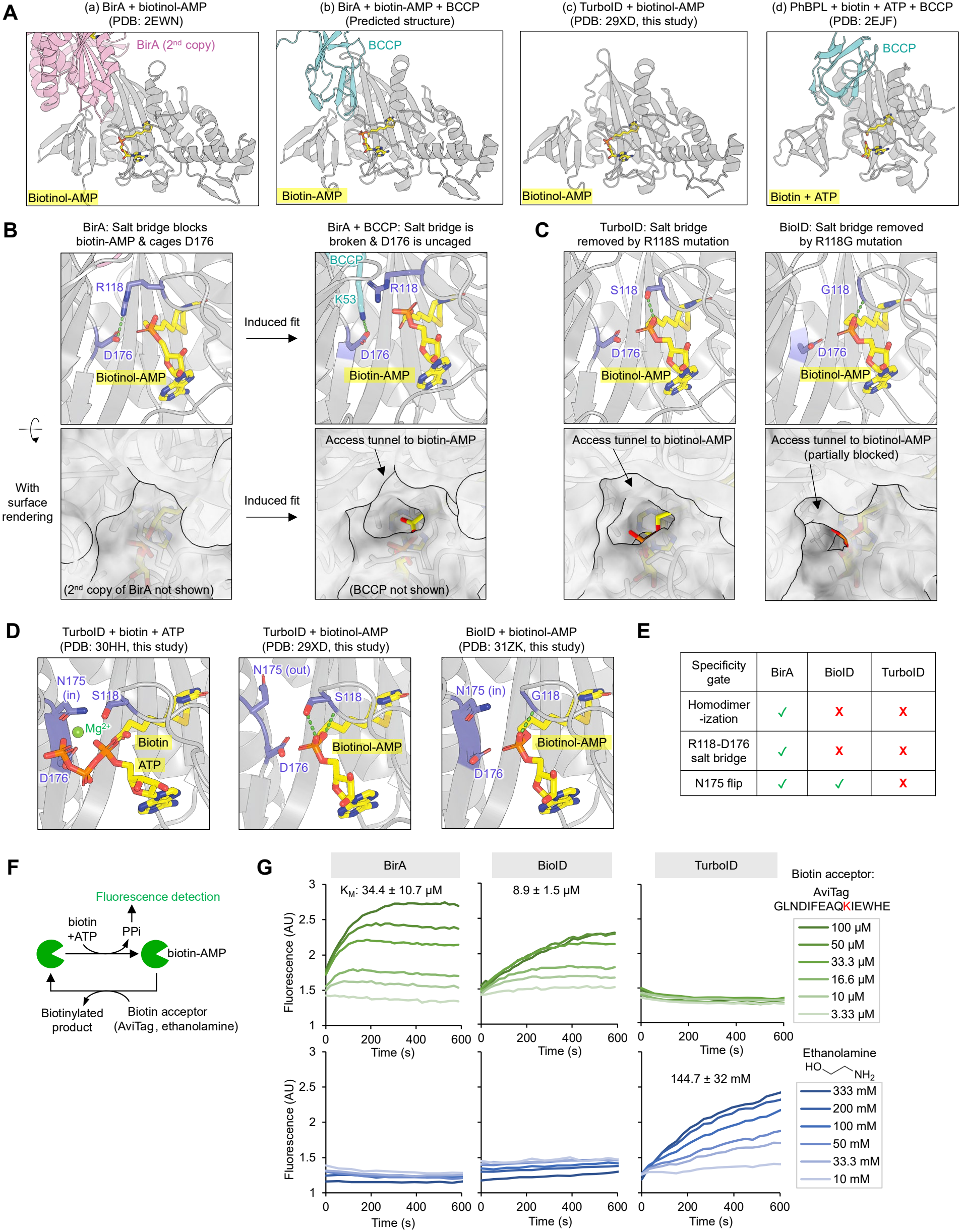
TurboID mutations dismantle BirA’s induced fit specificity mechanism. (**A**) Crystal structures of BirA(*23*) (a), TurboID (c), and *P. horikoshii* biotin ligase(*20*, *21*) (d). The computationally predicted (Protenix(*43*, *44*)) heterodimer of BirA with BCCP is shown in (b). BirA homodimerization in (a) occludes the BCCP binding surface. (**B**) Structure of the BirA active site. Induced fit caused by BCCP binding breaks the R118–D176 salt bridge that acts as a door over biotin-AMP, creating an access tunnel. (**C**) Structures of TurboID (PDB: 29XD) and BioID (PDB: 31ZK) showing constitutively open access tunnels to biotinol-AMP. (**D**) Active sites of TurboID + biotin + ATP (left), TurboID + biotinol-AMP (middle), and BioID + biotinol-AMP (right). S118 in TurboID forms an additional hydrogen bond to biotinol-AMP. The orientation of N175 flips from in (left) to out (middle) in TurboID, creating space for the incoming nucleophile. In BioID, N175 is oriented inward, occluding nucleophile access (right). (**E**) Summary of specificity gates present/absent in BirA, BioID, and TurboID. (**F**) Schematic of continuous pyrophosphate (PPi) detection assay used to measure enzyme turnover. (**G**) Time course of PPi generation by BirA, BioID, and TurboID in the presence of two different biotin acceptors: AviTag (top) and ethanolamine (bottom).

BirA’s substrate specificity therefore likely arises from induced fit or conformational selection(*20*, *21*). In the absence of cognate protein substrate, the enzyme synthesizes biotin-AMP but keeps it shielded from nucleophilic attack by both the second copy of BirA in the homodimer complex and by the R118-D176 salt bridge. Only engagement of BCCP relieves both constraints at once, breaking the homodimer interface and inducing a conformational change that exposes the ligand while uncaging the catalytic base, D176. Molecular dynamics (MD) simulations provide additional support for this induced fit mechanism (**Fig. S3**).

To understand why 15 substitutions convert the enzyme from highly specific to highly promiscuous, we determined the crystal structure of TurboID in complex with the same ligand, biotinol-AMP (**Fig. S4**). For comparison, we also solved the structure of BioID, which has a single R118G mutation and ∼100-fold lower promiscuous activity than TurboID. In striking contrast to the BirA ligand complex(*23*), crystalline TurboID and BioID are both monomeric and exhibit open access tunnels to bound biotinol-AMP due to loss of the R118-D176 salt bridge (R118 is mutated to Gly in BioID, and Ser in TurboID) (**Fig. 2C** and **S2**). As a result, the catalytic base D176 is uncaged in both structures and available to deprotonate incoming lysines. TurboID and BioID have lost both parts of the induced-fit mechanism used by BirA to exclude non-cognate biotin acceptors; instead, their active sites are constitutively accessible to nucleophiles (see **Supplementary Text 1** for further discussion of structures).

However, the structures also reveal three key differences between TurboID and BioID that may explain the much higher promiscuous labeling activity of the former. In TurboID, S118 forms two hydrogen bonds to bound ligand -from its backbone amide to the bridging oxygen of biotin-AMP, and from its sidechain hydroxyl to the phosphate oxygen (**Fig. 2C**). In BioID, 118 is mutated to glycine, so only a single hydrogen bond between the backbone amide and phosphate oxygen is observed. This difference could contribute to both slower biotin-AMP dissociation in TurboID, and transition state stabilization that accelerates the acylation step. Second, we observe that the adenosine binding loop is ordered in TurboID, but disordered in BioID; this could also help to explain biotin-AMP’s slower dissociation from TurboID.

Third and most interestingly, the structures show a difference in the orientation of N175, adjacent to the catalytic base D176 and positioned at the mouth of biotin-AMP’s access tunnel. As described in **Supplementary Text 2**, N175 and D176 both coordinate the Mg^2+^ ion required for adenylation; N175 is therefore turned inward toward the active site in the TurboID + biotin + Mg^2+^ATP complex (**Fig. 2D** left). In the biotinol-AMP complex, however, N175 points outward, away from TurboID’s active site, creating additional space for the incoming nucleophile (**Fig. 2D** middle). This differs from BioID, in which N175 is oriented inward in the biotinol-AMP-bound structure, occluding nucleophile access (**Fig. 2D** right). We speculate that N175 may flip out of BioID’s (and likely BirA’s) active site when binding of cognate substrate induces an appropriate conformational change. N175 could therefore serve as a third selectivity filter, which is dismantled in TurboID but not in BioID (**Fig. 2E** and **Supplementary Text 2**).

As an experimental test of this selectivity model, we used a continuous pyrophosphate detection assay (**Fig. 2F**) to measure the turnovers of BirA, BioID, and TurboID in the presence of cognate or non-cognate biotin acceptors. For the cognate acceptor, we used the 15-amino acid AviTag (*25*, *26*), an engineered peptide mimic of BirA’s BCCP. Ethanolamine was used as the non-cognate acceptor because it can be supplied at millimolar concentrations to simulate proximity. **Fig. 2G** shows that both BirA and BioID turned over ATP to PPi in the presence of AviTag, while TurboID had no detectable reaction up to 100 μM AviTag. This suggests that TurboID’s substrate recognition has been significantly altered, which is discussed in detail below. Interestingly, only TurboID showed turnover with ethanolamine, while BirA and BioID had no detectable reaction up to 333 mM ethanolamine. This is consistent with our model in which BirA-bound biotin-AMP is completely protected from nucleophiles, even very small ones such as ethanolamine, while TurboID-bound biotin-AMP is constitutively accessible. Though BioID also has an access channel to biotin-AMP (**Fig. 2C**), the inward orientation of its N175 sidechain may limit ethanolamine access, explaining the observed lack of turnover. Correspondingly, MD simulations show that ethanolamine is fully excluded from monomeric BirA’s active site (**Fig. S5A**). Though ethanolamine can reach the active sites of both BioID and TurboID in the simulations, it has significantly shorter residence time in the former (**Fig. S5B**).

Collectively, our data suggest that BirA uses a multi-tiered induced-fit mechanism to achieve extraordinary substrate specificity – including an N175 switch that has not previously been described. TurboID’s mutations dismantle all of these mechanisms, while BioID dismantles some of them.

### Engineering improved TurboID variants

Based on our understanding of TurboID’s mechanism, we hypothesized that some of its surface features may repel or collide with certain target proteins, explaining their missed detection in proteomic experiments. We reasoned that modification of TurboID’s protein docking surface may allow it to biotinylate a wider range of protein substrates. Furthermore, due to structural coupling between the protein binding surface and TurboID’s catalytic features, engineered variants could potentially exhibit other improvements, such as reduced biotin scavenging.

Crystal structures and the computationally-predicted complex of BirA with BCCP (**Fig. 2A**) suggest that TurboID engages with protein substrates via its connecting helix, beta hairpin, and proximal CTD loop. These regions are especially flexible in both MD simulations (**Fig. S3**) and HDX-MS measurements (**Fig. S6**). To test their functional importance, we made use of the observation that TurboID shows reduced recognition of AviTag (**Fig. 3A**). Systematic reversion of TurboID mutations back to wild-type identified 7 that were important for AviTag recognition (**Fig. S7**); these are all localized to the connecting helix and beta hairpin regions (**Fig. 3B**).

**Fig. 3.**
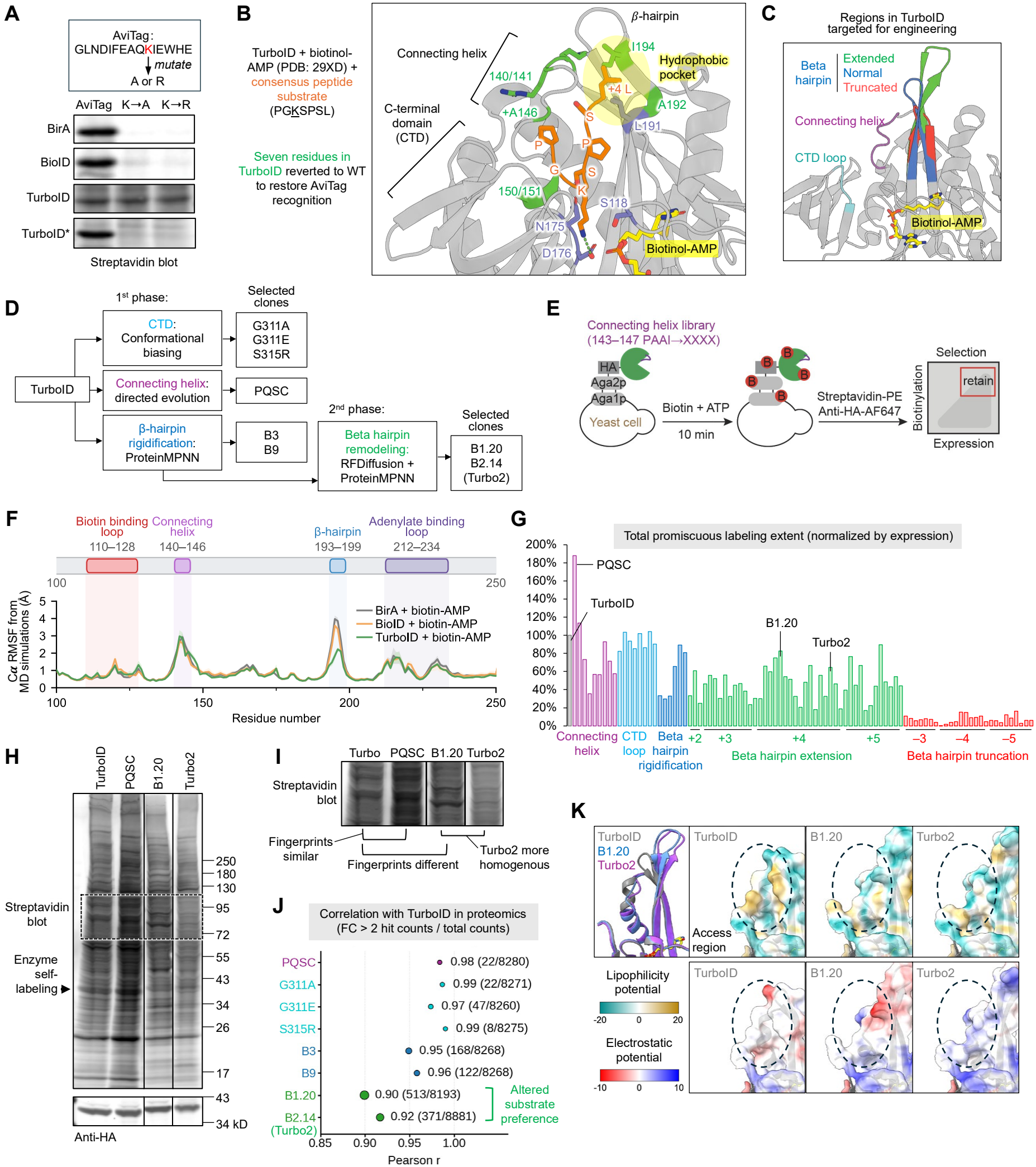
Re-engineering TurboID’s protein substrate docking surface. (**A**) TurboID shows reduced labeling of AviTag. TurboID*, with 7 mutations reverted back to WT, biotinylates AviTag efficiently. (**B**) TurboID structure showing possible binding pose of consensus peptide from TurboID site mapping data (Fig. 1N). Residues reverted to WT in TurboID* are colored green. (**C**) Regions of TurboID targeted for engineering. The beta hairpin was extended or truncated. (**D**) Overview of engineering. (**E**) Schematic of yeast display selection used to enrich active clones from connecting helix library. (**F**) Top: Domain structure of TurboID residues 100–250. Bottom: Cα root-mean-square fluctuation (RMSF) from the first 1 μs MD simulations of each enzyme in complex with biotin-AMP. BirA is simulated as a monomer. (**G**) Summary of promiscuous labeling activities of TurboID variants, normalized to the activity of TurboID, which is set to 100%. Variants were expressed in the cytosol of HEK 293T cells, biotin was added for 10 minutes, then cells were fixed and permeabilized, stained with streptavidin-PE and anti-HA-Alexa Fluor 647, and analyzed by flow cytometry (see Methods). (**H**) Representative streptavidin blots showing PQSC variant with high activity but similar fingerprint to TurboID, and B1.20 and Turbo2 with fingerprints distinct from TurboID. Full blots shown in **Fig. S9**. (**I**) Zoom of boxed region in (H). (**J**) Summary plot of preliminary proteomic analysis of 8 TurboID variants. Pearson correlation of each dataset with the TurboID dataset is shown; dot sizes reflect the percentage of proteins with fold-change >2 (shown in parentheses). (**K**) Comparison of hydrophobicity (top) and electrostatic (bottom) surface potentials of the protein substrate docking regions of TurboID, B1.20, and Turbo2. The latter two are computationally-predicted structures.

To remodel TurboID’s protein substrate binding surface, we performed three separate engineering campaigns for the connecting helix, beta hairpin, and CTD loop (**Fig. 3C-D, S8A-B,** and **Supporting Text 4**). The CTD was mutated via conformational biasing(*27*) to shift TurboID towards the “open” and possibly more substrate-accessible conformation observed in MD simulations (**Fig. S8C-D**). We constructed a combinatorial library of mutations in the connecting helix and used yeast surface display to select for variants with increased promiscuous activity (**Fig. 3E** and **S8E-F**). For the beta hairpin, MD simulations of biotin-AMP complexes show that it is more rigid in TurboID than in BirA and BioID, which may reduce the entropic penalty of engaging with diverse protein substrates (**Fig. 3F** and **S3**). We therefore used ProteinMPNN(*28*) and RFDiffusion(*29*) to attempt to further rigidify this structure, exploring a range of truncated, same-length, and extended designs (**Fig. S8G**).

TurboID variants were assessed by labeling intensity as well as banding patterns (“fingerprints”) on streptavidin blots of lysed HEK 293T cells, following 10-minute biotinylation in live cells (**Fig. S9**). Several CTD and connecting helix variants showed slightly higher labeling intensities than TurboID; the best one, a triple mutant in the connecting helix (“PQSC”), was 2-fold more active (**Fig. 3G-I**). For the beta hairpin redesigns, we found that truncation led to a major reduction in labeling intensity, while hairpin rigidification or extension produced, in some cases, altered streptavidin fingerprints that suggest modified protein substrate preference. Most variants showed a few strongly labeled bands (e.g., B1.20), which likely represent especially preferred endogenous substrates (**Fig. 3H-I**). To minimize such bias, we generated additional designs with charged or hydrophobic residues on the substrate-facing side of the hairpin removed. These variants, such as B2.14, produced more homogeneous banding patterns on streptavidin blots (**Fig. 3H-I**).

Eight TurboID variants with elevated activity or altered streptavidin fingerprints were selected for prelimimary proteomic analysis. Consistent with our streptavidin blots, mass spectrometry showed that diversifying the beta hairpin, but not the connecting helix or CTD, altered protein substrate preference compared to TurboID (**Fig. 3J-K** and **S10**).

### Characterization of TurboID variants

Three variants were selected from the eight for more in-depth characterization: PQSC, with the highest labeling activity, and B1.20 and B2.14 (renamed “Turbo2”), with proteome enrichments most divergent from that of TurboID (**Fig. 4A**). We first compared their labeling speeds and found that, in HEK 293T cells treated with 500 μM biotin, PQSC and B1.20 were both ∼50% faster than TurboID, while Turbo2’s speed was similar (**Fig. 4B**). B1.20 and especially Turbo2 also showed reduced background labeling prior to exogenous biotin addition, consistent with reduced biotin scavenging (**Fig. 4C**). We estimated their biotin affinities using the continuous pyrophosphate detection assay (**Fig. 2F**) and confirmed that B1.20 and Turbo2 bound to biotin >10-fold more weakly than TurboID (**Fig. 4D**). This unexpected property addresses one of TurboID’s major limitations and should enhance user control over labeling time windows in proteomic experiments.

**Fig. 4.**
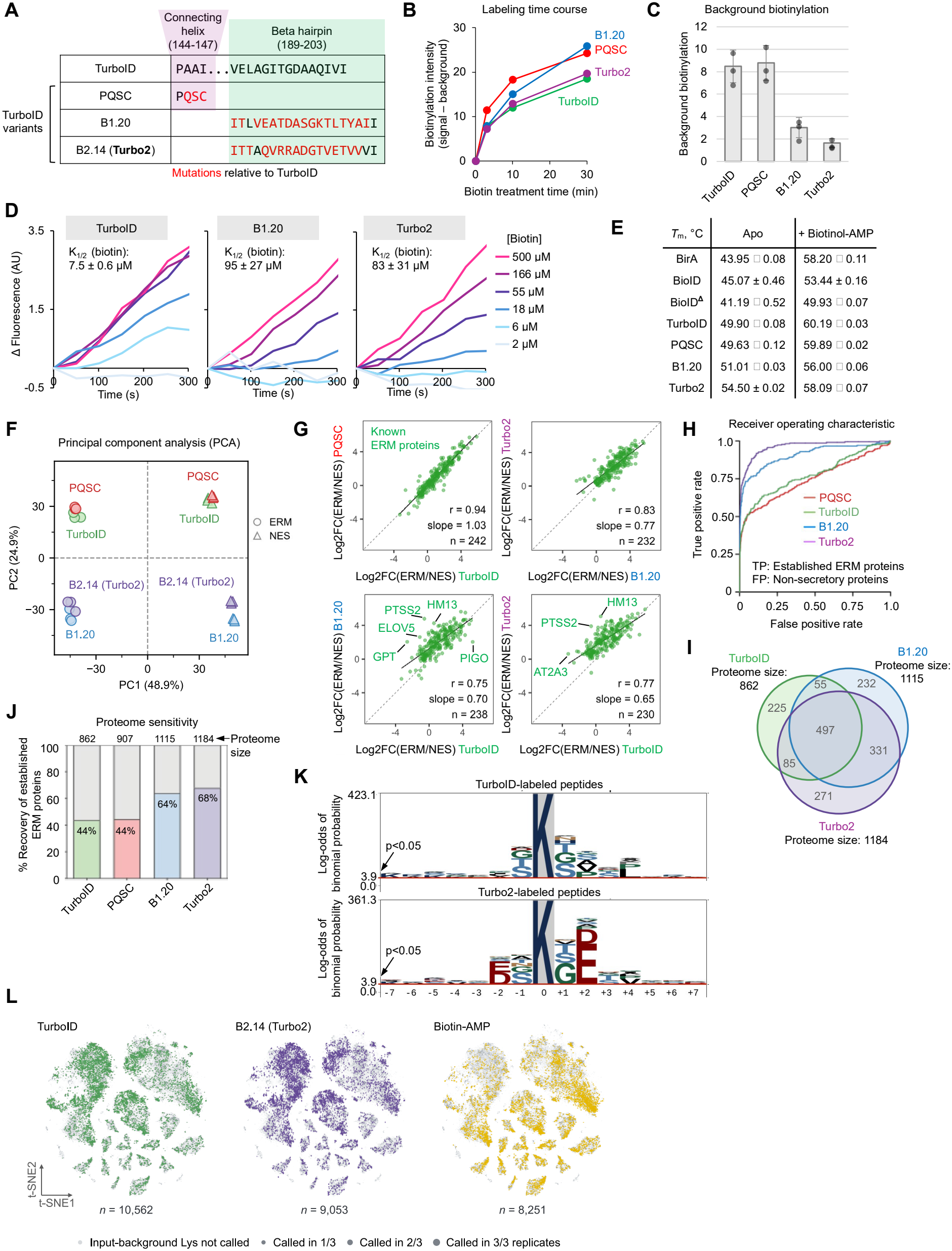
Characterization of improved TurboID variants. (**A**) Three variants selected for in-depth characterization and their mutations relative to TurboID. (**B**) Biotinylation time course in HEK 293T cells. Streptavidin blot (**Fig. S11A**) intensities were quantified, with background from the no-biotin condition subtracted. Similar results were obtained three times. (**C**) Quantification of background signal from the no-biotin condition for each TurboID variant. Streptavidin blots in **Fig. S11A**. Standard deviations from three independent experiments. (**D**) Biotin affinity estimation using PPi assay from Fig. 2F. K_1/2_ is the biotin concentration needed to reach half of the observed maximum velocity. (**E**) Melting temperatures (T_m_) of BirA/TurboID variants by differential scanning fluorimetry (DSF). Proteins were measured at 5 μM +/-200 μM biotinol-AMP. (**F**) Principal component (PC) analysis of ERM proteomic datasets. (**G**) Scatter plots showing relative enrichments (Log2 fold change of ERM/NES intensity ratios) of known ERM proteins by each TurboID variant. (**H**) Receiver-operating characteristic (ROC) plots of proteins ranked by ERM/NES ratio. (**I**) Overlap of the final ERM proteomes (5% false positive rate cutoff). (**J**) Sensitivity of ERM proteomes, calculated as percentage of 277 established ERM proteins recovered. (**K**) Sequence preferences of TurboID and Turbo2, from sequencing of biotinylated peptides from labeled HEK 293T cytosol. (**L**) t-SNE plots of SaProt-650M-AF2(*31*) lysine embeddings, showing the distribution of TurboID- and Turbo2-labeled peptides relative to the input background of 353,599 human lysine sites, drawn from proteins quantified in all runs. Map of peptides chemically labeled by biotin-AMP shown at right for comparison.

BioID and miniTurbo have also been reported to exhibit lower background labeling prior to biotin addition, compared to TurboID. However, this results in large part from the reduced stability of these enzymes, which causes them to be continuously degraded until biotin addition stabilizes them and restores protein levels (*1*, *9*). Melting temperatures, measured by differential scanning fluorimetry (DSF), showed that BioID is much less stable than TurboID in both the apo state and when bound to biotinol-AMP (**Fig. 4E**). By contrast, B1.20 and especially Turbo2 were more stable than TurboID in the apo state, and similarly stable when bound to biotinol-AMP.

We next evaluated the variants by proteomic mapping of the ER membrane (ERM) facing cytosol in HEK 293T cells. This compartment has been extensively characterized by both PL methods and by biochemical fractionation, yielding a high-quality list of “true positive” proteins with which we can assess labeling sensitivity. All TurboID variants showed clean targeting to the ERM by fluorescence microscopy (**Fig. S11C**). For normalization, we prepared matched constructs localized to the cytosol via fusion to a nuclear export sequence (NES).

Principal component analysis of the mass spectrometry data showed that TurboID and PQSC samples clustered together, while B1.20 and Turbo2 samples were separated from TurboID (**Fig. 4F**). Correspondingly, scatter plots comparing ERM/NES enrichment ratios for known ERM proteins showed high correlation between PQSC and TurboID samples, while B1.20 vs. TurboID and Turbo2 vs. TurboID were more divergent, indicative of modified substrate preferences (**Fig. 4G**). Excitingly, some proteins poorly enriched by TurboID, such as PTSS2 and HM13, were strongly enriched by both B1.20 and Turbo2. We also assessed the quality of each dataset by plotting receiver operating characteristic (ROC) curves for the ranked protein lists (**Fig. 4H**). While all enzymes showed good separation of true positives (established ERM proteins) from false positives (proteins lacking prior ER or secretory annotation), B1.20 and Turbo2 were considerably better (sharper elbows in their ROC curves), indicative of higher proteome quality. This was borne out when we filtered each dataset by p-value and determined the sensitivity and specificity at every possible proteome size (**Fig. S11I**). To generate final ERM proteomes, we applied a 5% false positive rate cutoff to each dataset. The three resulting ERM proteomes were comparable in size and precision (**Fig. 4I**), while Turbo2 recovered the highest percentage of true positives (68% sensitivity, compared to 44% for TurboID) (**Fig. 4J**).

Together, our characterization suggests that Turbo2 achieves multiple goals at once. Its biotin affinity is reduced, resulting in lower background labeling and higher temporal precision. As a result of the short, controlled labeling time window, its spatial specificity is also higher, likely because Turbo2 does not integrate nonspecific contact events over hours to days like TurboID does. The higher spatial specificity allowed us to cut off at a lower point in the ranked list, so that more true positives were retained, boosting proteome sensitivity. Turbo2’s thermal stability is also near the higher end of the range observed for human proteins (*30*), while TurboID’s T_m_ is near the lower end.

Our proteomic data also showed that Turbo2’s protein substrate preferences are altered compared to TurboID’s (**Fig. 4K**). This was confirmed by direct sequencing of Turbo2-labeled peptides (**Fig. S12** and **S13**). Instead of a preference for Leu at the +4 position, Turbo2 showed a preference for Glu and Asp at the +2 and -2 positions (explaining its enrichment of PTSS2 and HM13, which have multiple KX(D/E) motifs). Computational modeling did not offer an explanation for these preferences (**Figure S12C**), but it is possible that they increase the pKa of lysine, helping to steer it in its protonated form towards the negatively charged phosphate that is visible at the end of the biotin-AMP access tunnel (**Figure 2C**). We used the peptide data to more comprehensively analyze the distribution of labeled sites across the human proteome. t-SNE analysis in the SaProt-AF2-650M(*31*) lysine embedding space showed that the protein substrate scopes of TurboID and Turbo2 are similarly broad, and noticeably different from the proteome coverage produced by biotin-AMP chemical labeling (**Fig. 4L**).

Therefore, due to its multiple beneficial characteristics, we recommend Turbo2 as a replacement for TurboID, which should lead to superior outcomes in proteome mapping experiments. The PQSC variant could also be valuable in situations where maximal labeling yield is desired, though it continues to scavenge endogenous biotin like TurboID.

## Discussion

The three major consequences of this work are that, first, it enables accurate interpretation of TurboID experiments and datasets. TurboID’s spatial specificity is higher than previously thought (zero radius), and some proteins/lysines are preferred over others due to the need for direct contact with TurboID’s active site. Second, our Turbo2 variant, made possible through mechanistic understanding of TurboID, exhibits higher spatial and temporal specificity than TurboID, offering benefits to PL users. Third, the direct comparison of BirA, BioID, and TurboID reveals determinants of enzyme specificity and promiscuity that may be applicable to other enzyme classes as well, such as the ATP-dependent ligase LplA(*32*) and tRNA synthetases. Additionally, since TurboID is a frequent target of protein engineering and computational design campaigns(*8*, *11*, *33–35*), our mechanistic understanding and large collection of mutational data should be beneficial for the protein design field.

BirA’s extraordinary sequence specificity has enabled it to be used for many site-specific protein labeling applications, including receptor imaging in cells with quantum dots(*36*), proximity-specific ribosome profiling(*37*), and protein-protein interaction detection(*38*). Previous studies have understood BirA’s specificity to arise from a homodimer-to-heterodimer transition(*39–41*) as well as BCCP/AviTag-induced uncaging of its catalytic base(*20*, *21*). Here, we identified the N175 switch as a likely third specificity filter. BirA achieves extraordinary specificity by combining all three filters. In BioID, the first two filters but not the N175 switch are lost. TurboID, which has much higher promiscuous labeling activity, lacks all three filters. Though 14 out of 15 TurboID mutations were generated by random mutagenesis and enriched by yeast display-based selection(*1*), they work in perfect synchrony to stabilize the open, monomeric conformation and provide constitutive access to bound biotin-AMP.

Despite its faster rate of biotin-AMP release, we suspect that BioID also labels proteins in cells primarily by a contact-dependent mechanism. This conclusion is based on BioID’s preference for lysines in certain sequence contexts and its ability to accelerate protein labeling by chemically synthesized biotin-AMP in vitro (**Fig. S2**). Though BioID may release a considerable amount of biotin-AMP over an 18-24-hour period in cells, this pool should be much less reactive than enzyme-bound biotin-AMP, which is activated by a hydrogen bond to K183 and proximal to the catalytic base D176 that helps to deprotonate incoming lysine nucleophiles.

Finally, our study showcases both the utility and the limitations of computational methods for protein structure prediction. AlphaFold 3, ProteinMPNN, and RFDiffusion were instrumental for engineering Turbo2. We used Protenix to predict the structure of the BirA-BCCP complex, important for understanding BirA’s induced fit mechanism. However, no computational model was able to predict the N175 switch that we observed in the TurboID and BioID crystal structures. Mechanistically-directed experimental structure determination remains essential for functional understanding of proteins and especially enzymes.

## Acknowledgments

A.Y.T. received funding from NIH (R01GM163165 and R01MH135934), NSF (MFB Grant 2330686), California Institute for Regenerative Medicine, GPCR collaborative of the St. Jude Children’s Research Hospital, Stanford Bio-X, Biohub San Francisco, Mathers Foundation, and Phil and Penny Knight Initiative for Brain Resilience. R.T. and S.D. were each funded by NIH K99 awards (1K99GM16300501 and 5K99CA297018, respectively). We thank the Max Planck Society (I.S.), Stanford Graduate Fellowship program (Z.L.), National Science Foundation Grant (2322801 to S.M.) and Biohub San Francisco (S.M.). We thank Michael Eckart and Jessica Tran from the Stanford PAN facility for help and direction with SPR experiments. Kirill Kovalev assisted with diffraction data collection at PETRA-III, Yuxuan Zhuang and Ron Dror provided helpful discussions and suggestions on MD simulation analysis, and the Stanford Research Computing Center provided computational resources.

## Funding

National Institutes of Health grant R01GM163165 (AYT)

National Institutes of Health grant R01MH135934 (AYT)

National Science Foundation grant 2330686 (AYT)

California Institute for Regenerative Medicine (AYT)

GPCR collaborative of the St. Jude Children’s Research Hospital (AYT)

Stanford Bio-X (AYT)

Biohub San Francisco (AYT, SM)

Mathers Foundation (AYT)

Phil and Penny Knight Initiative for Brain Resilience (AYT)

National Institutes of Health grant 1K99GM16300501 (RT)

National Institutes of Health grant 5K99CA297018 (SD)

Max Planck Society (IS)

Stanford Graduate Fellowship (ZL)

National Science Foundation Grant 2322801 (SM)

## Author contributions

S.A.D., R.T., and A.Y.T. designed the study. R.T., S.A.D., and S.W.C. performed biochemical experiments. R.T. performed Turbo2 engineering and other in-cell experiments. Z.L. performed MD simulations and associated computational modeling. E.H., S.N., and I.S. performed X-ray crystallography: E.H. produced, purified, and crystallized enzymes; S.N and I.S. crystallized, refined, and interpreted enzyme structures. S.A.D., R.T., Z.L., M.G.K., D.S., D.G.J., H.W.L., and J.S.K. performed proteomics: S.A.D. and R.T. prepared ERM proteomics samples and interpreted data; S.A.D., M.G.K., and H.W.L. prepared site mapping samples and interpreted data; D.S., D.G.J., and J.S.K. performed LC-MS/MS experiments; and Z.L. and S.A.D. performed computational analyses. P.D. and S.M. performed HDX-MS. S.A.D. synthesized biotin-AMP. S.A.D. and P.E.C. performed preliminary experiments, leading A.Y.T. to conceive the study. A.Y.T., R.T., and I.S. wrote the manuscript with input from all authors.

## Competing interests

Authors declare that they have no competing interests.

## Data, code, and materials availability

Crystallography data have been deposited in the Protein Data Bank and are publicly available as of the date of publication. Source data, sequences, and proteomics data will be made available on Zenodo and other servers upon final publication. Scripts used in the analysis will be available on GitHub.

## Supplementary Materials

Materials and Methods Supplementary

Text 1 to 4

Figs. S1 to S17

References (*45–99*)

## Notes

### Competing Interest Statement

The authors have declared no competing interest.

