## Supplementary Information for "From extraordinarily specific to highly promiscuous: How TurboID dismantles BirA induced fit for contact-dependent proteome labeling"

Corresponding authors: ayting@stanford.edu and Ilme.Schlichting@mr.mpg.de


**The PDF file includes:**

Materials and Methods
Supplementary Text 1 to 4
Figs. S1 to S17
References

### Materials and Methods

**Synthesis of biotin-AMP.** 1-Ethyl-3-(3-dimethylaminopropyl)carbodiimide hydrochloride (EDCI·HCl, 0.65 g, 3.4 mmol) was added to a solution of Biotin (83 mg, 0.34 mmol) and adenosine-5′-monophosphate disodium salt (120 mg, 0.31 mmol) in water (0.75 mL) and pyridine (0.75 mL). The reaction mixture was stirred at 4 °C overnight. The mixture was diluted with water, washed twice with ethyl acetate, and purified by HPLC. The collected fractions were lyophilized to yield the desired product as a white solid (7.46 mg, 3.9%).

**Cloning and mutagenesis.** For all constructs, PCR fragments were amplified using Q5 polymerase (NEB). Mutations were introduced using overlap extension PCR using primers containing the indicated mutations. Gel-purified PCR products were ligated into the linearized vector using T4 ligation or Gibson assembly. Ligated plasmids were introduced into NEB Stable bacteria by heat-shock transformation.

**Expression and purification of PL enzymes from *E. coli*.** Plasmids with pET21-(PL enzyme variant)-His6 were transformed into BL21 (DE3) competent cells and single colonies were inoculated in Luria Broth (LB) supplemented with 100 ug/mL Carbenicillin (Cb) for overnight culture at 37 °C, shaking at 220 RPM. To begin outgrowth, 10 mL of saturated culture was added to 1L of sterile LB + Cb (1:100 dilution) in a baffled 2.8L flask and placed at 37 °C, shaking at 220 RPM, until OD reached 0.6-0.8, after which 1mM IPTG was added for induction and flasks were transferred to the 30 °C shaking incubator for 3 hours. Cultures were then pelleted by centrifugation at 8,000xg for 20 minutes. Pellets were flash frozen and stored at –80 °C.

Bacterial cell pellets were lysed by resuspension in 10 mL of chilled lysis buffer (50 mM Tris-HCl pH 7.5, 300 mM NaCl, 5% Glycerol, 1 mM PMSF, 1X protease inhibitor cocktail (PIC, Thermo Scientific)) and sonicated on ice with a 1/8” microtip for 8 x 15s pulses on 50% amplitude, allowing 3 minutes of cooling on ice in between pulses. Lysates were clarified by centrifugation at 14,000xg for 30-40 min at 4 °C, and the supernatant was retained. The supernatant was added to 2 mL of pre-equilibrated 50% slurry Nickel-NTA resin (MCLabs) and gently rotated at 4 °C for 1 hour. Lysate + Ni-NTA resin was then loaded onto a gravity column at 4 °C and washed with 200 mL of wash buffer (50 mM Tris-HCl pH 7.5, 300 mM NaCl, 5% Glycerol, 30 mM imidazole), then eluted from the column in 12 mL of elution buffer (50 mM Tris-HCl pH 7.5, 300 mM NaCl, 5% Glycerol, 300 mM imidazole). Following elution, DTT was added to final concentration of 1 mM, and sample was filtered through 0.22 uM PVDF (low protein binding) filter membrane and concentrated with a 10 kDa MWCO Amicon filter to approximately 5 mg/mL for size exclusion chromatography (SEC).

SEC was performed with the AKTA go chromatography system FPLC. Superdex 75 10/300 GL column was equilibrated with SEC buffer (50 mM Tris-HCl pH 7.5, 150 mM NaCl, 5% glycerol, 1 mM DTT) and protein sample was loaded onto either 0.5 mL or 1 mL loop. Sample was injected onto Superdex column at 0.4 mL/min and fractions of 0.5mL were collected for any UV reading above 5 mAu, with the correct size peak usually emerging between 10-11 mL. Fractions were run on 4-12% SDS-PAGE and visualized with Coomassie blue to determine purest fractions, which were then pooled, concentrated to 5 mg/mL, aliquoted, and flash frozen.

**Surface Plasmon Resonance (SPR).** Measurements were performed using a Biacore T200 SPR System. Enzymes were immobilized on Cytiva CM5 sensor chips. Each flow cell was first activated via EDC/NHS reactive ester activation, then enzyme was flowed onto flow cell at a concentration of 20 ng/uL using a flow speed 5 uL/min until the R_L corresponded to a theoretical Rmax of ~50. NHS was quenched with 1 M ethanolamine-HCl. Next, concentrations ranging from 0.0078 uM to 4 uM biotinol-AMP were injected for 60s and dissociation was monitored for 300s. Kinetic analysis was performed using Biacore T200 evaluation software with average blank subtraction and global kinetic fit for each set of curves. Artifacts around the time of start/stop of injection (large spikes) were not included in kinetic analyses.

**Dialysis membrane assay for testing contact-dependent labeling.** Pur-A-Lyzer Mini dialysis tube (Sigma Aldrich, PURN60010) with MWCO 6-8 kDa was used for dialysis membrane assays. Reaction buffer consisted of phosphate-buffered saline (PBS) supplemented with 500 μM biotin, 1 mM ATP, and 5 mM $MgCl_2$. Biotin ligase (3 μM) in 300 μL reaction buffer was placed in a 1.5 mL centrifuge tube. A Pur-A-Lyzer Mini dialysis device was installed on the tube, and 150 μL of reaction buffer containing 0.2–5% (w/v) milk was added into the dialysis chamber, separated from the biotin ligase solution by the 6–8 kDa MWCO membrane. For the no-membrane condition, biotin ligase was directly added to a PCR tube containing 150 μL of reaction buffer supplemented with 0.2–5% (w/v) BSA and 0.2–5% (w/v) milk to a final concentration of 3 μM. The reaction was performed at either room temperature or 37 °C. 25 μL aliquots were collected from the reaction mixture and boiled in 1× Laemmli sample buffer to quench the reaction. Samples were analyzed by SDS-PAGE followed by streptavidin blotting.

**In vitro biotinylation of purified GFP.** GFP and biotin ligase fused to a GFP nanobody were reconstituted in 25 μL PBS in a PCR tube and incubated for 5 min at room temperature to allow complex formation. 225 μL of either Biotin-AMP solution or a biotin + ATP + $MgCl_2$ solution was added to initiate the in vitro biotinylation reaction, which was performed at either room temperature or 37 °C. Final concentrations in the reaction mixture were 1.5 μM biotin ligase–GFP nanobody fusion, 1.5 μM GFP, 15 μM biotin-AMP (or 500 μM biotin), 1 mM ATP, and 5 mM $MgCl_2$. At the indicated time points, 25 μL aliquots were collected from the reaction mixture and boiled in 1× Laemmli sample buffer to quench the reaction. Samples were analyzed by SDS-PAGE followed by streptavidin blotting.

**In vitro biotinylation of GFP (single turnover).** Single-turnover labeling kinetics were measured using GFP-fused TurboID, BioID, or wild-type BirA and purified GFP as a noncognate protein substrate. Reactions were performed in PBS containing 10 μM biotin ligase, 10 μM GFP, 1 mM $MgCl_2$, and 1 mM DTT. Two reaction formats were evaluated: a second-step acyl biotin transfer initiated with 2 μM biotin-AMP, and a complete biotinylation reaction initiated with 2 μM biotin and 5 mM ATP. For each condition, the enzyme and GFP were preincubated for 10 min at room temperature. Reactions were carried out at 37 °C in a total volume of 70 μL. At 0, 1, 5, 15, 30, and 60 min, 10-μL aliquots were removed and immediately quenched with 4 μL of 6× SDS sample buffer containing 1.5% formic acid. Samples were analyzed by SDS–PAGE and immunoblotting, and GFP biotinylation was quantified from the streptavidin signal and normalized to the corresponding GFP protein signal (detected by Ponceau staining). Relative labeling intensities were plotted as a function of time and fitted to a single-exponential association model to obtain observed rate constants, $k_{obs}$.

**In vitro biotinylation of concentrated yeast lysate.** Concentrated yeast lysate was generated by mechanical grinding as previously described. Wild-type BirA, BioIDdelta, or TurboID was preincubated with biotin-AMP for 15 min at room temperature. In parallel, concentrated yeast lysate was supplemented with biotinol-AMP and glycerol and maintained on ice. Labeling reactions were initiated by combining the enzyme–biotin-AMP mixture with the yeast lysate mixture and incubating at 37 °C. Each 20 μL reaction contained 20 μM BirA-family enzyme, 100 μM biotin-AMP, 1 mM biotinol-AMP, and 5% glycerol in concentrated yeast lysate. For analysis of the complete biotin ligation reaction, biotin-AMP was replaced with 100 μM biotin. No-enzyme controls were prepared in parallel. At 120 min, 3-μL aliquots were removed and immediately quenched by dilution into 90 μL ice-cold PBS containing 0.1% formic acid. Ten microliters of each quenched sample was mixed with 10 μL of 6× protein loading buffer and incubated at 37 °C for 30 min. Samples were analyzed by SDS–PAGE, with 10 μL loaded per lane, followed by detection of protein biotinylation by streptavidin blotting and total protein staining.

**X-ray crystallography.** TurboID was crystallized at room temperature by mixing 1-2 ul of protein (10 mg/ml in 50 mM Tris-HCl pH 7.5, 200 mM KCl, 5 % glycerol with molar excess of biotin or biotinol-AMP) with an equal volume of the reservoir solution (20-25% PEG 6000, 100 mM MES 6.0, 10mM $MgCl_2$). Crystals (50-200 μm) appeared after a few days. The biotin-AMP complex was generated *in situ* by incubating TurboID.biotin crystals with ~ 100 mM MgATP for a short time. In all cases, the cryoprotectant contained 20 -25 % glycerol or ethylene glycol. Crystals were cryocooled by dipping into liquid nitrogen. Diffraction data were collected at the Swiss Light Source, beamline PXII using 1.0 Ang wavelength, with the crystal kept at 100K. The diffraction data were indexed and integrated with XDS(*45*), and scaled using either Xscale or Aimless. The structure was solved by molecular replacement using a monomer of BirA as a search model (2EWN). Model building and refinement was carried out iteratively using Coot(*46*) for model building, and Refmac(*47*) and Phenix(*48*) for refinement. All molecular diagrams were generated using PyMOL.

**Computational structure modeling**. Initial protein and protein-ligand complex structures were generated by co-folding of protein sequences and ligand SMILES with two deep-learning-based structure prediction models: Protenix-v1(*43*, *44*, *49*) (training-data cutoff 2025-06-30) and Boltz-2(*50*, *51*), on a single NVIDIA RTX PRO 6000 Blackwell Workstation Edition GPU. Protenix-v1 was run with multiple sequence alignment (MSA) and structural template features enabled. Other settings are kept at the default. Boltz-2 was run in parallel on the same set of systems with 10 recycling steps, 5 diffusion samples per input, and guided potentials enabled. MSAs are computed on the fly through the default MSA server(*52*). For consensus peptide binding visualization, the peptides were aligned to the substrate lysine (K53) loop in the computational prediction of the BirA-BCCP complex.

**Continuous pyrophosphate (PPi) detection assay for evaluating enzyme turnover.** The pyrophosphate (PPi) assay was performed using the PhosphoWorks Fluorimetric Pyrophosphate kit (AAT Bioquest, #21611). Reaction buffer consisted of 25 mM HEPES, 100 mM NaCl, and 2 mM $MgCl_2$. Acceptor master mixes were prepared by serial dilution of acceptors, ethanolamine hydrochloride (98.0% purity; MedChemExpress, HY-W035903) or AviTag peptide (≥95% purity; custom synthesis from GenScript), in reaction buffer to 3× their final assay concentrations. The PPi sensor and biotin master mix was prepared by diluting the PPi sensor (400× stock in DMSO) and biotin (100 mM in DMSO) in reaction buffer to 3× final assay concentrations (3× and 1.5 mM, respectively) and protected from light until use. Enzyme or PPi standard master mixes were prepared in reaction buffer to 3× the indicated final concentrations, with ATP added to a final concentration of 3 mM.

25 μL each of the acceptor solution and the enzyme or PPi standard solution were premixed on a 96-well solid black plate. Before the measurement, the PPi sensor & biotin solution was added.

The plate was then immediately inserted into the plate reader, and acquisition was started without delay. Fluorescence was monitored continuously for 30 min.

**Mammalian cell culture.** HEK 293T cells were obtained from ATCC (tested negative for mycoplasma) and cultured as monolayers in complete growth medium: Dulbecco’s Modified Eagle Medium (DMEM, Corning) containing 4.5 g/L glucose and supplemented with 10% Fetal Bovine Serum (FBS, VWR), 1% (v/v) GlutaMAX (Gibco), and 1% (v/v) Penicillin-Streptomycin (Corning, 5,000 units/mL of penicillin and 5,000 μg/mL streptomycin). Cells were cultured at 37 °C under 5% $CO_2$. In preparation for in-cell biotinylation assays, HEK 293T cells were seeded on 6-well or 24-well plates pretreated with 20 μg/mL human fibronectin (Millipore) for at least 10 min at 37 °C. Cells were grown for 20–24 h to a confluency of 50%.

**Mammalian cell transfection.** Transient transfection was carried out using PEI MAX (Polysciences #24765, dissolved at 1 mg/mL in Milli-Q water and adjusted to pH 7.0), with 1 μg DNA and 2.5 μL PEI MAX per 1 mL of culture. DNA and PEI MAX were pre-complexed in serum-free DMEM (note that Opti-MEM was avoided due to its high biotin concentration) by incubation for 20 min at room temperature before addition to the cells. Cells were incubated with the DNA–PEI complexes for 16–24 h prior to experimental assays.

**Lentiviral transduction of mammalian cells.** To generate lentivirus, HEK 293T cells were cultured in 6-well plates and transfected at 80–90% confluency with 1.5 μg pCDH lentiviral transfer vector, 1.0 μg psPAX2, and 0.5 μg pMD2.G using 6 μL PEI MAX precomplexed in 100 μL Opti-MEM. Cells were incubated with the DNA–PEI complexes for 16–20 h, after which the medium was replaced with fresh complete growth medium. At 48 and 72 h post-transfection, viral supernatants were collected, pooled, and centrifuged for 5 min at 300 g to remove debris. For transduction, HEK 293T cells were seeded at 40% confluency and incubated with viral supernatant diluted 1:1 with fresh complete medium supplemented with 8 μg/mL polybrene. After 16–20 h, the medium was replaced with fresh complete growth medium, and cells were incubated for an additional 24 h before experimental assays.

**Characterization of TurboID variants by streptavidin blotting, flow cytometry, and microscopy.** HEK 293T cells expressing the indicated enzyme were incubated in complete growth medium supplemented with 250 μM biotin (from a 250 mM stock in DMSO) for the indicated time (0-18 h) for the biotin labeling. Proteome labeling was then characterized by streptavidin blotting, flow cytometry, immunofluorescence staining, or mass spectrometry.

Streptavidin blotting (“fingerprint” analysis) was used to evaluate biotinylation patterns. Cells were lysed in RIPA buffer (Millipore Sigma, #20-188) supplemented with Halt protease inhibitor cocktail (Thermo Scientific, #78438). Following sonication and centrifugation, supernatants were mixed with Laemmli sample buffer for SDS-PAGE and western blotting. Western blot membranes were incubated overnight at 4°C with primary antibodies in 5% milk/TBS-T, followed by three washes with TBS-T. Membranes were then incubated for 1 h at room temperature with secondary antibodies in 5% BSA/TBS-T, followed by three washes with TBS-T. Blots were imaged using a LI-COR Odyssey CLx system.

Flow cytometry was used to quantify the expression levels and labeling intensities of the biotinylation enzymes. The biotinylated cells were lifted by trypsinization and transferred to a 96-well V-bottom plate for staining. Cells were centrifuged at 1,000 g for 2 min and resuspended in 4% paraformaldehyde/PBS (200 μL/well) for fixation. After 15 min incubation at room temperature, the cells were centrifuged, washed once with PBS, and resuspended in 0.5% Triton-

X/0.1% BSA (added to prevent cell loss)/PBS for permeabilization. After 5 min incubation, the cells were centrifuged and resuspended in 1% BSA/PBS-T (0.1% Tween-20 in PBS) for blocking. After 30 min incubation, the cells were centrifuged and incubated with fluorophore-conjugated antibodies in 1% BSA/PBS-T (50 μL/well) for staining. After 60 min incubation, the cells were centrifuged, washed three times with 0.1% BSA/PBS-T, and resuspended in the washing buffer (50 μL/well) for flow cytometry. Flow cytometry was performed using a ZE5 Cell Analyzer (Bio-Rad).

Immunofluorescence was used to image the localization of both the biotinylating enzymes and their labeled substrates. After biotin treatment, cells in 35-mm glass bottom dishes (CellVis; 14 mm well, #1.5 cover glass) were washed three times in PBS and incubated in 4% paraformaldehyde/PBS (1 mL/dish) for fixation. After 20 min incubation at room temperature, the cells were washed three times in PBS and incubated in 0.5% Triton-X/PBS (1 mL/dish) for permeabilization. After 5 min incubation, the cells were incubated in 1% BSA/PBS-T (1 mL/dish) for blocking. After 30 min incubation, the cells were incubated with primary antibodies in 1% BSA/PBS-T (100 μL/dish). After 60 min incubation, the cells were washed three times in PBS-T and incubated with secondary antibodies in 1% BSA/PBS-T (100 μL/dish). After 60 min incubation, the cells were washed three times in PBS-T and incubated with 0.5 μg/mL DAPI/PBS for 5 min before confocal microscopy. Confocal microscopy was performed on a Zeiss AxioObserver inverted confocal microscope with a 63× oil-immersion objective. All images were collected using SlideBook (Intelligent Imaging Innovations) and processed using FIJI/ImageJ.

Mass spectrometry was used to determine the identity and quantity of the individual proteins labeled and was performed as described in “Turbo2 proteomics”.

**Biotin affinity determination.** Biotin affinity was determined using the pyrophosphate (PPi) assay described above in the section “Continuous pyrophosphate (PPi) detection assay for evaluating enzyme turnover” with modification. Biotin master mixes were prepared by serial dilution of biotin (100 mM in DMSO) in reaction buffer (25 mM HEPES, 100 mM NaCl, and 2 mM $MgCl_2$) to 3× final assay concentrations. The PPi sensor and acceptor master mix was prepared by mixing PPi sensor and ethanolamine hydrochloride in the reaction buffer (3× and 1 M, respectively) and protected from light until use. Enzyme master mixes were prepared by mixing the biotinylation enzyme and ATP in reaction buffer to 3× final concentrations (9 μM and 3 mM, respectively). The PPi sensor & acceptor solution and the biotin solution were premixed on a 96-well solid black plate, and the enzyme solution was added right before the measurement.

**Differential scanning fluorimetry (DSF).** BirA variants were diluted in DSF buffer (1× PBS, pH 7.5, 5 mM $MgCl_2$) to a final concentration of 5 μM and incubated with 200 μM Biotinol-AMP. SYPRO Orange (5×; 1:1000, Invitrogen S6650) was included in all reactions. Reactions (10 μl each) were dispensed in two replicates into a white 384-well microtiter plate (Axygen PCR-284-LC480WNFBC, Lot 09819000). Fluorescence was monitored on a Bio-Rad CFX96 qPCR system using the FRET channel, with measurements recorded every 30 s at 0.5 °C intervals from 12.5 °C to 95 °C. Fluorescence data were normalized to the maximum signal, plotted as normalized fluorescence versus temperature, and fitted with a sigmoidal dose–response (variable slope) equation in GraphPad Prism. Melting temperatures ($T_m$) were defined as the inflection point, corresponding to the temperature at which the signal reached 50% between the curve’s bottom and top plateaus.

**Sample preparation for ERM proteomics.** Stable cell lines expressing ERM- or NES-targeted biotinylation enzymes were generated using lentiviral transduction as described in the section “Viral transduction of mammalian cells”. The cell lines were incubated with 250 μM biotin for the indicated time (1.5-10 min). The biotinylation reaction was stopped by rinsing cells with ice-cold PBS. The cells were thoroughly washed five additional times with ice-cold PBS on ice, and the cells were lysed by sonication in RIPA buffer (50 mM Tris-HCl, pH 7.4, 150 mM NaCl, 0.25% sodium deoxycholate, 1% NP-40, 1 mM EDTA) supplemented with 1× protease inhibitor cocktail (PIC) and 1 mM PMSF, followed by incubation on ice for 10 min. Lysates were clarified by centrifugation at 20,000 × *g* for 10 min at 4 °C. Protein concentrations were determined using the Pierce BCA Protein Assay Kit (Thermo Fisher Scientific) and normalized to 2 mg/mL.

For enrichment of biotinylated proteins, 55 μL streptavidin-coated magnetic beads (Pierce) were washed twice with RIPA buffer and incubated with 1 mg of total protein lysate for 24 h at 4 °C with end-over-end rotation. Beads were washed sequentially with RIPA buffer (2×), 1 M KCl (1×), 0.1 M $Na_2CO_3$ (1×), 2 M urea in 10 mM Tris-HCl (pH 8.0) (1×), and RIPA buffer (2×). The beads were then resuspended in 1 mL fresh RIPA buffer, transferred to a new microcentrifuge tube, washed twice with 1 mL of 50 mM Tris-HCl (pH 8.0), and resuspended in 500 μL of 50 mM Tris-HCl (pH 8.0) containing 2 M urea.

Proteins were reduced with 4 mM dithiothreitol (DTT) at 25 °C for 20 min and alkylated with 10 mM iodoacetamide (IAA) at 25 °C for 20 min in the dark with shaking (800–1,000 rpm). Beads were subsequently washed three times with 25 mM ammonium bicarbonate to remove residual urea and resuspended in 200 μL of 25 mM ammonium bicarbonate containing trypsin/LysC (10 ng/μL final concentration; Promega). On-bead digestion was performed overnight at 37 °C with shaking (800–1,000 rpm). Following digestion, the peptide-containing supernatant was collected, and the beads were washed once with 100 μL of 25 mM ammonium bicarbonate. The wash was combined with the original digest, acidified to a final concentration of 1% formic acid to quench proteolysis, and desalted using BioPureSPN Mini Proto C18 spin columns (Higgins Analytical) according to the manufacturer's instructions. The samples were evaporated to dryness (Eppendorf Vacufuge plus) and subsequently subjected to LC-MS/MS analysis (see Supplementary Methods).

**Sample preparation for biotinylated peptide mapping.** For TurboID vs BioID vs biotin-AMP experiment, HEK293T cells transiently expressing NES-TurboID/BioID were cultured in T175 flasks: BioID-expressing cells were incubated with 50 μM biotin for 18 h; TurboID-expressing cells were incubated with 200 μM biotin for 5 min. For TurboID vs Turbo2 experiment, HEK 293T cells stably expressing NES-TurboID/Turbo2 were cultured in T75 flasks: TurboID- and Turbo2-expressing cells were incubated with 250 μM biotin for 3 min and 10 min, respectively. Cells were then washed three times with cold DPBS, collected, flash-frozen in 15-mL tubes, and stored at −80 °C until processing. Three biological replicates were prepared for each condition (n = 3). For in vitro labeling, 1.5 mL of untransfected HEK293T cell lysate (2 mg/mL) was incubated with 350 μM biotin-AMP for 1 h (n = 3). Labeling was quenched by addition of 7 mL cold acetone, followed by overnight precipitation. The acetone was subsequently removed and replaced with 7 mL fresh cold acetone.

For TurboID- and BioID-labeled samples, cell pellets were lysed in 750 μL of 2% SDS in 1× TBS supplemented with protease inhibitor cocktail and sonicated using a Bioruptor. Lysates were precipitated with 4 mL cold acetone at −20 °C for 2 h and centrifuged at 13,000 × g for 10 min at 4 °C. Protein pellets were washed with 4.5 mL of 90% cold acetone/10% 1× TBS at −20 °C for at least 2 h and recovered by centrifugation at 13,000 × g for 10 min at 4 °C.

Protein pellets were air-dried briefly and resuspended in 500 μL of 8 M urea in 50 mM ammonium bicarbonate (ABC), with sonication as needed to facilitate solubilization. Protein concentrations were determined by BCA assay, and 2 mg of protein from each sample was adjusted to 500 μL with 8 M urea in 50 mM ABC. Proteins were reduced with 5 μL of 1 M DTT for 1 h at 37 °C and alkylated with 55 μL of 400 mM iodoacetamide for 1 h at 37 °C in the dark. Samples were diluted with 3.5 mL of 50 mM ABC, supplemented with 4 μL of 1 M $CaCl_2$, and digested with trypsin at a 1:50 trypsin-to-protein ratio (w/w) for approximately 12 h at 37 °C.

Digested samples were centrifuged at 10,000 × g for 10 min, and the clarified peptide solutions were incubated with 100 μL of streptavidin beads, pre-washed with 2 M urea in 50 mM ABC, for 1 h at 25 °C with rotation. The beads were washed twice with 2 M urea in 50 mM ABC and twice with LC-MS-grade water. Biotinylated peptides were eluted three times with 150 μL of 80% acetonitrile, 19.7% LC-MS-grade water, 0.2% TFA, and 0.1% formic acid by incubation at 60 °C for 5 min. The pooled eluates were centrifuged at approximately 21,000 × g for 5 min to remove residual beads and dried using a SpeedVac vacuum concentrator. Dried peptides were reconstituted in 30 μL of 0.1% TFA and desalted using C18 ZipTips according to the manufacturer’s instructions. The desalted peptides were dried by SpeedVac and subsequently subjected to LC-MS/MS analysis (see Supplementary Methods).

**Construction of ERM true positive protein list.** A protein was included in the TP list if it satisfied the UniProt annotation requirement and was independently supported by at least two of three orthogonal proteomic evidence sources (Votes A–C), or if it appeared in a manually curated list derived from prior literature.

- *UniProt annotation* (required). Proteins were required to carry explicit GO Cellular Component annotation GO:0005789 (endoplasmic reticulum membrane, including all child terms) in the UniProt-Swiss-Prot database (downloaded June 2026; reviewed human proteins).

- *Vote A: Fractionation-MS ER detection*. Proteins were assigned an ER localization from the Dynamic Organellar Maps of Itzhak et al. using Supplementary File 1, Tab 3. A protein was counted as a Vote A hit if its Compartment Prediction (column H) was "ER" or "ER_high_curvature" and its Prediction Confidence (column I) was "High" or "Very High".

- *Vote B: OpenCell ER classification*. Localization annotations from the OpenCell split-mNG HEK293T endogenous-tagging dataset(*53*, *54*) were used (opencell.czbiohub.org; file "Protein localization annotations"). A protein was counted as a Vote B hit if its grade-3 annotation field (annotations_grade_3, the highest-confidence tier) contained “ER”.

- *Vote C: SubCellBarCode.* Proteins were classified using the SubCellBarCode dataset(*53*). A protein was counted as a Vote C hit if it met "Neighborhood Class" = "Secretory" AND Compartment Class = S2 (ER, Peroxisome) or S3 (ER, Mito.Ribosome) in at least one of the profiled cell lines (Tabs 2–10).

The ERM True-Positive final list required: Uniprot annotation AND ≥2 of [Votes A, B, C]. A manually curated original TP list (90 proteins from prior literature(*55*)) was unioned to the above ERM TP list to generate the final 277 ERM TP list used in this study.

**Generation of ERM proteomic lists.** We classified the detected proteins into three groups:

1. ERM proteins (true positive list of 277 well-established ERM proteins).

2. Non-secretory proteins (false positive list of 6,465 human proteins that are not predicted to be secretory by Phobius(*56*), the Human Protein Atlas(*57*) (protein localized to endoplasmic reticulum, Golgi apparatus, plasma membrane, vesicles, nuclear membrane, cell junctions; or predicted membrane proteins and predicted secreted proteins), the Plasma Proteome Database (2021 build)(*58*), literature, or are not annotated with the following Gene Ontology terms(*59*, *60*): GO:0005783, GO:0005789, GO:0007029, GO:0030867, GO:0048237, GO:0061163, GO:0016320, GO:0030868, GO:0006983, GO:0000139, GO:0051645, GO:0031985, GO:0005796, GO:0005795, GO:0005794, GO:0007030, GO:0090168, GO:0005886, GO:0007009, GO:1903561, GO:0070062, GO:0005576, GO:0031012, GO:0005615, GO:0005769, GO:0035646, GO:0005765, GO:0090341, GO:0090340, GO:0005635, GO:0007084, GO:0007077, GO:0006998, GO:0051081, GO:0005641, GO:0031965, GO:0005637, GO:0071765, GO:0048471, GO:1905719, GO:0031982, GO:0006906, GO:0048278, GO:0032587, GO:0016021, GO:0005887, GO:0005768, GO:0071816, GO:0031526, GO:0005913, GO:0072546, GO:1990440, GO:0030968, GO:1902236, GO:1990441, GO:0034976, GO:0005788, GO:0005790, GO:1902237, GO:0070059, GO:0005786, GO:0005793, GO:0044322, GO:0098554, GO:0005791, GO:1902010, GO:0043001, GO:0005802, GO:0006888, GO:0006890, GO:0005801, GO:0012510, GO:0006892, GO:0042147, GO:0034499, GO:0032588, GO:0006895, GO:0030140, GO:0051684, GO:0000042, GO:0032580, GO:0030173, GO:0006891, GO:0030198, GO:0031668, GO:0010715, GO:0035426, GO:1903053, GO:1903551, GO:0005578, GO:1903055, GO:0001560, GO:0022617, GO:0006887, GO:0012505)

3. All other proteins with secretory annotation.

To generate ROC curves, the proteins were first ranked in descending order according to ERM/NES enrichment ratio. Common non-human contaminants were removed. Proteins with fewer than two positive ERM replicates were excluded. We then calculated the true positive rate (TPR) and false positive rate (FPR) we would obtain if we retained only proteins above that enrichment ratio. We defined TPR as the fraction of class (1) proteins above the enrichment ratio in question, and FPR as the fraction of class (2) above the enrichment ratio in question. A receiver operating characteristic (ROC) curve was plotted accordingly for each comparison. Proteins were then filtered by adjusted p-value ($q < 0.05$). We selected the enrichment ratio that resulted in a fixed FPR = 0.05 within this significant set as our cutoff to produce the ERM/NES proteome.

#### Supplementary Materials and Methods

**Molecular dynamics simulations.** All-atom molecular dynamics simulations were performed in three stages: (1) system construction and parameterization, (2) energy minimization, equilibration, and production dynamics, and (3) trajectory post-processing and analysis.

*System Construction and Parameterization.* All simulations used the CHARMM36m additive protein force field(*61*), the CHARMM General Force Field (CGenFF)(*62–64*) for small-molecule ligands, and the CHARMM-modified TIP3P water model. Starting structures were obtained either from crystal structures or from computational modeling with (training-data cutoff 2025-06-30) and Boltz-2. Solvent molecules and ions were removed from the input structures. Missing residues and atoms were rebuilt with PDBFixer(*50*, *51*) when necessary. For each modeled system, one structure from each prediction method was selected for MD simulations after manual inspection.

Starting structures were prepared using the CHARMM-GUI server(*65–67*). Ligand topologies and parameters were generated with the CHARMM-GUI Ligand Reader & Modeler(*65*, *68*), which assigns CGenFF atom types and force field parameters. CGenFF penalty scores were extracted and inspected for all ligands, with a maximum penalty score of 26.0 across all systems. The ligand charge states were manually assigned as -1 for both biotin-AMP and biotinol-AMP, consistent with deprotonation of the phosphate group. Ligand topologies were checked and corrected on the server before system assembly.

The processed structures were then submitted to the CHARMM-GUI Solution Builder(*65*, *67*, *69*). Protein protonation states were assigned at pH 7.4 and manually inspected with pKa estimates obtained from PROPKA 3(*70*, *71*). Each system was placed in a rectangular simulation box with a minimum edge distance of 1.0 nm. The box was solvated, neutralized with counterions, and supplemented with NaCl to a final concentration of 0.15 M using Monte Carlo ion placement. Systems containing ethanolamine were prepared using the CHARMM-GUI Multicomponent Assembler(*65*, *72*). A cubic simulation box with a side length of 10 nm was used. Ethanolamine was modeled in its protonated form, corresponding to the predominant species at physiological pH, and was included as an ionic component at final concentrations of 0.5 M or 1.5 M. The generated GROMACS system files were used for subsequent simulations without further modification.

*Energy Minimization, Equilibration, and Production Dynamics.*All MD stages were performed on the Stanford Sherlock HPC, with GROMACS 2025.2(*73–75*) (CUDA build, thread MPI enabled) as the simulation engine. Simulations were carried out under periodic boundary conditions (PBCs) in all three dimensions. Unless otherwise specified, nonbonded interactions were treated using the Verlet cutoff scheme with a real-space cutoff of 1.2 nm for both Coulomb and van der Waals interactions. Long-range electrostatics were computed using particle-mesh Ewald (PME), and van der Waals interactions were smoothly force-switched from 1.0 to 1.2 nm. These settings follow standard GROMACS treatment of long-range electrostatics and nonbonded cutoff handling in CHARMM36m force field.

Each system was first subjected to steepest-descent energy minimization for up to 50,000 steps, with convergence defined by a maximum force tolerance of 1000 kJ $mol^{-1}$ $nm^{-1}$. During minimization, positional restraints were applied to the solute, with backbone and side-chain force constants of 400 and 40 kJ $mol^{-1}$ $nm^{-2}$, respectively. Hydrogen-containing bonds were constrained using the LINCS algorithm(*76*).

After minimization, systems were equilibrated in three stages. First, a restrained NVT equilibration was performed for 100 ps using a 1 fs timestep. Initial velocities were generated from a Maxwell distribution at 310.15 K. Temperature coupling was applied separately to solute and solvent groups using the V-rescale thermostat(*77*) with a coupling time constant of 1.0 ps. Second, restrained NPT equilibration was performed for 1 ns using a 2 fs timestep. Pressure was maintained at 1 bar using isotropic C-rescale pressure coupling(*78*), with a coupling time constant of 5.0 ps and compressibility of $4.5 \times 10^{-5}$ $bar^{-1}$. Third, a further 500 ps of unrestrained NPT equilibration was performed using the same thermostat, barostat, cutoff, and constraint settings.

Production simulations were initiated from the final unrestrained NPT equilibration checkpoint. Hydrogen mass repartitioning (HMR)(*79*) was used with a mass repartitioning factor of 3, allowing a 4 fs integration timestep. Each production run was propagated for 500,000,000 steps, corresponding to 2 μs of simulation time. Coordinates, energies, and log files were written every 10 ps. Center-of-mass motion was removed every 100 steps using separate solute and solvent center-of-mass groups. We ran 3 replicates for each of Protenix-v1 and Boltz-2 modeled structure, and a total of 6 independent replicates per system.

*Trajectory Post-processing and Analysis.* Production trajectories were post-processed in GROMACS prior to structural analysis and visualization. Trajectories were wrapped with PBC treatment and centered on the BirA-variant chain, which preserved the relative arrangement of the multimeric protein-ligand complex and prevented apparent fragmentation across periodic boundaries. The centered solute trajectory was then aligned to chain A by least-squares rigid-body fitting to remove global rotational and translational motion. All downstream analyses were performed on the post-processed solute trajectories using the Python packages MDTraj(*80*) and MDAnalysis(*81, 82*).

**HDX-MS analysis of BirA, TurboID, and BioID.** *Sample preparation.* Apo BirA, Apo BioID and Apo TurboID stocks were prepared at 10 μM in undeuterated buffer containing 50 mM Tris-HCl, 150 mM NaCl and 1 mM DTT, pH 7.5. Ligand-bound stocks were prepared at 10 μM protein (undeuterated) and incubated with biotinol-5′-AMP for 30 min at room temperature.

*Hydrogen–deuterium exchange.* Deuterated labeling buffer was prepared by lyophilizing protein buffer containing 50 mM Tris-HCl and 150 mM NaCl, followed by resuspension in an equivalent volume of $D_2O$ and addition of 1 mM DTT. The apparent pH was 7.1, corresponding to an estimated pD of 7.5. Continuous labeling was initiated by diluting 5 μl of each 10 μM apo or ligand-bound protein sample into 45 μl of deuterated buffer. The final HDX reactions contained 1 μM protein and 4 μM ligand for BirA and TurboID and 52.6 μM ligand for BioID. Based on dissociation constants of 12 nM for BirA, 14 nM for TurboID, and 210 nM for BioID, the calculated ligand-bound populations were 99.60%, 99.54%, and 99.59%, respectively. Exchange was performed for 10 s, 100 s, 1,000 s, 10,000 s, 6 h and 18 h. Undeuterated samples served as 0s controls. Reactions were quenched by mixing 50 μl of partially exchanged sample with 50 μl of ice-cold quench buffer containing 3.6 M GdmCl, 0.5 M TCEP and 0.2 M glycine, pH 2.4. Samples were then flash-frozen in liquid nitrogen and stored at −80 °C until analysis.

*Protease digestion and liquid chromatography-mass spectrometry.* Proteolysis and LC-MS analysis were performed using the previously described HDX–MS platform(*83*), with the modifications noted below. Frozen samples were thawed immediately before analysis and introduced into a temperature-controlled valve system coupled to a Thermo UltiMate 3000 liquid chromatograph. Conditions and labeling time points were analyzed in randomized order. The valve chamber, trap column and analytical column were maintained at 2 °C, whereas the protease chamber was maintained at 4 °C. Samples were digested online using two immobilized acid-protease columns connected in series and operated at 200 μl $min^{-1}$ with 0.1% formic acid as Buffer A. The resulting peptides were trapped and desalted for 4 min on a hand-packed POROS R2 reversed-phase column (1 mm inner diameter × 2 cm), followed by separation on a BioBasic-8 C8 analytical column (5-μm particles, 0.5 mm inner diameter × 50 mm). Peptides were eluted at 40 μl $min^{-1}$ using a 14-min gradient from 5% to 40% Buffer B, followed by an increase to 90% Buffer B over 30 s. Buffer B consisted of acetonitrile containing 0.1% formic acid. Between injections, the protease columns were washed with two 100-μl injections of 1.6 M guanidinium chloride containing 0.1% formic acid. Peptides were introduced directly into a Q Exactive Orbitrap mass spectrometer operated in positive-ion mode at a resolution of 70,000, with an automatic gain-control target of $3x10^6$, a maximum injection time of 50 ms and a scan range of 300–1,500 *m/z*. Undeuterated samples were analyzed by data-dependent tandem mass spectrometry for peptide identification. MS1 settings were identical to those used for deuterated samples. MS2 spectra were acquired at a resolution of 17,500 with an automatic gain-control target of $2x10^5$, a maximum injection time of 100 ms, a loop count of 10, a 2.0-*m/z* isolation window, a normalized collision energy of 28 and a dynamic-exclusion period of 15 s. Singly charged ions and ions with charge states of seven or higher were excluded. LC and MS acquisition methods were controlled using Xcalibur 4.1.

*Peptide identification***.** Peptides were assigned from undeuterated tandem mass spectra using Byonic with nonspecific cleavage. Precursor and fragment mass tolerances were set to 6 and 10 ppm, respectively. Identified peptide sequences, charge states and retention times were exported and imported into HDExaminer 3.

*HDX data analysis.* Isotopic envelopes were analyzed in HDExaminer 3 at each labeling time. Deuterium uptake was calculated as the centroid mass difference between deuterated peptides and their corresponding undeuterated controls. All envelopes were manually reviewed for spectral quality, retention-time consistency and interference from overlapping signals. No bimodal isotope distributions were observed. Direct comparisons between BirA , BioID and TurboID were limited to peptides with matched sequence boundaries and charge states. Differential uptake was calculated at each time point by subtracting the reference-state uptake from that of the comparison state. Apo and ligand-bound samples were compared within each enzyme, whereas cross-enzyme analyses used only sequence-matched peptides. Results were displayed as Woods plots and time-dependent deuterium-uptake profiles. Biological replicates (n=2) were obtained for all BirA and TurboID conditions, whereas BioID measurements were performed as technical replicates (n=2 ). Across all replicated BirA, BioID and TurboID peptide measurements, the mean standard deviation was 0.13 Da. An absolute differential-uptake cutoff of 0.5 Da, approximately 3.8 times the mean standard deviation, was therefore used to define notable HDX differences.

**Turbo2 engineering.** Remodeling of TurboID’s protein substrate docking surface focused on three regions: the C-terminal domain (CTD), connecting helix, and beta hairpin.

*C-terminal domain (CTD).* Conformational biasing (CB)(*27*) was used to predict mutations to bias CTD conformations to “open” and “closed” states observed in the MD simulation. Input structures for CB were generated by using two representative conformations from MD as custom templates in ColabFold(*52*). The predicted mutations were cloned into the TurboID mammalian expression vector using mutagenizing primers for further screening.

*Connecting helix.* Yeast surface-directed evolution was used to evolve the connecting helix with better promiscuous activity. TurboID mutations in this region (E140K, Q141R, and A146Δ) and G142 were retained, and the rest of the residues (P143, A144, A145, I147) were randomly mutagenized by site-directed saturation mutagenesis. The mutagenized insert was reconstituted with the linearized vector (pCTCON2-Aga2p-HA-TurboID digested with NheI and ApaI) by electroporation into the yeast EBY100 strain cells.

For electroporation, the untransformed EBY100 cells were subcultured to OD 0.3 in 50 mL YPD and grown for 4 h. The cells at OD 1.5–2.0 were collected by centrifugation (1,500 g, 3 min), resuspended in 25 mL of 0.1 M lithium acetate supplemented with 250 mM DTT, and incubated for 12 min at 30 °C. The cells were then collected again by centrifugation, washed once in 25 mL of ice-cold Milli-Q water, and resuspended in 250 μL of ice-cold Milli-Q water. 250 μL of competent cells were mixed with 1 μg of the linearized vector and 4 μg of the mutagenized insert, incubated in a pre-chilled 2 mm cuvette (Bio-Rad) on ice for 5 min, and electrocuted using a Bio-Rad Gene Pulser XCell (square-wave protocol: 500 V, 15 ms pulse, 1 pulse, 2 mm cuvette).

Immediately after the pulse, 1 mL YPD was added to the cells, and the culture was transferred into a sterile culture tube. 1 mL additional YPD was used to rinse the cuvette. The cells were pooled and rescued for 1 h at 30 °C, after which the library was grown in 100 mL SDCAA medium for 2 days for growth selection.

For library labeling, 5 mL of saturated yeast culture was subcultured in 50 mL biotin-depleted SGCAA (2% galactose, 0.17% YNB–biotin, 0.5% ammonium sulfate, 0.5% casamino acids, and 0.125 μg/L biotin). After 24 h incubation at room temperature, the biotinylation was performed by resuspending the cells in PBS with 0.1% BSA (PBS-B) supplemented with 50 μM biotin, 1 mM ATP, and 5 mM $MgCl_2$ and incubating by rotation at 30 °C for 10 min. The cells were washed three times with PBS-B, incubated by rotation with anti-HA antibody at 4 °C for 1 h, washed another three times with PBS-B, and incubated by rotation with streptavidin–phycoerythrin and anti-rabbit–AF647 at 4 °C for 1 h. After final three washes, the labeled cells were resuspended in PBS-B for sorting.

The sorting was performed using Sony SH800 sorter to collect the double-positive (AF647 and PE) population. Top 1% ($5 \text{ x } 10^5$) cells were collected and rescued in SDCAA. The labeling and sorting steps were repeated once more, with the difference in treating biotinylated yeast cells with 2 mM TCEP at 37 °C for 30 min to cleave off the Aga2p construct to remove self-biotinylation signals. After the rescue from the second sort, the yeast DNA was extracted using Zymoprep Yeast Plasmid Miniprep II kit, and the enriched library was obtained by PCR amplification. The enriched library sequence was identified by premium PCR sequencing (Plasmidsaurus). The top enriched sequences were cloned into the TurboID mammalian expression vector using mutagenizing primers for further screening.

*Beta hairpin.* RFdiffusion(*84*) was used for beta hairpin remodeling. The crystal structure of TurboID was used as an input with the following custom settings: contigs: ‘A1-188/xx/A204-320’ (where xx was set 8, 9, 10, 8-12, 15, 16, 17, 18, 19, or 20), num_designs: 32. 320 total designs were manually inspected based on their AlphaFold-predicted folding, and 74 total designs were selected for follow-up validation and screening. The mutants were cloned into the TurboID mammalian expression vector by overlap-extension PCR using mutagenizing primers for further screening.

**LC–MS/MS analysis for site mapping of TurboID and biotin-AMP labeling.** For TurboID- and biotin-AMP-labeled peptides, LC–MS/MS analysis was performed on an Orbitrap Astral mass spectrometer (Thermo Fisher Scientific) coupled to a Vanquish Neo UHPLC system (Thermo Fisher Scientific) and equipped with a NanoSpray Flex ion source (Thermo Fisher Scientific). Enriched peptides were separated on a tip-integrated capillary analytical column (75 μm i.d. × 40 cm) packed in-house with 1.7 μm BEH C18 particles with a pore size of 300 Å (Waters). The analytical column was maintained at 45 °C using a column heater. Peptides were separated at a flow rate of 300 nL/min using a 24-min linear gradient from 1% to 30% solvent B. Solvent A consisted of 0.1% formic acid in water, and solvent B consisted of acetonitrile containing 0.1% formic acid. The spray voltage was set to 2.3 kV and the ion transfer tube temperature to 290 °C.

Data were acquired in data-dependent acquisition (DDA) mode using a fixed cycle time of 0.6 s. Full MS scans were acquired in the Orbitrap analyzer over an m/z range of 300–1500 at a resolving power of 240,000 (at m/z 200), with a normalized AGC target of 500% and a maximum injection time of 3 ms. Precursors selected for MS/MS analysis were isolated using a 1.4-Th isolation window and fragmented by higher-energy collisional dissociation (HCD) with a normalized collision energy of 30%. MS/MS spectra were acquired using the Astral analyzer with a normalized AGC target of 30% (corresponding to an absolute AGC target of $3 \times 10^3$ charges) and a maximum injection time of 2.5 ms. Dynamic exclusion was applied for 10 s.

Raw LC–MS/MS data were processed using MaxQuant (version 2.6.7.0) with the Andromeda search engine against a custom protein sequence database comprising the reviewed canonical Homo sapiens proteome (UP000005640, 20,376 entries, UniProt (www.uniprot.org), 2022-03-03) supplemented with TurboID-NES and BioID-NES construct sequences (20,378 total entries). Searches were performed with Trypsin/P specificity. Carbamidomethylation of cysteine was specified as a fixed modification, whereas oxidation of methionine, protein N-terminal acetylation, and lysine biotinylation (+226.0775 Da) were specified as variable modifications. The minimum peptide length was set to 7 amino acids. False discovery rates (FDRs) at the peptide, protein, and modification-site levels were controlled at 1%. Label-free quantification was enabled in MaxQuant, whereas match-between-runs was disabled.

**LC–MS/MS analysis for Turbo2 characterization.** Prior to measurement, the peptide samples were resuspended in 0.1% formic acid in water, and 400 ng were loaded onto Evotips (Evotip Pure, Evosep) according to the manufacturer’s instructions. Peptides were separated on an Evosep Eno (Evosep) ultra-high-performance liquid chromatography system using either a 60 samples-per-day (SPD) method on an EV1109 Performance Column (60/100 SPD), heated to 40 °C or a 30 SPD method using an EV1137 Performance Column (30 SPD), heated to 40 °C. Eluted peptides were analyzed on a timsTOF HT mass spectrometer (Bruker Daltonics) using either a Data-Independent Acquisition with Parallel Accumulation-Serial Fragmentation (dia-PASEF) or a Data-Dependent Acquisition with Parallel Accumulation-Serial Fragmentation (dda-PASEF) method. All methods were optimized to yield on average >6 data points per peak for accurate relative quantification.

Proximity labeling samples after on-bead digest were analyzed with a 60 SPD chromatography method and a dia-PASEF acquisition method. Ramp and accumulation times of the dual trapped ion mobility spectrometry (TIMS) analyzer were set to 75 ms, scanning an ion mobility range of 0.7-1.3 $1/K_0$ ($V·s/cm^2$). Each acquisition cycle consisted of one survey MS1 scan, followed by 8 MS2 ramps with 38 equally sized 25 Da isolation windows spanning 228.4-1178.4 m/z, resulting in a total cycle time of 0.73 seconds. Collision energy was ramped linearly as a function of ion mobility from 20 eV at 0.6 $1/K_0$ ($V·s/cm^2$) to 59 eV at 1.6 $1/K_0$ ($V·s/cm^2$). Focus Pre TOF transfer time was set to 60 μs, pre pulse storage time was set to 12 μs.

Enriched biotinylated peptides were analyzed with a 30 SPD chromatography method and a dda-PASEF acquisition method. The m/z scan range was set to 100-1700, TIMS ramp and accumulation times were set to 100 ms across an ion mobility range of $1/K_0$ = 0.70–1.50 $V·s/cm^2$. Each acquisition cycle consisted of one MS1 scan followed by 10 PASEF ramps, resulting in a total cycle time of 1.17 s. Precursors were fragmented from a polygon filter using an intensity threshold of 1200 counts and a target intensity of 14,500 counts, with precursors below target intensity subjected to repeated sampling. Highly mobile singly charged species were excluded from the polygon. Precursors were actively excluded after fragmentation and released after 0.40 min. The isolation window was set to 2.00 Th for precursors below 700 m/z and widened to 3.00 Th above 800 m/z, with isolation centered on the average isotope. Collision energy was ramped linearly as a function of ion mobility from 20 eV at $1/K_0$ = 0.60 $V·s/cm^2$ to 59 eV at $1/K_0$ = 1.60 $V·s/cm^2$.

DIA measurements were analyzed in Spectronaut 21 (Biognosys) using the directDIA+ workflow, searching against the human UniProt reference proteome (UP000005640, reviewed only, 20,406 entries, downloaded 20 December 2024) combined with a 250-protein common contaminant library from MaxQuant. Trypsin/P and LysC were set as digestion enzymes with specific cleavage and up to two missed cleavages, considering peptides of 5–52 amino acids. Carbamidomethylation of cysteine was set as a fixed modification and protein N-terminal acetylation and methionine oxidation as variable modifications, with a maximum of five variable modifications per peptide. For the search comparing different proximity labeling methods and ERM vs. NES enrichment, cross-run normalization was disabled so that protein quantities reflect uncorrected MS2 peak areas. Cross-run normalization was enabled for the search comparing the input samples of TurboID, B1.20 and B2.14 used for enrichment of biotinylated peptides.

DDA measurements were analyzed in SpectroMine v. 6.0 searching against the same human UniProt reference proteome and the 250-protein common contaminant file. Biotinylation of lysine was included as a variable modification and the post translational modification (PTM) Localization Filter was activated. Median normalization was switched on.

### Supplementary Text

#### Supplementary Text 1: Ligand complexes of BirA and TurboID

We determined crystal structures of BirA and TurboID in complex with different ligands (biotin, biotinol-AMP, biotin-AMP, and biotin + $Mg^{2+}$ATP) representing different stages of the catalytic cycle.

*Biotin complexes* (**Fig. S14A**). In the complex of BirA with biotin (1HXD), two slightly different loosely interacting dimers (consisting of protomers A, B) are observed(*85*) that resemble the dimeric biotinol-AMP BirA complexes (2EWN). The biotin carboxylate interacts with K183 (2.6 Å) and the amide of R118 (2.7 Å/3.0 Å for the A/B molecules) (**Fig. S14B** left). In the B-molecule, one amino group of R118 interacts with the carbonyl of I187, while the other interacts with a carboxylate oxygen of D176 (2.6 Å) (**Fig. S14B** middle). In TurboID (29XE), the biotin carboxylate also interacts with K183 (2.6 Å) as well as the amide of S118 (2.8 Å). The S118 side chain forms a hydrogen bond with R121 (2.8 Å) which forms a salt bridge with E313 (2.8 Å) (**Fig. S14B** right). Notably, in the biotin complexes of both BirA and TurboID, W223 is flipped into the adenine binding cavity in the protein matrix, pointing towards W123 (**Fig. S14C**). The flipped in conformation prevents closure of the adenine binding loop (ABL) as W123 would clash with V219 and Q221. As discussed below, upon ATP binding the adenine ring displaces W223, and the ABL becomes ordered, shielding the nucleotide base.

*TurboID complex with biotin +* $Mg^{2+}$*ATP* (**Fig. S14D**). This structure is particularly interesting to capture the snapshots from the actual catalytic reaction of biotin-AMP synthesis. We determined three biotin-$Mg^{2+}$ATP complex structures in two different space groups. One space group contains two molecules in the asymmetric unit ($P2_1$, resolution 2.0 Å, PDB code 30HH); the other one contains only one ($P4_3$, 2.2 Å, PDB code 30GS). In all cases, structural interpretation is challenged by partial $Mg^{2+}$ATP occupancy. While the phosphorus atoms can be clearly positioned, uncertainties exist with respect to the phosphate oxygen atoms, the $Mg^{2+}$ ion, and its coordination (by phosphate oxygens, D176 and N175, we did not place any coordinating water molecules). The adenine base, ribose, and alpha-phosphate bind similarly as in the biotin-AMP (29XF) or biotinol-AMP (29XD) complexes. The chain of the three phosphates is heavily curved (angle α,β,γ-phosphate ~90°), with the γ-phosphate pointing towards the protein at P174 (**Fig. S14E**). The phosphate chain seems shielded by the R121-E313 salt bridge (both residues have somewhat weak density). K172 interacts with the γ-phosphate, K183 seems to interact with the bridging oxygen (α-phosphate/ribose) as well as the α and β-phosphate oxygens) (**Fig. S14E**). The side chain of S118 has no density in most protomers; it could either interact with an oxygen of the α-phosphate or the amino group of N175; in one protomer (A-molecule of 30HH) it interacts with an α-phosphate oxygen. We placed a $Mg^{2+}$-ion in the density between the phosphate oxygens, the D176 carboxylate oxygens and the N175 carbonyl (**Fig. S14E**). The coordination by the latter two residues is afforded by flip of the N175 side chain into the active site from its outwards-pointing orientation observed in the biotin (29XE), biotin-AMP (29XF) and biotinol-AMP (29XD) complexes. This flip is accompanied by a change of the backbone orientation (from a prohibited region in the Ramachandran plot to an allowed one), with the N175 backbone carbonyl interacting with the I187 amide (**Fig. S14F**). One of the carboxylate oxygens of biotin interacts with the backbone amide of S118 (distance ~2.7 Å) and is positioned for an inline attack on the α-phosphate (distance ~3.1-3.8 Å, depending on the protomer, **Fig. S14G**), the other carboxylate oxygen interacts with K183 (distance ~2.5-3.0 Å, depending on the protomer).

Interestingly, this ATP binding mode differs markedly from the one observed in the high-resolution structure of *P. horikoshii* biotin ligase complexed with ATP and biotin (2DTO) (**Fig. S14H** right). The phosphate chain is also curved; however, it points towards the solvent. The γ-phosphate interacts with R233 (corresponding structurally to S315 in TurboID) and S231 (corresponding structurally to E313 in TurboID) (**Fig. S14H** left). The two β-phosphate oxygens interact with D104 (OD2) and N103 (ND2), which take up a similar orientation as the corresponding D176 and N175 in the ATP complex of TurboID (**Fig. S14I**). There is no density for $Mg^{2+}$ and for steric reasons, it could only bind in a way that would not involve any protein coordination. R48 (corresponding to S118 in TurboID) interacts with backbone carbonyl oxygens of residues 228 and 230 shielding the phosphates. In TurboID and *E.coli* BirA this “shield” seems provided by the R121-E313 salt bridge. The biotin carboxylate does not point towards the α-phosphate and interacts with K111 (corresponding to K183 in TurboID) and the amino group of N103 (corresponding to N175) (**Fig. S14I**). Based on their structure, Bagautdinov et al.[6] speculated that *P. horikoshii* BirA may not need $Mg^{2+}$. This, as well as the interaction of the highly conserved active site Asp with both the biotin carboxylate and the β-phosphate oxygen is very unexpected. While our partially-occupied ATP structure has a lot of uncertainties, it would make much more sense biochemically.

*Biotinol-AMP and biotin-AMP complexes.* The structural comparison of the biotinol-AMP complexes of BirA and TurboID is complicated by the fact that the tight dimerization of biotinol-AMP bound BirA induces a number of structural changes, including a rotation of the catalytic domains by 12°, changing interdomain-interactions involving, for example, the beta strand leading up to the beta hairpin (194-197), the adjacent connection helix (α6), and their loops, and thus conformations of the two protomers themselves. Therefore, to disentangle the respective effects of dimerization and biotinol-AMP on the BirA structure, it would be ideal to compare monomeric structures. However, a comparison between TurboID and monomeric BirA-G142A (4WF2) is complicated by the fact that the G142A mutation strongly alters the conformation of the region around it (residues 143-148; **Fig. S4B**), which affects the conformation of the connecting helix (α6) and of the beta hairpin as well as residues close to the bound ligand; using BioID for comparison is problematic as the R118G substitution affects a highly conserved residue in the active site which is also changed in TurboID. Since the D197A variant was reported(*86*) to be monomeric with similar kinetic parameters for BirA-catalyzed biotin transfer to BCCP, we determined its crystal structure to serve as a proxy for monomeric biotinol-AMP BirA. The comparison of several monomeric single mutant BirA variants allows us to correlate structural features and kinetic observations. For example, both G142A and BioID(*17*) have strongly reduced biotinol-AMP affinities, suggesting the disordered ABL as the underlying reason and not the missing R118-D176 bridge in BioID since the salt bridge is intact in the G142A biotinol-AMP complex (4WF2).

*BirA + biotinol-AMP complex*: In the dimeric BirA structure (2EWN), the adenine binding loop is closed (**Fig. S15A**). In the A-molecule, the phosphate oxygen interacts with the amide of R118 (2.6 Å) and an amino group of R121 (3.0 Å) (**Fig. S15C** top)**.** The other phosphate oxygen interacts with a water molecule (2.8 Å) and possibly with one carboxylate oxygen of D176 (3.4 Å) which interacts with K172 (3.1 Å and possibly K183 (2.8 Å)). The other carboxylate oxygen interacts with the amide group of I187 (2.6 Å). Both carboxylate oxygen atoms of D176 interact with the NH2 amino group of R118, the NH1 amino group forms a hydrogen bond with the carbonyl of I187 (2.7 Å) and a water molecule (2.9 Å). R121 forms a bidentate salt bridge with E313, shielding the phosphate (**Fig. S15C** bottom). Undesired dissociation and/or hydrolysis of biotin-AMP is reduced by two shielding salt bridge “clasps” (R118-D176, R121-E313) (**Fig. S15B**) as well as the closed ABL.

*$BirA^{D197A}$ + biotinol-AMP complex:* The complex crystallized in two different crystal forms: one contains two monomeric molecules in the asymmetric unit ($P2_1$, resolution 2.0 Å, PDB code (30SM); the other one contains only one ($P4_3$, 2.2 Å, PDB code 30SL). The beta hairpin, containing the D197A mutation, is ordered in all three protomers, and takes up slightly different conformations. In the three protomers the ABL is disordered and R118 takes up different orientations. In the $P2_1$ space group the A molecule shows similar interactions as dimeric BirA (**Fig. S15D**): R118 forms a bidentate salt bridge with D176, K183 and R121 interact with the phosphate oxygens, and R121 interacts with E313. By contrast, R118 points out of the active site in the B molecule (**Fig. S15E**) and the $P4_3$ protomer (**Fig. S15F**). This leaves the 118 backbone amide and R121 to interact with the phosphate oxygen like in BioID (see below).

*BioID + biotinol-AMP complex* (31ZK): BioID crystallizes as a monomer, in line with the strongly decreased dimerization constant(*39, 87*). Overall, despite the large number of mutations between BioID and TurboID, the two monomeric structures are more similar than the protomers of dimeric BirA (2EWN) and BioID (**Fig. S15A**), confirming that dimerization plays a significant role in structural reorganization(*23*). Despite fully occupied, bound biotinol-AMP, the adenosine binding loop (ABL) is largely disordered (W223 stacks with the adenine base, resulting in a W123/adenine/W223 stack) and could not be built with confidence. A disordered ABL was also observed in the crystal structure of G142A-BirA, which has a 100-fold reduced affinity for biotin-AMP(*88*) despite an intact R118-D176 salt bridge. Therefore, BioID’s low biotin-AMP affinity is most likely due to a disordered ABL. The backbone amide of G118 is within H-bonding distance of the biotinol-AMP phosphate oxygen atom (O1P, 2.8 Å) and the biotinol-acyl oxygen (OBB, 2.9 Å) (**Fig. S15G-H** top). The interaction of the other phosphate oxygen atom (O2P) and D176 differs between TurboID (2.7 Å) and BioID (2.8 Å) due to an inward flip of N175 into the active site in the latter (**Fig. S15G-H** bottom). The outward orientation of N175 observed in TurboID is prevented by the S150 side chain (it is G150 in TurboID) (**Fig. S16P**).

*TurboID + biotinol-AMP complex* (29XD): In the TurboID complex, the adenine binding loop is also closed, and as in dimeric BirA, W223 takes the out-position (**Fig. S15A**). V219 is positioned atop the adenine base which stacks with W123. One of the phosphate oxygens interacts with S118 (2.7 Å) and R121 (3.0 Å), while the other oxygen interacts with K183 (3.1 Å), which also interacts with the ribose O5’, D176 (2.6 Å), and a water molecule (2.9 Å) (**Fig. S15I** top). The other carboxylate oxygen of D176 forms a hydrogen bond with the amide of I187 (3.1 Å). N175 has the flipped-out conformation. R121 forms a bidentate salt bridge with E313, shielding the phosphate (**Fig. S15I** bottom).

*TurboID + biotin-AMP complex* (29XF): Biotin-AMP was generated *in crystallo* (see Methods section), and is only partially occupied, which is the likely reason that the density of the adenine binding loop could not be built. The structures of the biotinol-AMP and biotin-AMP complex of Turbo ID are highly similar. However, K183 is positioned differently, interacting with the additional acyl oxygen, activating it for nucleophilic attack (**Fig. S15J**).

#### Supplementary Text 2: N175/D176 switch couples substrate docking to biotin transfer

The biotinol-AMP complexes of homodimeric and single-mutation (G142A, R118G/BioID, D197A) monomeric BirA show two main differences: first, the ABL is only ordered in dimeric BirA (2EWN), in the monomeric variants W223 stacks with the adenine ring (**Fig. S15A**); second, the side chain of N175 points out of the active site in dimeric BirA (**Fig. S16A**), whereas it points into it in the monomeric forms. The latter conformational rearrangement is accompanied by a change of the backbone conformation; the Ramachandran angles of N175/D176 are disallowed in BirA + biotinol-AMP complex (2EWN) but allowed in the monomeric single mutants (**Fig. S16B-G**) as it is in the BirA + biotin complex (1HXD; **Fig. S16H**). Note that this conformational switch is not a mutation artifact but of functional relevance since the N175 side chain points into the active site in the biotin + $Mg^{2+}$-ATP complex of TurboID, most likely to coordinate the $Mg^{2+}$ ion together with D176 (30GS, 30HH, **Fig. S16K**), whereas it is oriented outwards in the biotinol-AMP (**Fig. S16I**) and biotin-AMP (**Fig. S16J**) complexes. The outwards conformation in TurboID is enabled by the S150G and L151P substitutions. In the monomeric single-residue mutants of BirA the N175 side chain would clash with the one of S150 (**Fig. S16L** left). This clash is prevented in dimeric BirA (2EWN) due to the interactions of T195 located in the beta hairpin of the other protomer and S150 and N175 (**Fig. S16L** right). Thus, dimerization results in removal of the occlusion of the active site by the N175 side chain. By contrast, in the monomeric (G142A, R118G/BioID, D197A) mutants of BirA, N175 would block the substrate lysine’s access to biotin-AMP and thus obstruct the biotinylation reaction (**Fig. S16M**).

It seems that the N175 switch is not only functionally important for the adenylation reaction ($Mg^{2+}$ coordination) but also serves as the ultimate specificity gate in the biotinylation reaction since it occludes the active site upon monomerization, a necessary step before heterodimerization can occur. Only the energy provided by interaction with cognate substrate or another BirA molecule induces the structural change that flips it out of the active site. Indeed, MD simulations show (**Fig. S3**) that interaction between BirA (or BioID) and BCCP induces significant structural changes in the connecting helix (and thus S150 that sterically hinders N175 flip) as well as the beta hairpin. The N175 flip as well as breakage of the R118-D176 salt bridge not only provides spatial access for the incoming lysine residue but also frees D176, so that it can act as a catalytic base for lysine deprotonation. Thus, it seems that the R118-D176 salt bridge and the N175/D176 switch are complementary specificity checks to achieve the extraordinary specificity observed in BirA. In MD simulations, engaging BCCP or AviTag broke the R118-D176 salt bridge, with little difference in Cα-Cα backbone distances (**Fig. S16N-O**).

The functional importance of this extra stringency likely comes down to BirA’s dual function: it is a repressor regulating biotin synthesis as a biotin-AMP-bound homodimer, but in the presence of its cognate substrate BCCP it forms a heterodimer, biotinylating BCCP’s K53 in the process. The same interface is used for homo- and hetero-dimerization, involving regions that couple directly to the active site, thus ensuring that biotin synthesis is only shut off when it is actually present in the cell and that only cognate substrate can be biotinylated.

TurboID has evolved to stabilize two structural features that are otherwise only observed in homodimeric BirA: a closed/structured ABL and a flipped-out N175 conformation. The latter, enabled by the S150G mutation, circumvents structural reorganization induced by acceptor protein binding (**Fig. S16P**), thereby making TurboID promiscuous.

### Supplementary Text 3: Effect of individual TurboID mutations

*A146Δ and surrounding regions*. As shown in the mutation reversion analysis (**Fig. S7**), TurboID mutations near the protein substrate binding site (A146Δ, E140K, Q141R, S150G, L151P, T192A, K194I) remove its recognition of cognate substrate. These mutations also disrupt the homodimerization surface (**Fig. S4D-E**). In the crystal structure, the deletion of A146 severely affects the conformation of the connecting helix and the turn prior to it (**Fig. S17A**). Comparing the structures around the 192-197 beta hairpin between BioID (PDB: 31ZK) and TurboID (29XD) shows that two substitutions in TurboID (T192A, K194I) result in a favorable P143-I194 interaction (**Fig. S17B**). Moreover, A192 fits well into the hydrophobic region I98/L95 (**Fig. S17B**), which likely contributes to the stabilization of the beta hairpin conformation observed in TurboID. Compared to BioID, in TurboID the connecting helix is rotated by ~6° towards the C-terminal domain (CTD); its tip as well as that of the beta-hairpin are rotated away from the predicted BCCP docking area (around residues 59-61) (**Fig. S17A**). On the yeast surface, we found that reverting A146Δ or T192A/K194I decreased promiscuous labeling (**Fig. S17C-E**), supporting the idea that these mutations stabilize an active conformation of TurboID.

E140K and Q141R clearly change the surface potential, and according to the mutation reversion analysis, these mutations are important for restoring enzyme stability (**Fig. S17D**). The S150G/L151P mutations are expected to alter the local dynamics of nearby regions including the N175/D176 switch, which is elaborated on in **Supplementary Text 2**). Because this switch functions in catalysis, by deprotonating incoming lysines (D176) and coordinating the $Mg^{2+}$ ion (**Fig. S16**), perturbations to dynamics by S150G/L151P may affect catalysis rate. In our mutation reversion analysis, these mutations indeed had a significant effect on biotinylation efficiency observed in mammalian cells (**Fig. S7**).

*Other TurboID mutations.* Interestingly, on the yeast surface, reverting the above-mentioned mutants reduces the promiscuous labeling activity to the range exhibited by BioID on the yeast surface (**Fig. S17C-E**), but not inside mammalian cells (**Fig. S7**). Therefore, the remaining mutations (Q65P, I87V, V160A, M209V, M241T, S263P, I305V) may contribute to improving enzyme stability and function especially at mammalian physiological temperatures (37°C vs. 25-30 °C in yeast). TurboID is more stable than BirA: apo-TurboID’s $T_m$ is 6 °C higher than apo-BirA’s $T_m$ (47 °C vs 41 °C), while they have similar $T_m$ values in their ligand-bound states (**Fig. 4E**). Thus, a number of these mutations are likely to increase TurboID stability.

Mutations in TurboID may increase stability via remodeling interdomain interactions between the connecting helix and the adjacent regions, namely, helices α8 and α9 and adenylate-binding loop (ABL) (**Fig. S17F**). For example, the interaction between Y261 (α9 helix) and the carbonyl of A249 (α8 helix) that is present in monomeric single mutants of BirA is weakened in TurboID (**Fig. S17G**). In TurboID, the mutations V160A and M241T map to adjacent regions of the connecting helix and α8 helix, respectively, and contribute to remodeling the inter-helical interactions (**Fig. S17G** right). Within the same interaction network, the M209V substitution on the ABL packs nicely with L238 on the α8 helix (**Fig. S17G** right).

Q65P and I87V probably affect the mobility of the N-terminal domain (NTD), which is rotated by ~5° in TurboID compared to BioID, while S263P likely affects the mobility of the CTD, rotated by ~ 4° in TurboID (**Fig. S17H**). Collectively, our data provide insights into the possible functions of individual TurboID mutations (**Fig. S17I**).

### Supplementary Text 4: Engineering Turbo2

*$1^{st}$ phase: Identification of target regions and initial screening.* To identify regions of TurboID to target for engineering, we used MD simulations to calculate the flexibility (RMSF) of each region and to predict representative structures with different conformations. We focused on regions showing different conformations and/or flexibility in TurboID compared to BirA and BioID: the C-terminal domain (CTD), connecting helix, and beta hairpin (**Fig. S8A-B**).

To engineer the CTD, we used representative structures of two conformations (“open” and “closed”) from MD simulations as inputs for conformational biasing(*89*) (**Fig. S8C-D**). The 8 mutations predicted to bias the CTD towards the “open” conformation were tested in mammalian cells, and 4 of them showed 25-50% increase in labeling intensity (**Fig. S9A-B**). Three representative mutants were evaluated in preliminary proteomics, but both showed no change in substrate protein preference compared to TurboID (**Fig. S10A-C**).

For the connecting helix, because this region showed high flexibility with no distinctive conformations in MD simulations, we used directed evolution to engineer it, starting with a connecting helix library generated by site-saturation mutagenesis (**Fig. S8E-F**). The 9 mutants enriched by yeast surface display selection were expressed in mammalian cells (**Fig. S9A-B**). A number showed increased labeling intensity only due to enhanced self-labeling, which is a common artifact that arises from yeast surface display evolution(*90*). The two most promiscuous mutants both retained P143 (PQSC with P143P/A144Q/A145S/I147C mutations, and PTSI with P143P/A144T/A145S/I146I mutations). In the TurboID structure, P143 helps to stabilize the beta hairpin through the P143–K194I interaction (**Fig. S17B**). PQSC was the clear winner with a 2-fold increase in labeling activity, though it exhibited no change in protein substrate preference compared to TurboID, according to streptavidin blot (**Fig. S9A**) and preliminary proteomics (**Fig. S10A-C**).

For the beta hairpin, because MD simulations predicted decreased flexibility in this region for TurboID compared to BirA and BioID (**Fig. 3F**), we hypothesized that rigidifying it may promote substrate protein binding by reducing entropic cost. We therefore used the inverse-folding model ProteinMPNN to design sequences predicted to fold into the target beta hairpin structure, followed by secondary validation using AlphaFold. Similar structure-based computational protein design pipelines have been reported to generate highly ordered proteins with favorable stability properties(*28, 91*). 3 out of 10 mutants showed improved expression compared to TurboID with similar labeling intensity (**Fig. S9A-B**). Two representative mutants, B3 and B9, were evaluated in preliminary proteomics and showed clear changes in substrate protein preference (**Fig. S10D**).

*$2^{nd}$ phase: Beta hairpin remodeling.* In the second phase of engineering, we focused on the beta hairpin region and explored a more drastic diversification of this region using RFDiffusion(*84*) and ProteinMPNN(*28*) (**Fig. S8G**). With RFDiffusion, we varied the sequence length 8-20 aa (original length is 15 aa) and generated 32 designs for each length setting, using the Colab pipeline (https://colab.research.google.com/github/sokrypton/ColabDesign/blob/main/rf/examples/diffusion.ipynb) (note that the Colab pipeline uses ProteinMPNN to generate 8 sequences per design and uses AlphaFold validation to select the best sequence for each design). All the designs were manually inspected to select a representative set for testing, based on their structural integrity and sequence diversity. 48 total designs were tested in mammalian cells. Overall, beta hairpin truncation led to a major reduction in labeling intensity, while rigidification and extension

produced labeling intensities comparable to TurboID (**Fig. S9C-F**). We performed preliminary proteomics with the most active mutant B1.20 (+5aa extension) and found a greater change in substrate protein preference (**Fig. S10D**). Because the degree of change and protein coverage were larger than for the initially-designed rigidification mutants B3 and B9, we selected B1.20 as a candidate for our final Turbo2.

We also noticed that some beta hairpin designs, including B3 and B9, showed signs of more uneven labeling (with certain bands being much more prominent than others) based on streptavidin blot fingerprint analysis (**Fig. S9A**). We hypothesized that uneven labeling may be driven by hydrophobic or charged residues, which introduce sequence bias (though they help to stabilize the beta sheet structure and are therefore enriched in computational designs). Therefore, we selected 24 additional designs with less hydrophobic or negatively charged residues. We also included 2 designs that are structurally disordered to further diversify our screen. Most designs had labeling intensities comparable to that of TurboID and their fingerprints were slightly different from one another (**Fig. S9G-H**). We characterized 8 representative designs in preliminary proteomics, and selected B2.14, which exhibited the highest activity and the best protein coverage, for further analysis (**Fig. S10**).

*Discussion.* Our engineering results provide insights into surface features that are important for promiscuous substrate recognition. For high promiscuity, the enzyme docking surface needs to accommodate many kinds of interactions, which requires the enzyme to balance structural adaptability with the structural precision required for catalysis. For example, a conformationally flexible binding surface (e.g., intrinsically disordered region) may be less optimal for promiscuous catalysis. This is suggested in our beta hairpin truncation results, in which all tested designs showed impaired reactivity accompanied by significant reduction in the total number of proteins labeled (**Fig. S10D-E**). TurboID and Turbo2 may achieve promiscuity by combining a pre-organized structure for reduced entropic cost and an open, accessible active site, such that even transient, weak contacts can lead to biotin transfer.

Turbo2 engineering also highlighted the importance of surface passivation, i.e., removal of distinctive surface features while preserving high reactivity. Some mutants we tested (e.g., B1.20) exhibited less homogeneous labeling patterns and, consequently, reduced proteomics performance, which we attributed to their labeling bias. Turbo2 has extended beta hairpin (+5 aa), which likely helps to compensate for the loss of stability caused by surface passivation. Going even longer was implausible without introducing sticky features to hold together the beta sheets.

Along the way, we serendipitously improved TurboID’s biotin scavenging problem, a major limitation for TurboID users, by mutating the highly conserved E190, which interacts with R116 in the biotin binding loop. This mutation served to reduce biotin affinity without sacrificing total catalytic efficiency. Notably, the beta hairpin designs that lack E190 are all from extension mutants. It is possible that the longer beta turn helps to stabilize the structure and maintain the activity, compensating for the loss of the E190–R116 salt bridge.

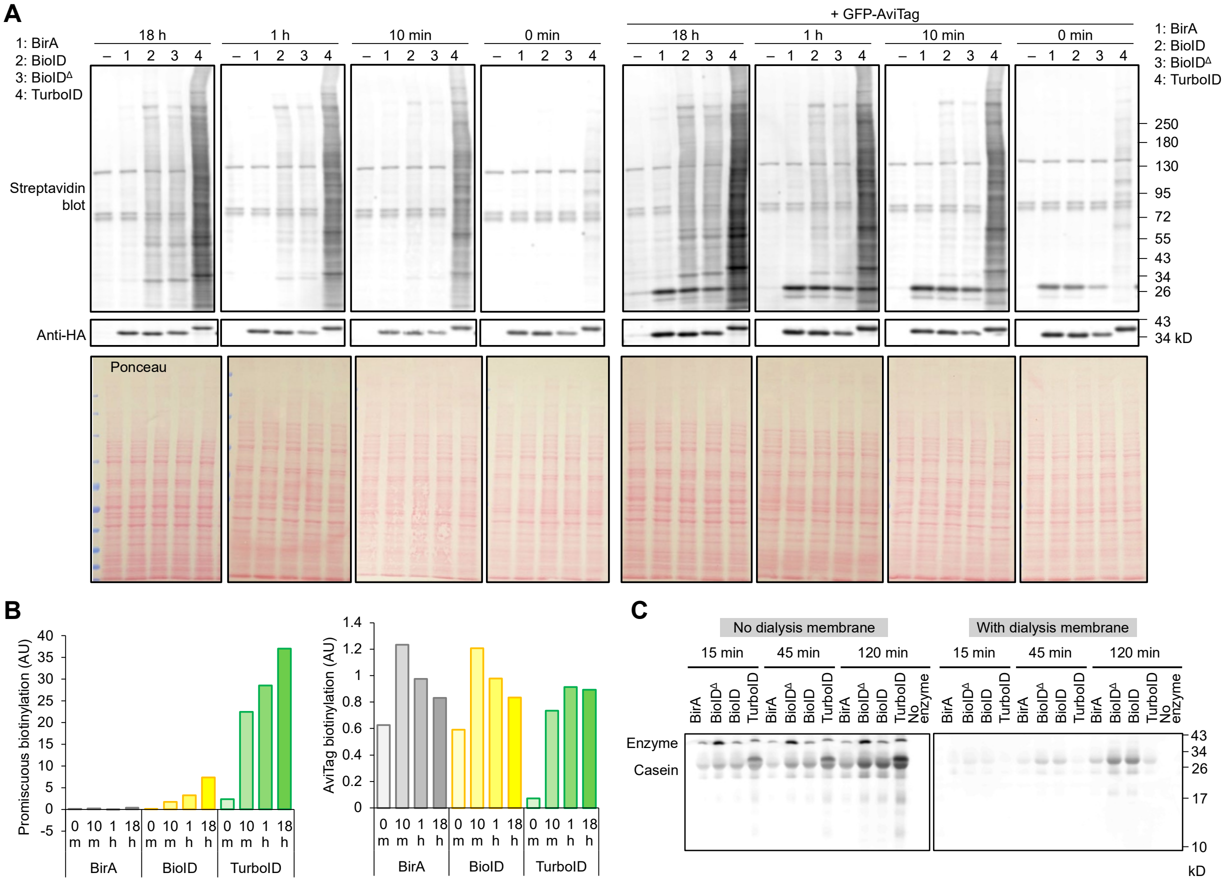


**Fig. S1. Biotinylation time course in cells and dialysis membrane experiment.**

(**A**) Comparison of promiscuous labeling activities in HEK 293T cells for BirA, BioID, BioID$^{\Delta}$, and TurboID (all HA-tagged). Enzymes were expressed in the cytosol with or without GFP-AviTag (28.65 kD). After treatment with biotin for the indicated times, cells were lysed and analyzed by streptavidin blotting. This experiment was performed twice with similar results. (**B**) Quantification of labeling intensities in (A). (**C**) Full time-course for dialysis experiment shown in **Fig. 1H**.

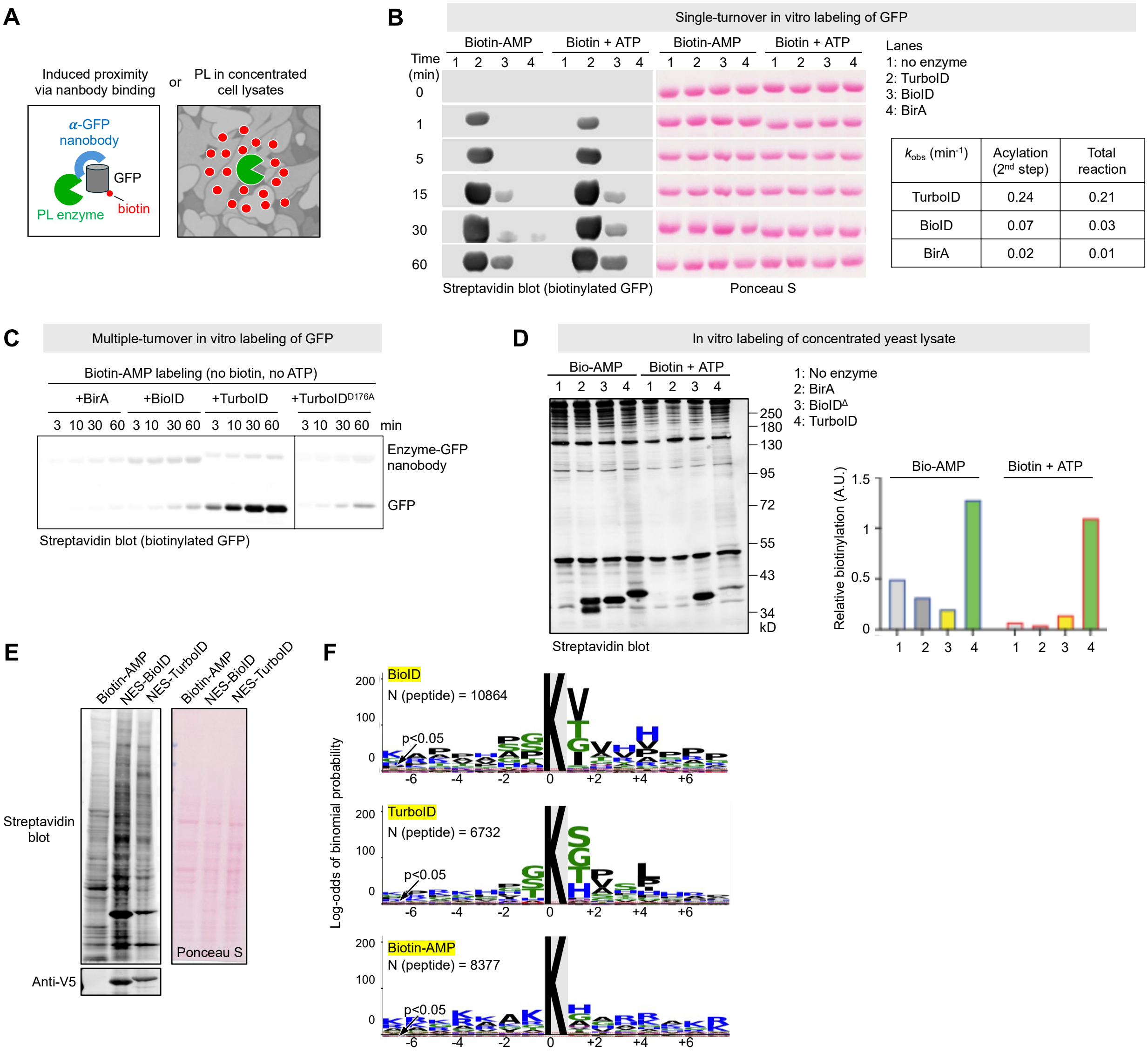


| $k_{obs}$ ($min^{-1}$) | Acylation ($2^{nd}$ step) | Total reaction |
| --- | --- | --- |
| TurboID | 0.24 | 0.21 |
| BioID | 0.07 | 0.03 |
| BirA | 0.02 | 0.01 |



**Fig. S2. Additional data related to acyl biotin transfer mechanism.**

(**A**) Two assay formats to determine if acyl biotin transfer is enzyme-catalyzed. On the left, proximity between enzyme and GFP is induced by nanobody recruitment. On the right, we added purified enzymes to concentrated yeast cell lysate. (**B**) Streptavidin blot for BirA/BioID/TurboID-catalyzed biotinylation of GFP with biotin-AMP or biotin + ATP under single turnover conditions. This experiment was performed once. The right shows quantification of plots shown in **Fig. 1L**. From this experiment, we conclude that acylation is the rate-limiting step of TurboID-catalyzed labeling. (**C**) Streptavidin blots for the experiment quantified in **Fig. 1M**. (**D**) In vitro biotinylation of concentrated yeast lysate by chemically synthesized biotin-AMP, in the absence or presence of TurboID, BioID$^{\Delta}$, or BirA. Lysate was pre-mixed with 1 mM biotinol-AMP to prevent multiple turnovers with hydrolyzed biotin. Right shows quantification of the streptavidin blot. This experiment was performed once. (**E**) Streptavidin blot analysis of samples prepared for peptide mapping. (**F**) Biotinylated peptide sequencing data for TurboID (5 min), BioID (18 hours), and chemical labeling with 350 µM biotin-AMP (1 hour). Peptides were enriched using streptavidin from trypsin-digested, labeled human cytosolic cell extract.

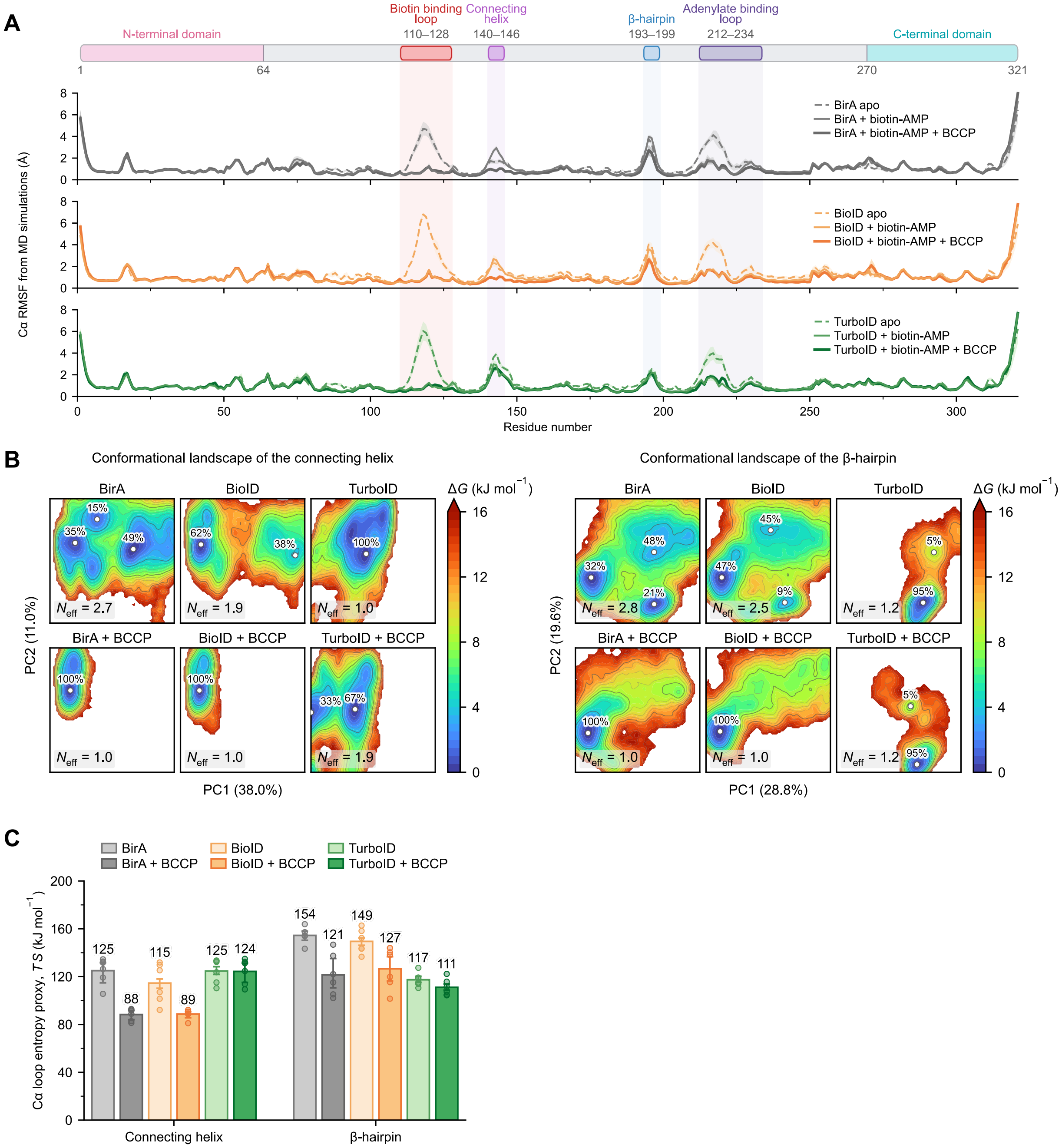


**Fig. S3. Molecular dynamics (MD) simulations of enzyme induced fit.**

(**A**) Same as **Fig. 3F** but with additional conditions. Each enzyme was simulated in the apo state, in complex with biotin-AMP, and in complex with both biotin-AMP and BCCP. For simplicity, we modeled BirA as a monomer. Though TurboID’s recognition of BCCP is impaired compared to that of BirA and BioID, it biotinylates BCCP to a similar extent as many endogenous human proteins; BCCP can therefore serve as a representative non-cognate substrate. BCCP engagement decreases the flexibility of the connecting helix and beta hairpin in BirA and BioID, but not in TurboID. (**B**) Free energy landscapes of the connecting helix (left) and β-hairpin (right) from 2 μs MD simulations with biotin-AMP bound, showing principal component analysis (PCA) of the Cα-

$C\alpha$ distance matrix. The $\Delta G$ values are inferred at 310.15 K. $N_{\text{eff}}$ is the Boltzmann-weighted effective number of basins. BirA and BioID each showed with 2-3 basins that collapsed into a single basin following BCCP engagement, consistent with an induced fit mechanism. By contrast, TurboID started with a single basin that either did not change (for the beta hairpin) or expanded (for the connecting helix) when BCCP was added. (**C**) Local $C\alpha$ quasi-harmonic Schlitter $TS$ for the connecting helix and the β-hairpin. Error bars show 95% replicate-bootstrap confidence intervals over the six per-trajectory estimates, and circles show all individual trajectories. These conformational entropy estimations suggest that TurboID’s beta hairpin is already rigidified in the biotin-AMP-bound state relative to those of BirA and BioID, and undergoes no further loss of conformational entropy upon BCCP engagement, thereby reducing the entropic penalty of protein substrate binding, while its connecting helix remains flexible following BCCP binding, again with the effect of reducing entropic cost.

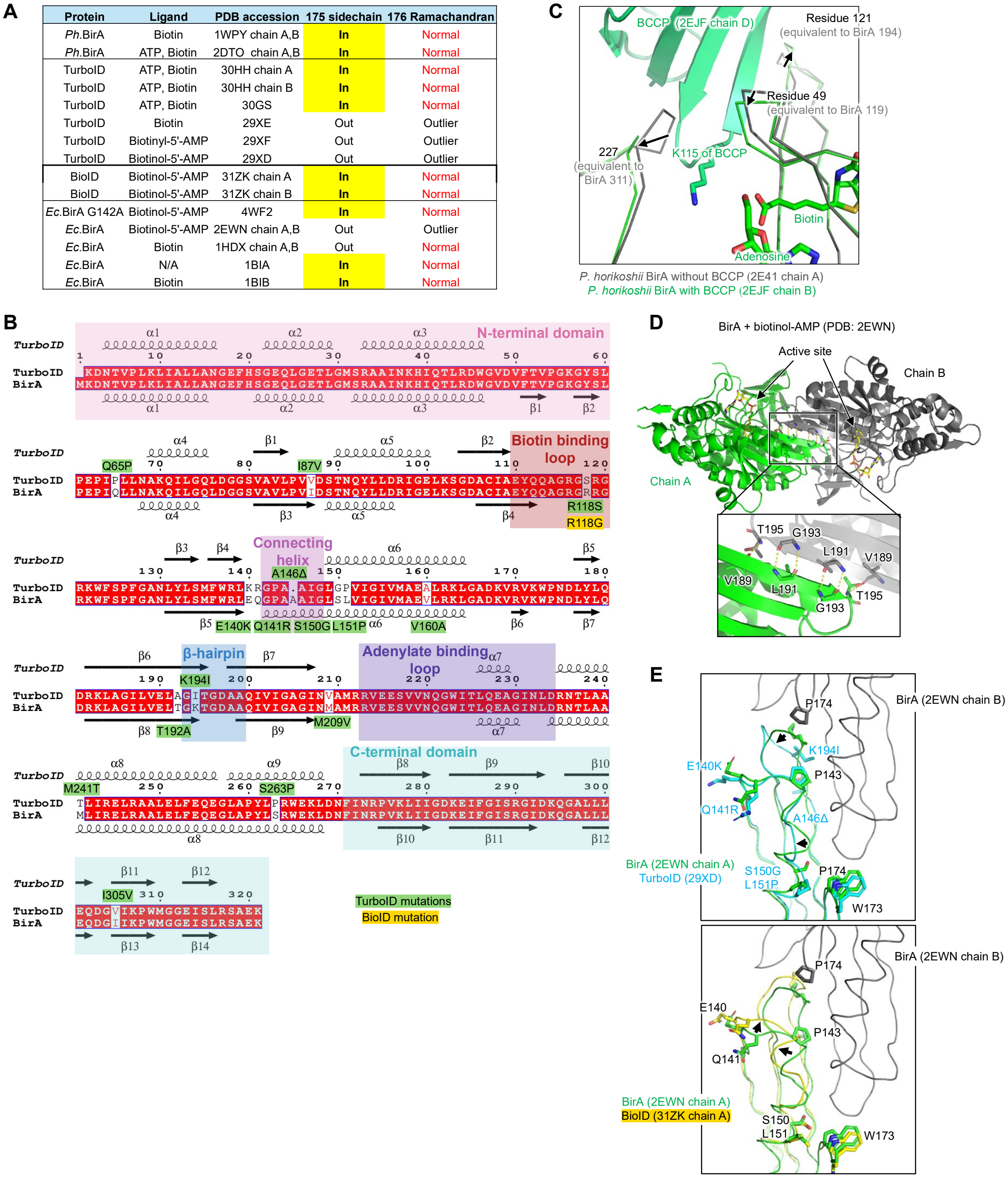

**A**

| Protein | Ligand | PDB accession | 175 sidechain | 176 Ramachandran |
|---|---|---|---|---|
| *Ph*.BirA | Biotin | 1WPY chain A,B | **In** | Normal |
| *Ph*.BirA | ATP, Biotin | 2DTO chain A,B | **In** | Normal |
| TurboID | ATP, Biotin | 30HH chain A | **In** | Normal |
| TurboID | ATP, Biotin | 30HH chain B | **In** | Normal |
| TurboID | ATP, Biotin | 30GS | **In** | Normal |
| TurboID | Biotin | 29XE | Out | Outlier |
| TurboID | Biotinyl-5'-AMP | 29XF | Out | Outlier |
| TurboID | Biotinol-5'-AMP | 29XD | Out | Outlier |
| BioID | Biotinol-5'-AMP | 31ZK chain A | **In** | Normal |
| BioID | Biotinol-5'-AMP | 31ZK chain B | **In** | Normal |
| *Ec*.BirA G142A | Biotinol-5'-AMP | 4WF2 | **In** | Normal |
| *Ec*.BirA | Biotinol-5'-AMP | 2EWN chain A,B | Out | Outlier |
| *Ec*.BirA | Biotin | 1HDX chain A,B | Out | Normal |
| *Ec*.BirA | N/A | 1BIA | **In** | Normal |
| *Ec*.BirA | Biotin | 1BIB | **In** | Normal |



**Fig. S4. Overview of BirA, BioID, and TurboID structures.**

(**A**) Table of published BirA structures discussed in **Supplementary Text 1-4**, along with the TurboID and BioID structures reported here. (**B**) Structure-based alignment of TurboID and wild-type BirA sequences. Fig. generated using ESPript(*92*). (**C**) Structural changes induced by binding of the BCCP substrate protein to *P. horikoshii* BirA(*20*)**.** The structures of *Ph.* BirA complexed with biotinol-AMP (2E41) and with adenosine/biotin and BCCP (2EFJ) are overlaid. Black arrows point to large structural changes indicative of an induced fit mechanism. *Ph*.BirA contains the mutations R48A and K111A in both structures. In the wild-type biotin-AMP *Ph*.BirA complex

(1WQW), the region comprising R48-K52 (corresponding to S118-K122 in TurboID) is largely disordered, as is the adjacent region 227-232. (**D**) BirA complexed with biotinol-AMP (2EWN) is dimeric, with the β6 strands forming an antiparallel β-sheet[2], shown in a close-up view. This interaction affects the β6/7 hairpin, the adjacent β5/α6 turn, as well as the active site residues. (**E**) Structural changes in monomeric mutants. TurboID (29XD, cyan, top) and BioID (31ZK, yellow, bottom) are overlaid with dimeric wild-type BirA (2EWN, green/black). Major differences indicated by arrows.

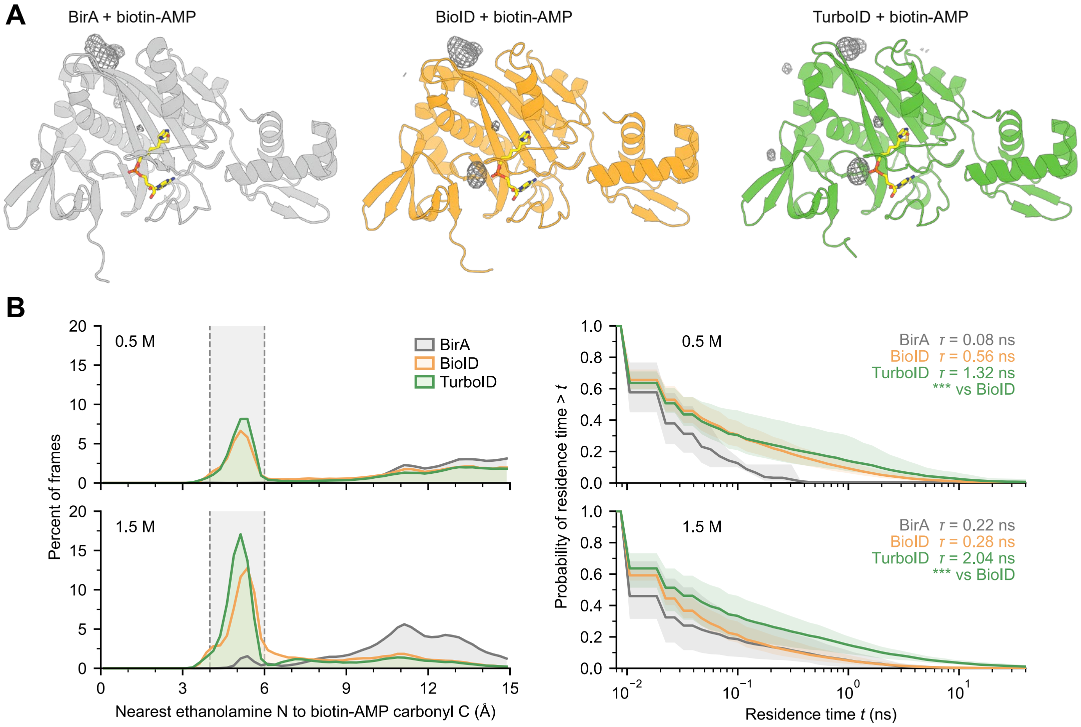


**Fig. S5. MD simulations of enzymes with ethanolamine.**

(**A**) Mesh diagram showing regions of high ethanolamine nitrogen atom occupancy across six replicates of 2 μs MD simulations. 1.5 M of protonated ethanolamine ion was used. (**B**) Distribution of per-frame distance from the biotin-AMP carbonyl carbon to the nearest free ethanolamine nitrogen atom (left) and ethanolamine residence times in the active site (right) with 0.5 M (top) and 1.5 M (bottom) ethanolamine ions added.

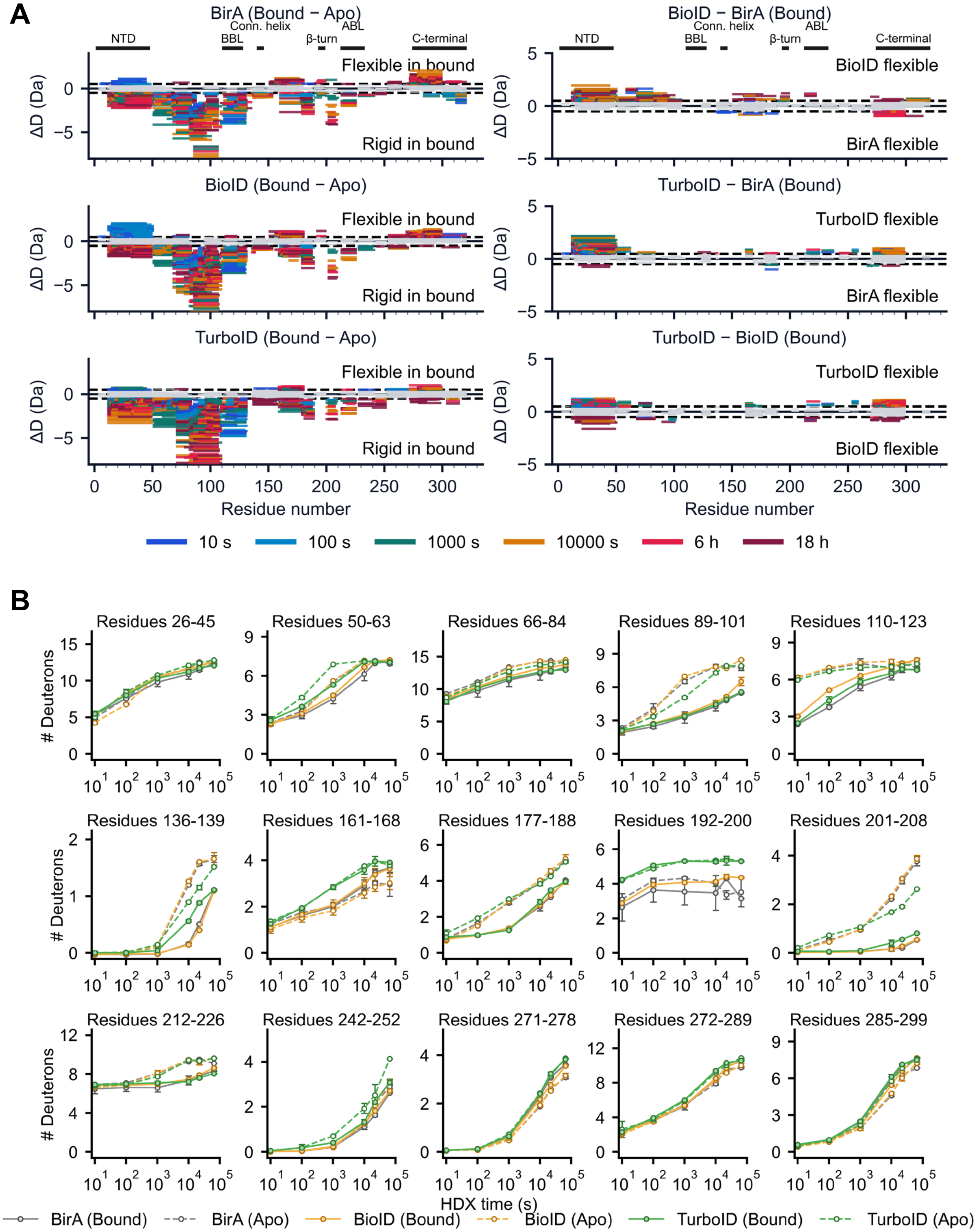



**Fig. S6. Differential HDX of BirA, BioID, and TurboID.**

(**A**) Woods plots showing sequence-matched peptide-level uptake differences at 10 s, 100 s, 1,000 s, 10,000 s, 6 h, and 18 h. Left panels show differences between ligand-bound versus apo conditions; negative values indicate ligand-induced rigidity, whereas positive values indicate increased flexibility upon binding. Right panels show pairwise comparisons of the ligand-bound enzymes; positive values indicate greater uptake in the first enzyme named. Dashed lines mark the ±0.5-Da threshold for notable differences, and non-significant peptides (within ±0.5 Da) are shown in light gray**.** Domain locations are indicated above the plots. ABL, adenosine binding loop. BBL, biotin binding loop. Data represent biological replicates for BirA and TurboID ($n = 2$) and technical replicates for BioID ($n = 2$). (**B**) Uptake curves for 15 selected peptides across key functional regions are shown for apo (dashed lines) and biotinol-AMP-bound (solid lines) states from 10 s to 18 h. Direct cross-enzyme comparisons were done for sequence-matched peptides, except peptide 110-123, containing the R118G/S substitutions in BioID/TurboID, and peptide 192-200, containing the T192A and K194I substitutions in TurboID. Data represent biological replicates for BirA and TurboID ($n = 2$) and technical replicates for BioID ($n = 2$). Most ligand-binding regions showed increased protection, particularly within the NTD, BBL, and ABL, whereas peptides 161-168 and C-terminal regions exhibited localized deprotection. Interestingly, TurboID is less protected in these regions than the other two proteins are in both apo and holo forms, consistent with the trend observed in MD simulations (**Fig. S3A**). For both peptides, the substitutions were predicted to decrease intrinsic exchange rates relative to BirA, and thus the changes cannot be accounted for solely by the chemistry of the mutation.

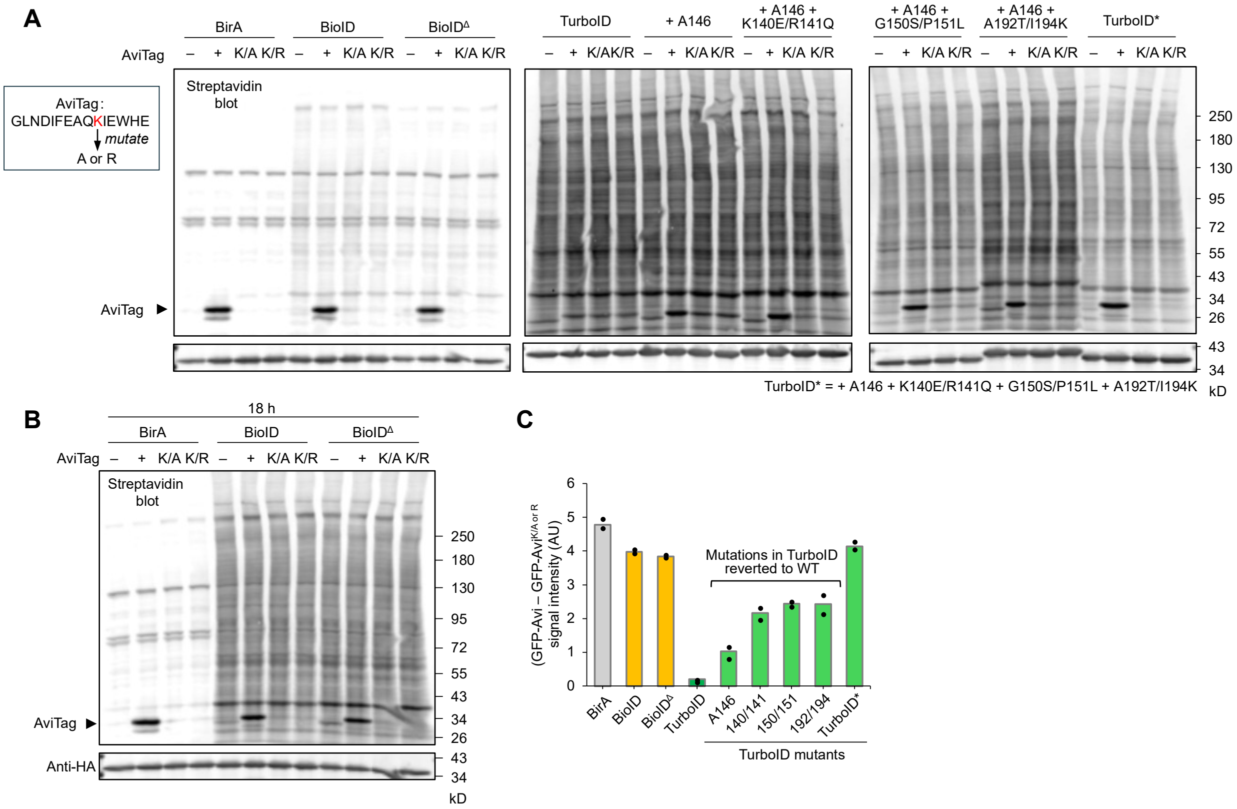


**Fig. S7. Reversion of TurboID mutations to restore AviTag recognition.**

(**A**) Comparison of AviTag-specific and promiscuous labeling in the cytosol of HEK 293T cells. HA-fused enzymes were expressed with or without GFP-AviTag (28.65 kD), whose acceptor lysine is either intact (+) or mutated to alanine (K/A) or arginine (K/R). After treatment with biotin for 10 minutes, cells were lysed and analyzed by streptavidin blotting. BirA, BioID, and TurboID* show sequence-specific labeling on GFP-AviTag. (**B**) Similar experiment to (A) but with 18 hours of biotin labeling. (**C**) Quantification of data in (A) from two replicates.

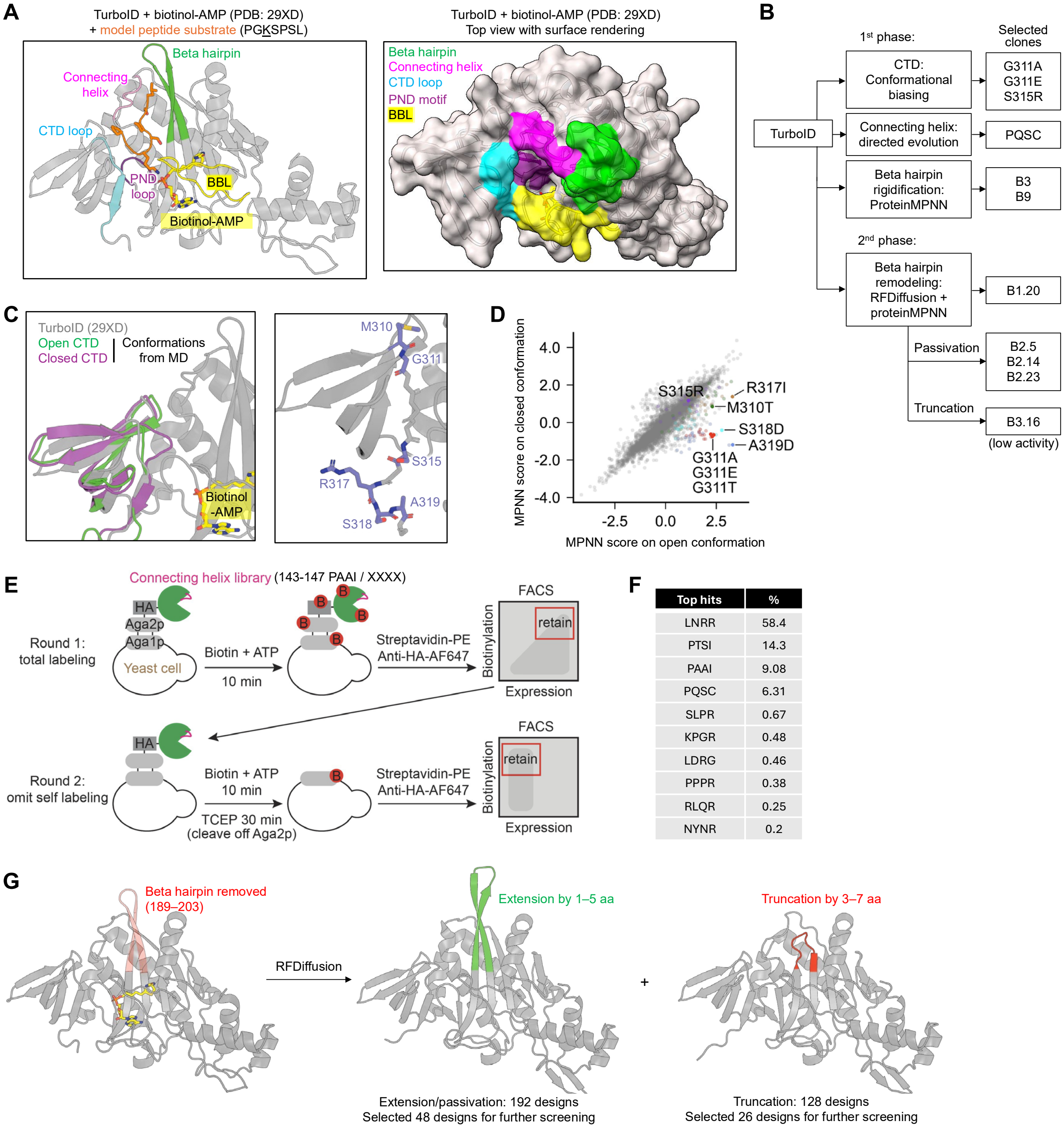


| Top hits | % |
| --- | --- |
| LNRR | 58.4 |
| PTSI | 14.3 |
| PAAI | 9.08 |
| PQSC | 6.31 |
| SLPR | 0.67 |
| KPGR | 0.48 |
| LDRG | 0.46 |
| PPPR | 0.38 |
| RLQR | 0.25 |
| NYNR | 0.2 |

**Fig. S8. Overview of Turbo2 engineering.**

(**A**) Side view (left) and top view (right) of TurboID with regions targeted for engineering colored blue (CTD), pink (connecting helix), and green (beta hairpin). Regions important for catalysis are colored in red (biotin-binding loop; BBL) and purple (PND loop containing the N175/D176 switch). (**B**) Flowchart of Turbo2 engineering. (**C**) “Open” and “Closed” CTD structures observed in MD simulations of TurboID were used as inputs for Conformational Biasing (CB)(*27*). (**D**) CB analysis was used to select open-biasing mutations, clustered at the bottom right corner of the plot. (**E**) Schematic illustration of connecting helix directed evolution. The yeast library was generated by randomizing the interest region by saturation mutagenesis, and sorted based on promiscuous labeling activity. (**F**) Top hits from the connecting helix directed evolution. (**G**) Schematic illustration of beta hairpin remodeling by RFDiffusion. See **Supplementary Text 4** for details.

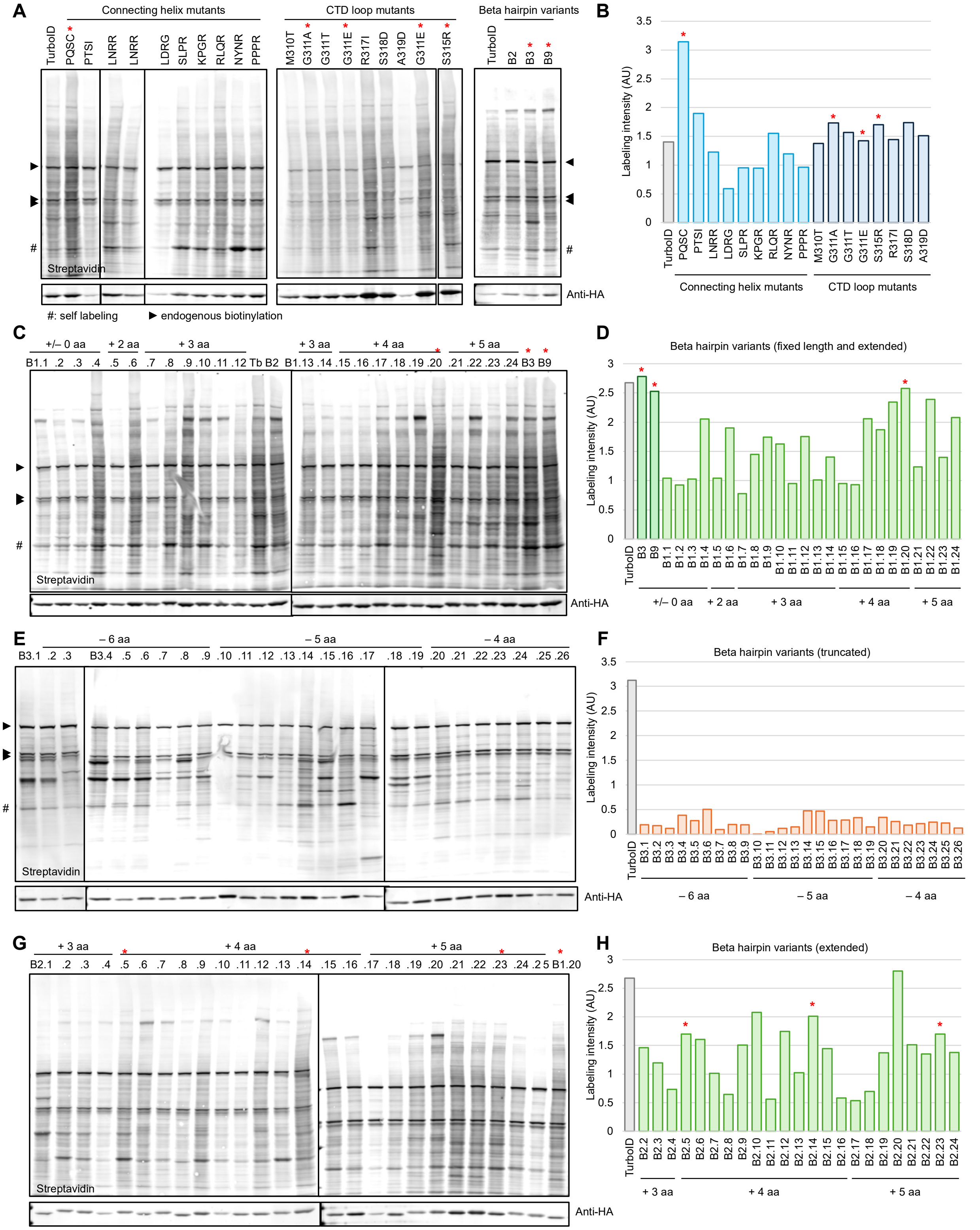



**Fig. S9. Streptavidin blot analysis of TurboID variants.**

(**A, C, E, G**) Comparison of labeling activities and fingerprints by streptavidin blotting of HEK 293T cell lysates, following 10 min treatment of live cells with 250 μM biotin. Each blot was repeated two times with similar results. Arrowheads point to endogenous biotinylated mammalian proteins. # indicates TurboID self-labeling. Anti-HA detects TurboID expression. (**B, D, F, H**) Quantification of labeling intensities by flow cytometry. After biotin treatment (10 min, 250 μM biotin), cells were lifted by trypsinization, fixed, permeabilized, and stained with anti-HA-Alexa Fluor 647 and streptavidin-PE. Cells were gated for the high-expressing population, and their streptavidin-PE signals were quantified. (B) was repeated two times with similar results, and the other experiments were performed once.

**A**

| Connecting helix (144–147) | |
|---|---|
| TurboID | PAAI |
| PQSC | PQSC |
| **CTD loop (310–320)** | |
| TurboID | MGGEISLRSAE |
| G311A | MAGEISLRSAE |
| G311E | MEGEISLRSAE |
| S315R | MGGEIRLRSAE |

| Beta hairpin (189–203) | |
|---|---|
| TurboID | VELAGITGDAAQIVI |
| B3 | VETRYVAPAELLVVI |
| B9 | VEAIPLAPAETAVII |
| B1.20 | ITLVEATDASGKTLTYAII |
| B2.5 | IERRELTRADGTRESVAIV |
| B2.14 (TurboID2) | ITTAQVRRADGTVETVVVI |
| B2.23 | IERAPAEREAALGLGTAVVI |
| B3.16 | IDREAGVIGV |

**B**

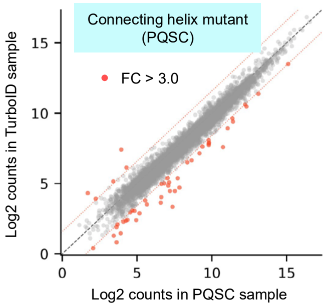


**C**

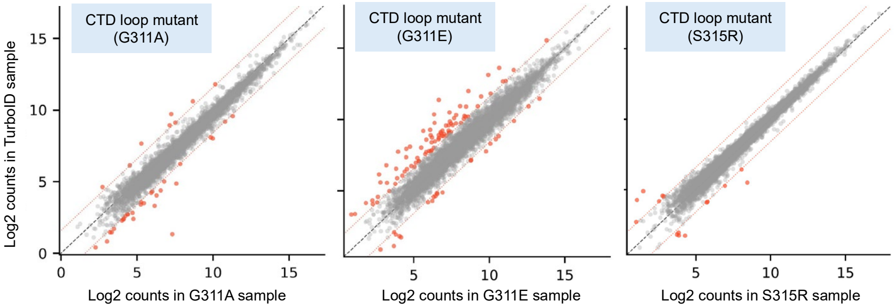


**D**

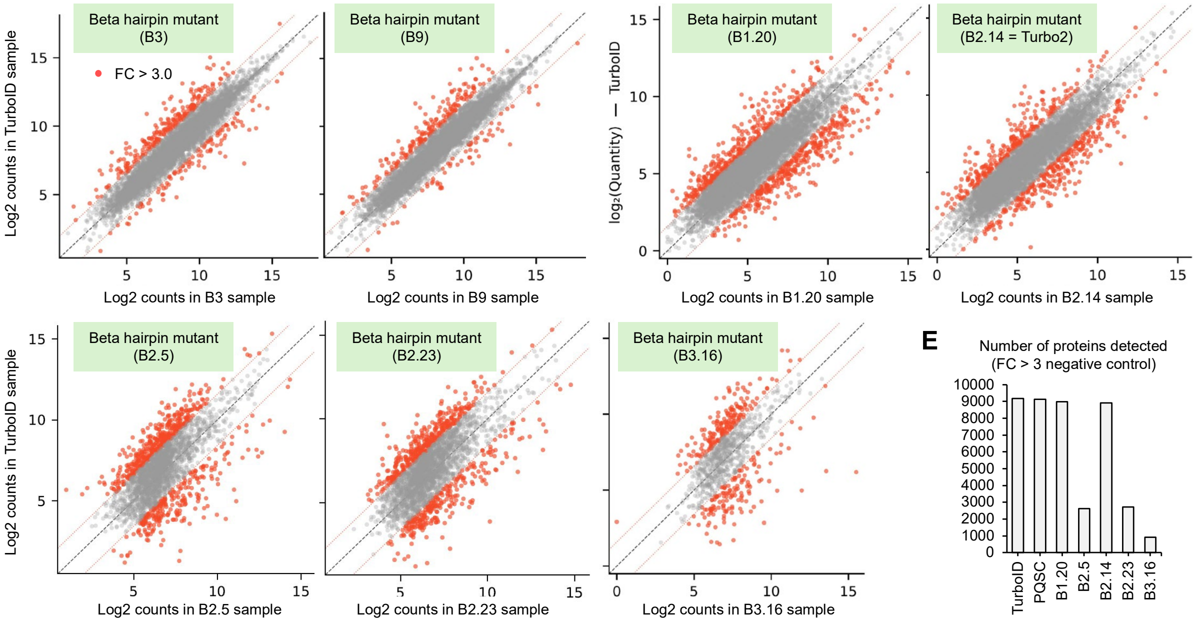


**Fig. S10. Preliminary proteomics on selected TurboID variants.**

(**A**) Summary table of variants tested, with mutated or inserted residues colored red. (**B–D**) Scatter plots from single-replicate proteomics analysis to compare the protein substrate preferences of each variant (x-axis) with that of TurboID (y axis). Data from untransfected cells were used to define the cutoff (FC > 3.0). Red indicates proteins with FC > 3.0 in the TurboID vs. mutant comparison. (**E**) Total Number of proteins detected in proteomics analysis. B2.5, B2.23, and B3.16 detected fewer proteins than TurboID, PQSC, B1.20, and B2.14.

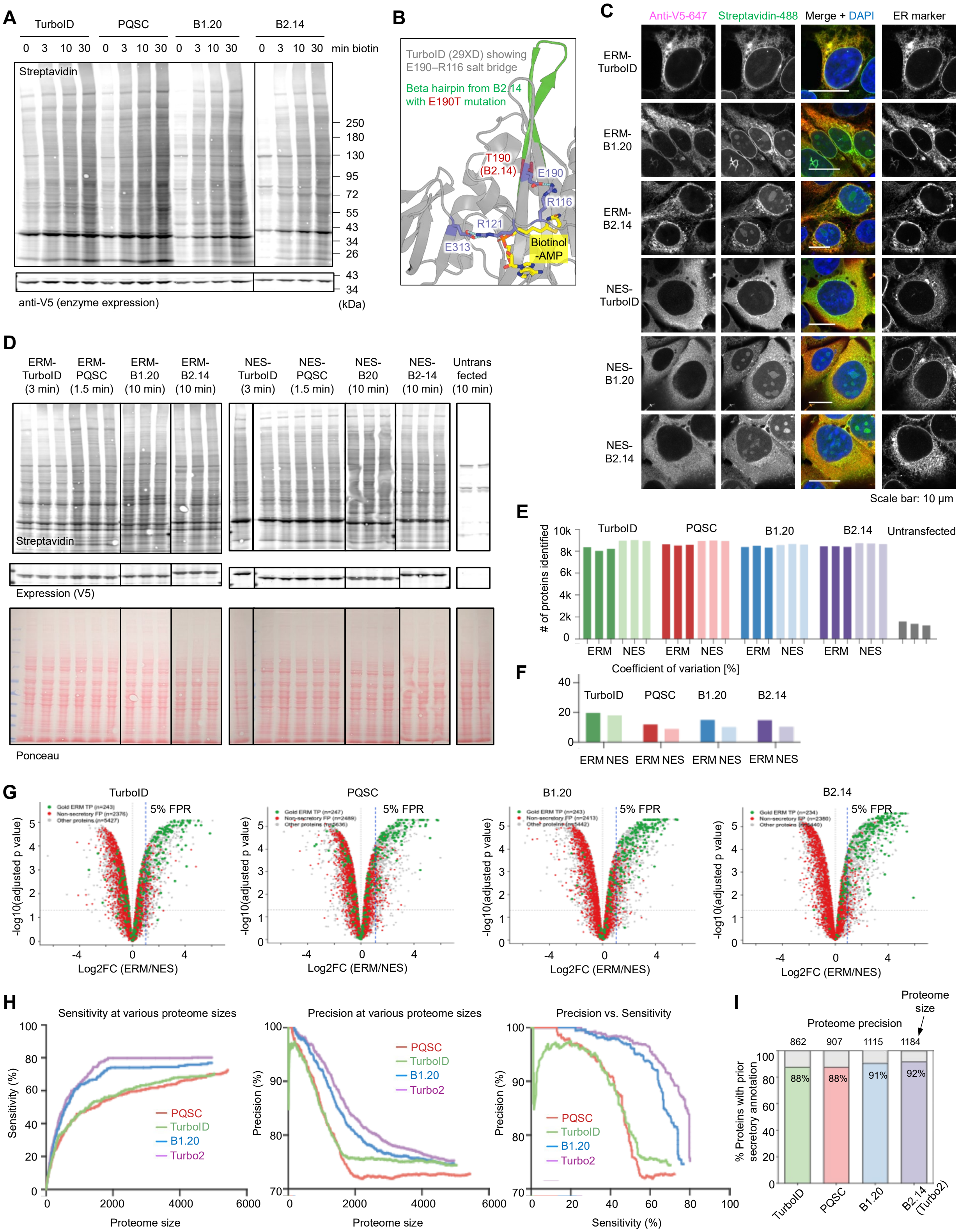

A
TurboID
PQSC
B1.20
B2.14
0 3 10 30
0 3 10 30
0 3 10 30
0 3 10 30
min biotin
Streptavidin
250
180
130
95
72
55
43
34
26
43
34
(kDa)
anti-V5 (enzyme expression)
B
TurboID (29XD) showing E190–R116 salt bridge
Beta hairpin from B2.14 with E190T mutation
T190 (B2.14)
E190
R116
R121
E313
Biotinol-AMP
C
Anti-V5-647
Streptavidin-488
Merge + DAPI
ER marker
ERM-TurboID
ERM-B1.20
ERM-B2.14
NES-TurboID
NES-B1.20
NES-B2.14
Scale bar: 10 µm
D
ERM-TurboID (3 min)
ERM-PQSC (1.5 min)
ERM-B1.20 (10 min)
ERM-B2.14 (10 min)
NES-TurboID (3 min)
NES-PQSC (1.5 min)
NES-B20 (10 min)
NES-B2-14 (10 min)
Untransfected (10 min)
Streptavidin
Expression (V5)
Ponceau
E
# of proteins identified
10k
8k
6k
4k
2k
0
TurboID
PQSC
B1.20
B2.14
Untransfected
ERM NES
ERM NES
ERM NES
ERM NES
F
Coefficient of variation [%]
40
20
0
TurboID
PQSC
B1.20
B2.14
ERM NES
ERM NES
ERM NES
ERM NES
G
TurboID
Gold ERM TP (n=243)
Non-secretory FP (n=2376)
Other proteins (n=5427)
5% FPR
-log10(adjusted p value)
5 4 3 2 1 0
-4 0 4
Log2FC (ERM/NES)
PQSC
Gold ERM TP (n=247)
Non-secretory FP (n=2489)
Other proteins (n=5636)
5% FPR
-log10(adjusted p value)
5 4 3 2 1 0
-4 0 4
Log2FC (ERM/NES)
B1.20
Gold ERM TP (n=243)
Non-secretory FP (n=2413)
Other proteins (n=5442)
5% FPR
-log10(adjusted p value)
5 4 3 2 1 0
-4 0 4
Log2FC (ERM/NES)
B2.14
Gold ERM TP (n=234)
Non-secretory FP (n=2380)
Other proteins (n=5440)
5% FPR
-log10(adjusted p value)
5 4 3 2 1 0
-4 0 4
Log2FC (ERM/NES)
H
Sensitivity at various proteome sizes
Sensitivity (%)
100 80 60 40 20 0
0 2000 4000 6000
Proteome size
PQSC
TurboID
B1.20
Turbo2
Precision at various proteome sizes
Precision (%)
100 90 80 70
0 2000 4000 6000
Proteome size
PQSC
TurboID
B1.20
Turbo2
Precision vs. Sensitivity
Precision (%)
100 90 80 70
0 20 40 60 80 100
Sensitivity (%)
PQSC
TurboID
B1.20
Turbo2
I
Proteome precision
Proteome size
862 907 1115 1184
% Proteins with prior secretory annotation
100 80 60 40 20 0
88% 88% 91% 92%
TurboID
PQSC
B1.20
B2.14 (Turbo2)

**Fig. S11. Additional data related to ERM proteomics.**

(**A**) Streptavidin blots from time-course labeling in mammalian cells. Quantification shown in **Fig. 4A-B**. (**B**) E190 interacts with R116 on the biotin-binding loop. E190T mutation in Turbo2 abolishes this interaction, reducing biotin affinity. (**C**) Confocal images of TurboID variants targeted to either the ERM (top) or cytosol (via NES, bottom). (**D**) Streptavidin blots of proteomic samples before streptavidin enrichment. (**E**) Number of protein identifications in each proteomic sample. (**F**) Coefficients of variation across triplicates. (**G**) Volcano plots of mean ERM/NES ratios from biological replicates. Detected proteins are colored by prior literature annotation. True positive proteins were colored transparent green for ease of visualization. The FPR cutoff used for determination of final ERM proteomes is shown. (**H**) Sensitivity and specificity of each TurboID variant dataset at every possible proteome size. On right is precision vs. sensitivity for each p-value filtered dataset. (**I**) Precision of final ERM proteomes (5% FPR cutoff).

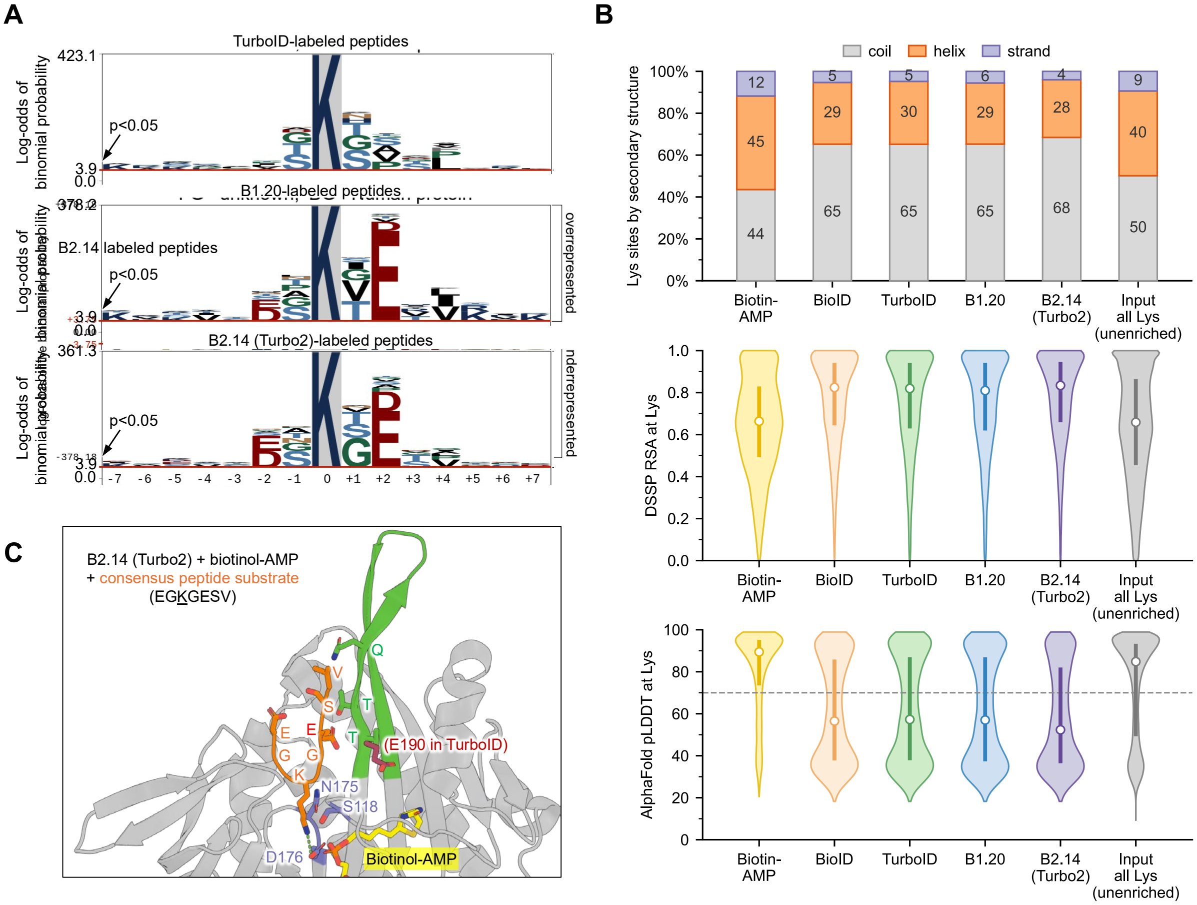


**Fig. S12. Biotinylated peptide mapping data for Turbo2.**

(**A**) pLogo analysis(*93*) of biotinylated peptide mapping data for TurboID, B1.20, and Turbo2. (**B**) Analysis of labeling site lysines by Definition of Secondary Structure of Proteins (DSSP)(*94*, *95*) protein secondary structure (top), DSSP relative solvent accessibility (RSA) (middle), and AlphaFold Cα pLDDT (bottom). All groups were compared to a fixed reference (grey), consisting of 353,599 lysines on the 9,171 proteins quantified in all unenriched input replicates. (**C**) Computationally predicted Turbo2 structure showing a possible binding pose of the consensus peptide from Turbo2 site-mapping data. +2E does not interact directly with any Turbo2 mutations, but it is located near E190T (also present in the B1.20 variant); E190 in TurboID would disfavor +2E, but Turbo2 lacks this counterselection. We hypothesize that the +2E/D preference may arise because it increases lysine pKa and helps to steer it in its protonated form towards the phosphate of bound biotin-AMP. Interestingly, strong preferences for D/E at +2 have been observed for other lysine post-translational modifications, including acetylation(*96*), ubiquitination(*97*, *98*), and SUMOylation(*99*).

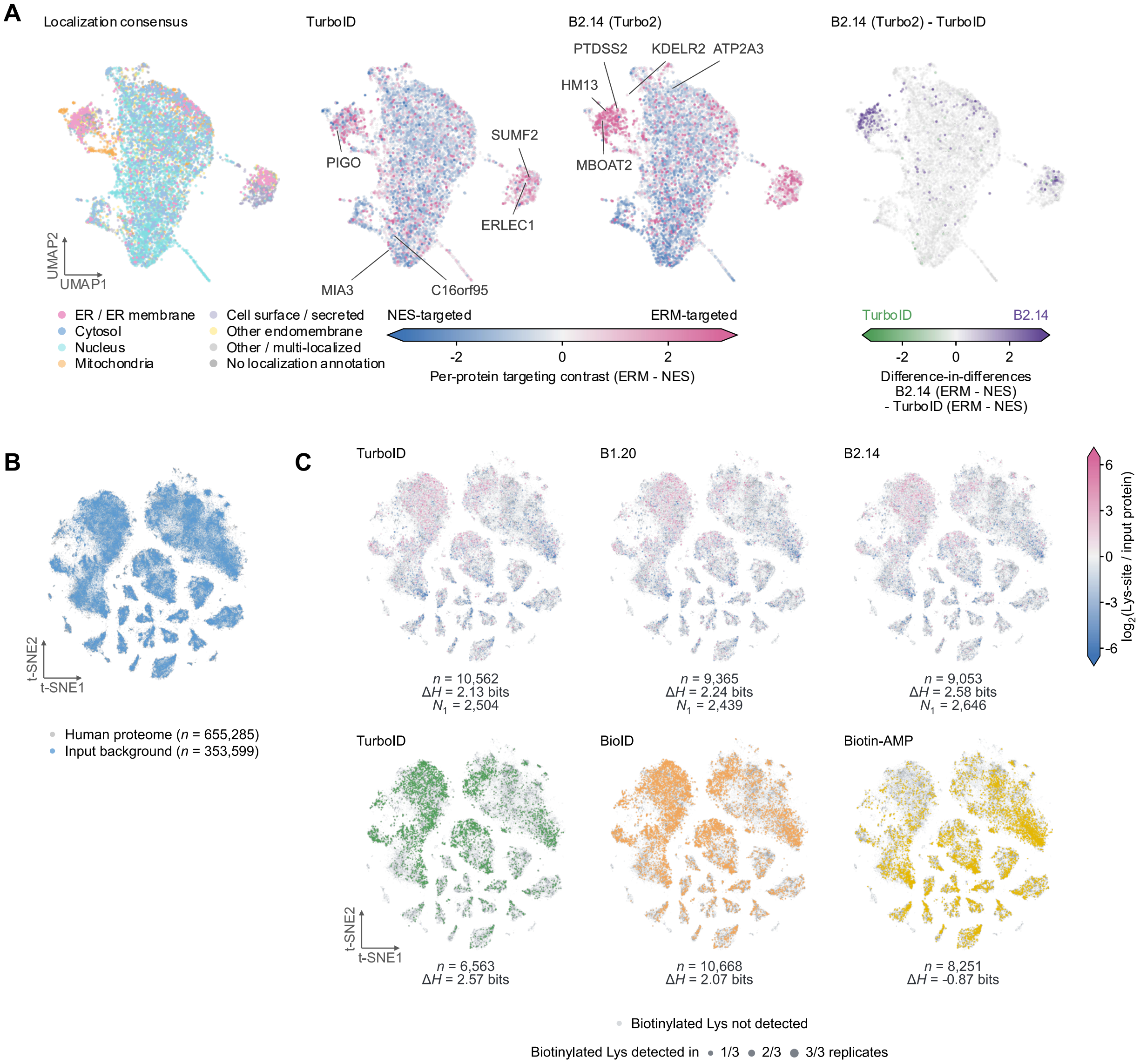



**Fig. S13. Multidimensional analysis of proteins and peptides labeled by Turbo2.**

(**A**) UMAP plot showing SaProt-650M-AF2(*31*) embeddings of 9,417 detected ER membrane and cytosolic proteins, colored by organelle annotation (left), and enrichment by TurboID or Turbo2 (middle). The right panel shows the difference between the TurboID and Turbo2 enrichment maps, restricted to ER membrane proteins. The five ER membrane proteins with the largest enrichment difference in favor of each ligase are labeled on that ligase’s panel. (**B**) t-SNE plot showing SaProt-650M-AF2 embeddings of lysine sites. Light grey: all 655,285 unique lysine sites in the human proteomes. Blue: 353,599 lysine sites on proteins quantified in unenriched input samples. (**C**) Same as **Fig. 4L**, but colors in the top row reflect the Log2 ratio of biotinylated lysine sites (normalized by the unenriched input protein intensity). Bottom row shows similar analysis of peptide datasets from **Fig. S2F**.

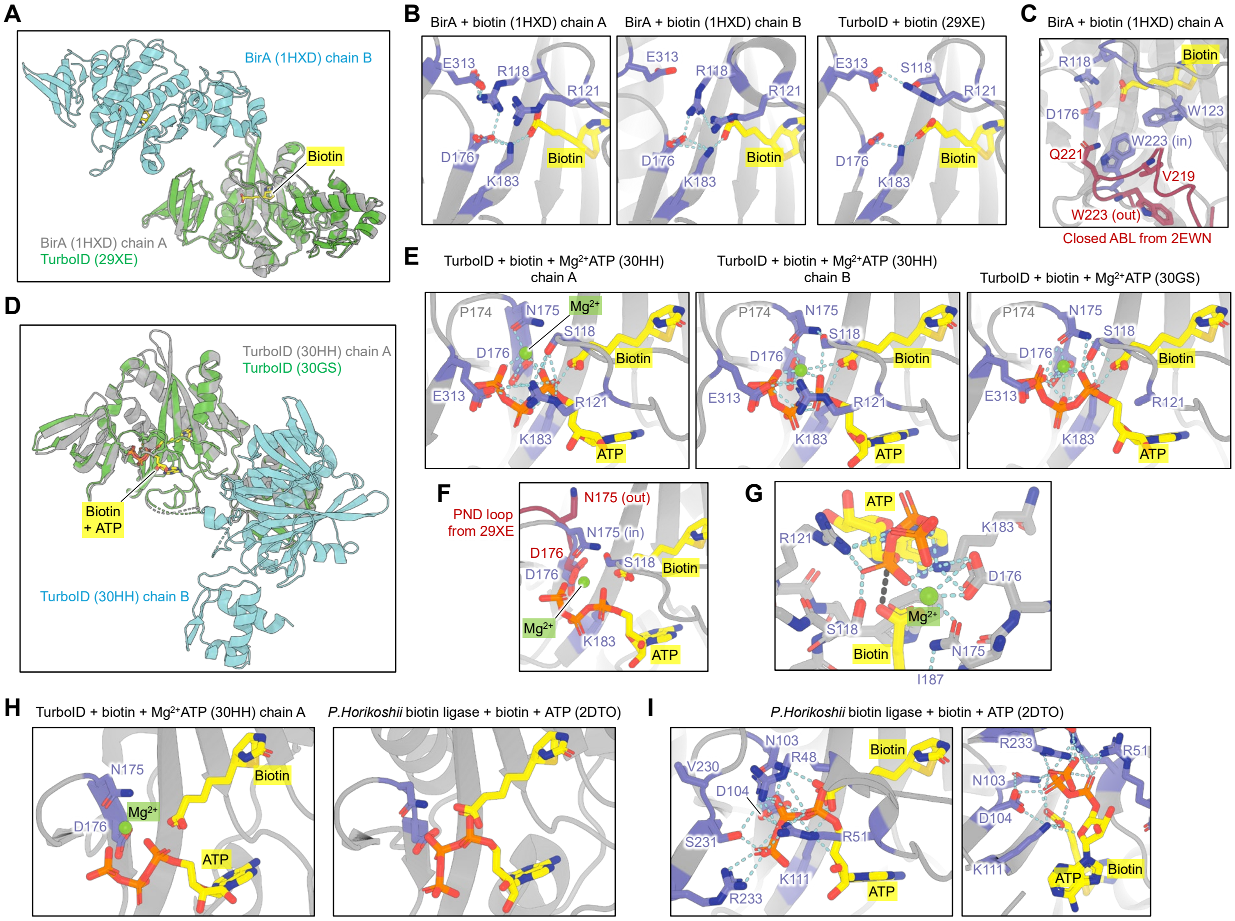


**Fig. S14. Related to Supplementary Text 1 on biotin and biotin/ATP complexes.**

(**A**) Biotin complexes of BirA (1HXD) and TurboID (29XE). (**B**) Detailed interactions in the active site of the biotin complexes. (**C**) In biotin complexes of BirA and TurboID, W223 is flipped into the adenine binding cavity, preventing closure of the adenine binding loop (ABL). (**D**) Biotin + $Mg^{2+}$ATP complexes of TurboID (30HH, 30GS). (**E**) Detailed interactions in the active site of the biotin + $Mg^{2+}$ATP complexes. (**F**) In biotin + $Mg^{2+}$ATP complexes (30HH, 30GS), N175 sidechain is flipped in to coordinate $Mg^{2+}$. In biotin complex (29XE), N175 is flipped out. (**G**) Active site residues position biotin carboxylate oxygen atoms for an inline attack on the α-phosphate (gray dashed line). The interactions of S118 and R121 with one of the α-phosphate oxygen atoms provide transition state stabilization. The strong curvature of the phosphate chain is visible. (**H**) Comparison of biotin and ATP structures bound to the active sites of TurboID (*E. coli* BirA, left) and *P. horikoshii* biotin ligase (PhBPL, right). The terminal γ-phosphate points towards the solvent in Ph.BirA, whereas it points towards the protein core in TurboID. (**I**) Detailed interactions in the active site of biotin + ATP complex of *P. horikoshii* biotin ligase from different angles.

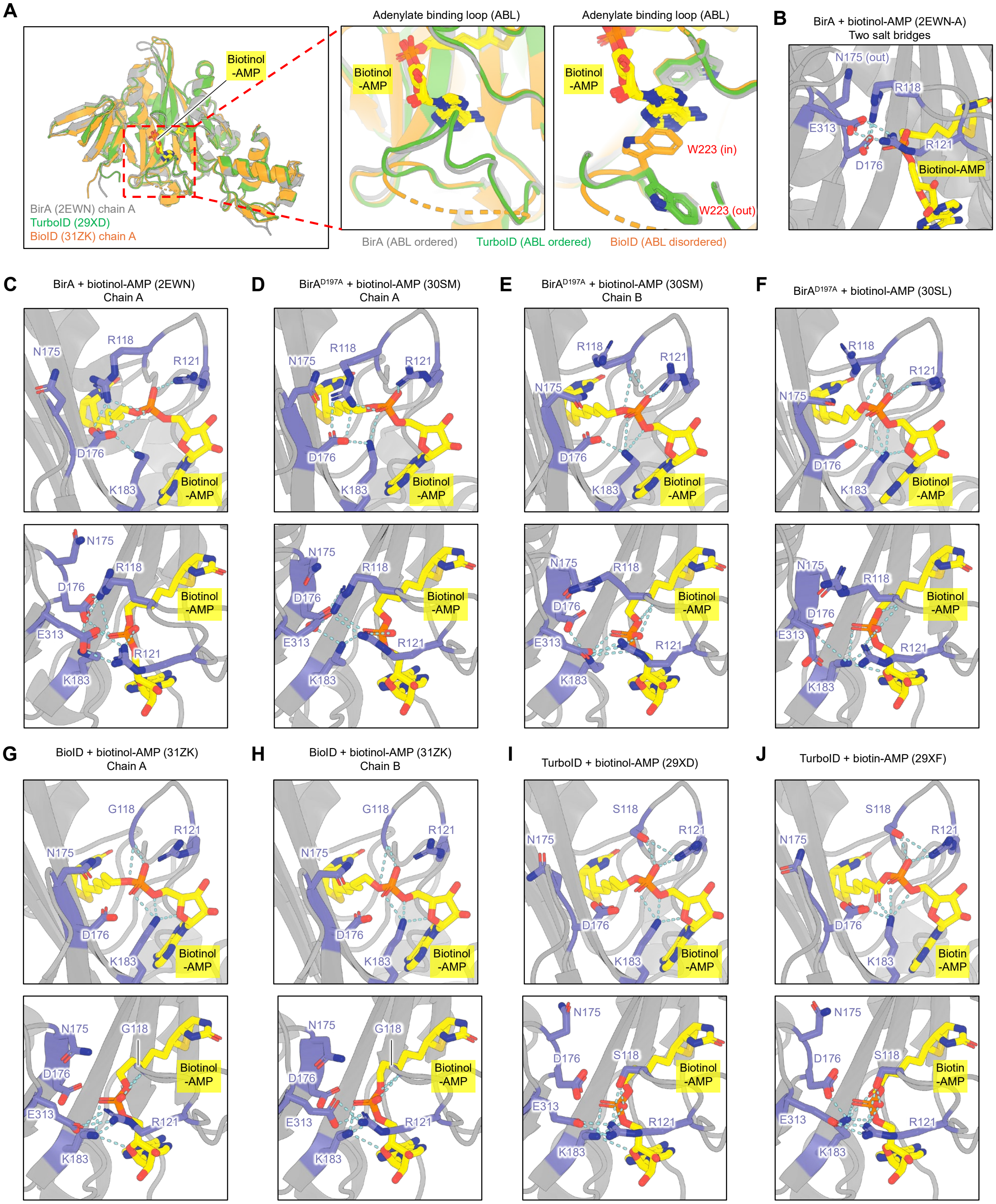


**Fig. S15. Related to Supplementary Text 1 on biotin-AMP complexes.**

(**A**) Biotinol-AMP complexes of BirA (2EWN), TurboID (29XD) and BioID (31ZK). Structures around the adenylate binding loop (ABL) are shown right. Other monomeric BirA mutants (G142A: 4WF2 and D197A: 30SM, 30SL) show similar ABL structures as BioID. (**B**) Two salt bridges protect ligand from hydrolysis in BirA. (**C-J**) Detailed interactions in the active sites of various biotinol-AMP (B-I) and biotin-AMP (J) complexes from two different angles (top and bottom). Some parts of the CTD region (255-319 in top, 255-294 in bottom) and connecting helix region (140-161) are hidden for visualization purposes.

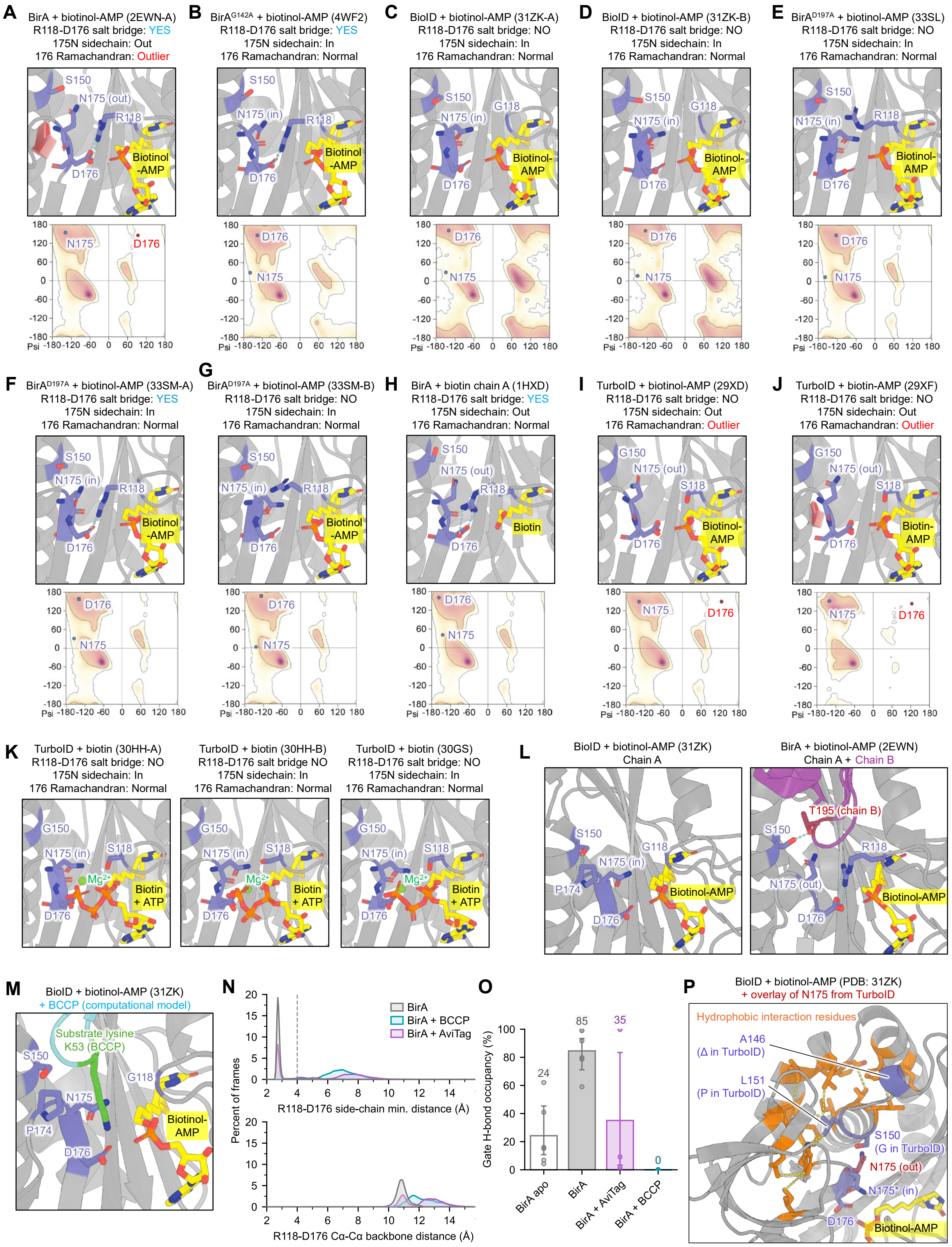

A
BirA + biotinol-AMP (2EWN-A)
R118-D176 salt bridge: YES
175N sidechain: Out
176 Ramachandran: Outlier
S150
N175 (out)
R118
D176
Biotinol-AMP
N175
D176
Psi
180 120 60 0 -60 -120 -180
-180 -120 -60 0 60 120 180

B
$BirA^{G142A}$ + biotinol-AMP (4WF2)
R118-D176 salt bridge: YES
175N sidechain: In
176 Ramachandran: Normal
S150
N175 (in)
R118
D176
Biotinol-AMP
D176
N175
Psi
180 120 60 0 -60 -120 -180
-180 -120 -60 0 60 120 180

C
BioID + biotinol-AMP (31ZK-A)
R118-D176 salt bridge: NO
175N sidechain: In
176 Ramachandran: Normal
S150
N175 (in)
G118
D176
Biotinol-AMP
D176
N175
Psi
180 120 60 0 -60 -120 -180
-180 -120 -60 0 60 120 180

D
BioID + biotinol-AMP (31ZK-B)
R118-D176 salt bridge: NO
175N sidechain: In
176 Ramachandran: Normal
S150
N175 (in)
G118
D176
Biotinol-AMP
D176
N175
Psi
180 120 60 0 -60 -120 -180
-180 -120 -60 0 60 120 180

E
$BirA^{D197A}$ + biotinol-AMP (33SL)
R118-D176 salt bridge: NO
175N sidechain: In
176 Ramachandran: Normal
S150
N175 (in)
R118
D176
Biotinol-AMP
D176
N175
Psi
180 120 60 0 -60 -120 -180
-180 -120 -60 0 60 120 180

F
$BirA^{D197A}$ + biotinol-AMP (33SM-A)
R118-D176 salt bridge: YES
175N sidechain: In
176 Ramachandran: Normal
S150
N175 (in)
R118
D176
Biotinol-AMP
D176
N175
Psi
180 120 60 0 -60 -120 -180
-180 -120 -60 0 60 120 180

G
$BirA^{D197A}$ + biotinol-AMP (33SM-B)
R118-D176 salt bridge: NO
175N sidechain: In
176 Ramachandran: Normal
S150
N175 (in)
R118
D176
Biotinol-AMP
D176
N175
Psi
180 120 60 0 -60 -120 -180
-180 -120 -60 0 60 120 180

H
BirA + biotin chain A (1HXD)
R118-D176 salt bridge: YES
175N sidechain: Out
176 Ramachandran: Normal
S150
N175 (out)
R118
D176
Biotin
D176
N175
Psi
180 120 60 0 -60 -120 -180
-180 -120 -60 0 60 120 180

I
TurboID + biotinol-AMP (29XD)
R118-D176 salt bridge: NO
175N sidechain: Out
176 Ramachandran: Outlier
G150
N175 (out)
S118
D176
Biotinol-AMP
N175
D176
Psi
180 120 60 0 -60 -120 -180
-180 -120 -60 0 60 120 180

J
TurboID + biotin-AMP (29XF)
R118-D176 salt bridge: NO
175N sidechain: Out
176 Ramachandran: Outlier
G150
N175 (out)
S118
D176
Biotin-AMP
N175
D176
Psi
180 120 60 0 -60 -120 -180
-180 -120 -60 0 60 120 180

K
TurboID + biotin (30HH-A)
R118-D176 salt bridge: NO
175N sidechain: In
176 Ramachandran: Normal
G150
N175 (in)
S118
$Mg^{2+}$
D176
Biotin + ATP
TurboID + biotin (30HH-B)
R118-D176 salt bridge NO
175N sidechain: In
176 Ramachandran: Normal
G150
N175 (in)
S118
$Mg^{2+}$
D176
Biotin + ATP
TurboID + biotin (30GS)
R118-D176 salt bridge: NO
175N sidechain: In
176 Ramachandran: Normal
G150
N175 (in)
S118
$Mg^{2+}$
D176
Biotin + ATP

L
BioID + biotinol-AMP (31ZK)
Chain A
S150
N175 (in)
G118
P174
D176
Biotinol-AMP
BirA + biotinol-AMP (2EWN)
Chain A + Chain B
T195 (chain B)
S150
R118
N175 (out)
D176
Biotinol-AMP

M
BioID + biotinol-AMP (31ZK)
+ BCCP (computational model)
Substrate lysine K53 (BCCP)
S150
G118
N175
P174
D176
Biotinol-AMP

N
BirA
BirA + BCCP
BirA + AviTag
Percent of frames
20 15 10 5 0
2 4 6 8 10 12 14
R118-D176 side-chain min. distance (Å)
20 15 10 5 0
2 4 6 8 10 12 14
R118-D176 Cα-Cα backbone distance (Å)

O
Gate H-bond occupancy (%)
100 80 60 40 20 0
24
85
35
0
BirA apo
BirA
BirA + AviTag
BirA + BCCP

P
BioID + biotinol-AMP (PDB: 31ZK)
+ overlay of N175 from TurboID
Hydrophobic interaction residues
A146 (Δ in TurboID)
L151 (P in TurboID)
S150 (G in TurboID)
N175 (out)
N175* (in)
D176
Biotinol-AMP

**Fig. S16. Related to Supplementary Text 2 on N175/D176 switch.**

(**A-J**) Variety of conformations at the N175/D176 motif among different structures. N175 sidechains point towards (In) or away (Out) from the ligand. Ramachandran plots of N175-D176 are also shown. (**K**) The N175 side chain points into the active site in the TurboID + biotin + $Mg^{2+}$-ATP complexes, most likely to coordinate the $Mg^{2+}$ ion together with D176, suggesting that this conformational switch is not a mutation artifact but of functional relevance. (**L**) In BioID (31ZK, left), N175 is flipped in by interacting with P174, whereas in BirA homodimer (2EWN, right), N175 is flipped out by interacting with the other dimer. (**M**) At in-position, N175 sterically interferes with the access of substrate lysine. (**N**) Distributions of per-frame gate distances between R118 and D176 sidechains (top) and Cα carbons (bottom), from 2 μs MD simulations of each system. The vertical dashed lines indicate a 4 Å gate-closed cutoff. (**O**) Baker-Hubbard hydrogen-bond occupancy of the salt bridge for each system. Error bars show 95% confidence interval over six independent replicas per system. (**P**) In BioID, S150 sterically hinders N175 flipping. TurboID has S150G mutation, opening the space.

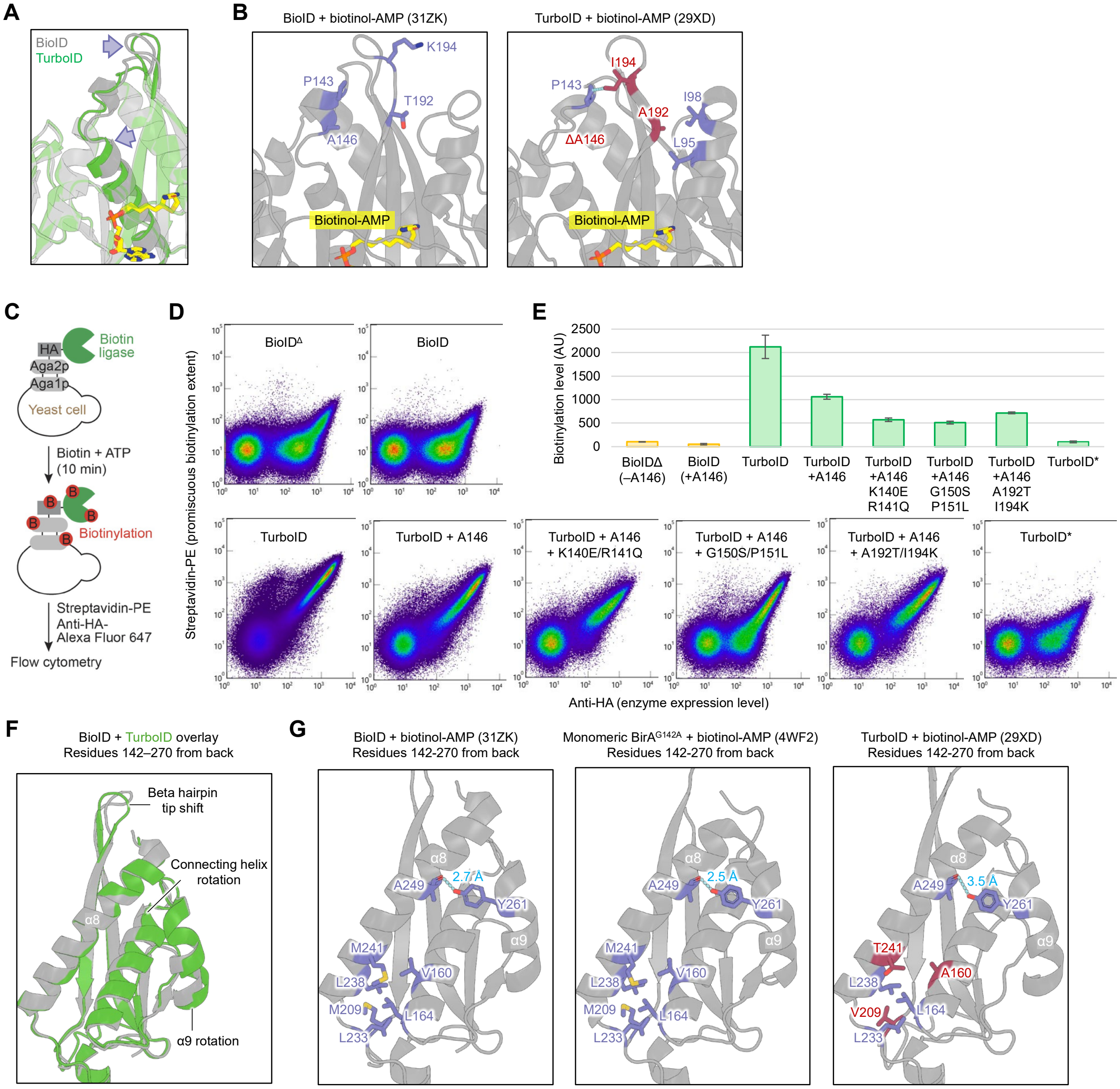


**H**

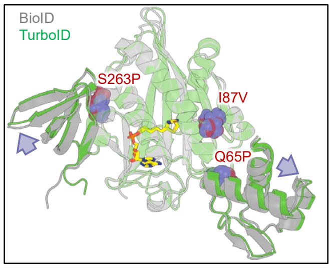


**I**

| TurboID mutation | Possible function | Data |
| --- | --- | --- |
| Q65P | Affect the mobility of NTD | Fig. S17H |
| I87V | Affect the mobility of NTD | Fig. S17H |
| R118S | Dismantle induced-fit by breaking R118–D176 salt bridge | Fig. 2 |
| E140K | Change surface potential; improve expression | Fig. S17C-E |
| Q141R | Change surface potential; improve expression | Fig. S17C-E |
| A146Δ | Disrupt homo/heterodimerization interface by destabilizing connecting helix | Fig. S4E |
| S150G | Dismantle induced-fit by allowing N175 flip | Fig. S16 |
| L151P | Dismantle induced-fit by allowing N175 flip | Fig. S16 |
| V160A | Remodel interdomain interactions (connecting helix–α8 packing) | Fig. S17G |
| T192A | Stabilize the beta hairpin conformation | Fig. S17B, S17C-E |
| K194I | Stabilize the beta hairpin conformation | Fig. S17B, S17C-E |
| M209V | Remodel interdomain interactions (connecting helix–ABL packing) | Fig. S17G |
| M241T | Remodel interdomain interactions (connecting helix–α8 packing) | Fig. S17G |
| S263P | Affect the mobility of CTD | Fig. S17H |
| I305V | – | – |

**Fig. S17. Related to Supplementary Text 3 on effect of TurboID mutations.**

(**A**) Overlay of BioID and TurboID structures, showing changes in the connecting helix and the beta hairpin tip. (**B**) T192A/K194I mutations in TurboID affect beta hairpin mobility. (**C-D**) Biotinylation experiments on yeast cell surface to compare expression level and activity of TurboID mutants. (**E**) Quantification of data in (D). (**F**) Overlay of BioID and TurboID structures (residues 142–270), showing the differences in the connecting helix and the adjacent regions. (**G**) α8–α9 helices distance is increased in TurboID (e.g., A249–Y261 interaction is weakened). TurboID mutations in the relevant regions (V160A, M209V, M241T) are likely responsible for remodeling the inter-domain interactions around the connecting helix. (**H**) Overlay of BioID and TurboID structures showing the shifts in the NTD and CTD, likely due to the mutations around the hinge regions. (**I**) List of TurboID mutations, their possible functions, and references supporting the data presented.

**Note:** Source data, sequences, and proteomics data will be made available on Zenodo and other servers upon final publication.
